# When spatial structure impairs the production of public goods

**DOI:** 10.64898/2026.12.09.772701

**Authors:** Marco Archetti

## Abstract

Cells often cooperate by releasing molecules, such as growth factors and enzymes, that benefit every cell nearby. A long-standing idea is that spatial structure protects such cooperation: when cells stay next to their relatives, producers end up surrounded by other producers and share the benefits. I show that this idea rests on a simplification that rarely holds in biology. The theory behind it assumes that benefits grow in proportion to the number of cooperators, whereas the benefits of real molecules saturate as the molecule becomes abundant, or rise steeply above a threshold. In a structured population, producers and non-producers compete only along the borders between their clusters. A non-producer on such a border always has a producer next to it, so it receives the good too. For a saturating good, that first producer supplies most of the benefit, so the producer on the border has little or no advantage over its non-producing neighbour. As a result, spatial structure can make cooperation harder rather than easier: when dividing cells replace their neighbours, it more than halves the cost that producers of a typical saturating good can afford, while goods with a threshold are favoured. Formally, the effect of space splits into a term that depends only on how cells replace one another and a term that depends only on the shape of the benefit. This rule holds in every population structure I examined, from regular lattices, where it can be proven, to irregular networks that resemble real tissues, and under both weak and strong selection. Contrary to the common view, spatial structure is not a general remedy for the problem of cooperation: for the saturating goods that cells actually produce, such as the growth factors of tumour cells and the digestive enzymes of microbes, it often does little to help producers and can work against them.

**Significance Statement:** Tumour cells and microbes cooperate by releasing molecules that help all the cells around them. It is widely believed that such cooperation is easier to maintain when cells stay next to their relatives. This belief comes from models in which every cooperator adds the same benefit, but the benefits of real molecules level off as the molecule becomes abundant. I show that, for such goods, staying together helps cooperation much less than expected and can even undermine it: cooperators and non-cooperators compete only where their clusters meet, and there the non-cooperator also enjoys the good. Spatial structure, one of the standard explanations for cooperation, therefore cannot be assumed to protect the cooperative traits of tumours and microbial colonies.

## Introduction

Many forms of cooperation among cells rest on diffusible public goods. Yeast cells secrete an enzyme that digests sucrose outside the cell (1), and cancer cells secrete growth factors that stimulate the proliferation of the cells around them (2, 3). A producer pays a cost, every cell within the diffusion range of the molecule benefits, and non-producers can use the good without paying for it. Two features of these systems matter here. First, the benefit is not proportional to the number of producers: it saturates as the molecule becomes abundant, or it is S-shaped, with little effect below a threshold concentration (3, 4). Second, the population is spatially structured: a cell receives the good from the cells around it, and when it divides its daughters stay nearby.

Spatial structure is widely held to favour cooperation, because it keeps cooperators together (5, 6). This is only half of the picture. The clustering that lets cooperators help each other also makes them compete with each other for space (7, 8). When a cell that divides replaces a living neighbour, the two effects cancel exactly for any benefit that is linear in the number of cooperators, and space makes no difference (6, 8–10). When the neighbours of a vacated site compete to fill it, competition is more diffuse than cooperation, and space helps (6). For pairwise games with other payoff structures space can even work against cooperation (11). The conclusion that is usually drawn, that space helps cooperators or at worst makes no difference, comes from games of this linear kind: the Prisoner’s Dilemma, in which each cooperator adds a fixed benefit (5, 6, 10).

What spatial structure does to a nonlinear public good is less clear. General conditions for multiplayer games in structured populations exist, as weighted sums of payoffs with ‘structure coefficients’ that depend on the population structure and the update rule (12–15), and specific models of diffusible goods have been simulated, or solved for particular benefits (3, 16–21). These studies show that the outcome depends on the shape of the benefit, but they do not give a rule that says which public goods spatial structure helps and which it hurts, and why.

Here I give such a rule. I show that spatial structure changes the importance of each producer in a group: selection acts at the fronts between producers and non-producers, where the first and the last producer in a neighbourhood count little or not at all, and the producers in between count more. It follows that the effect of space on a public good splits into a term that depends only on how cells replace one another, and a term that depends only on the curvature of the benefit. The second term is negative for saturating goods and positive for S-shaped goods with a threshold in the middle of the group. I prove this for several lattices, test it by simulation under strong selection and under other update rules, and discuss what it means for the public goods of tumours and microbial colonies.

## Results

### A public good in space

Cells occupy the sites of a lattice. A cell is either a producer, which pays a cost *c*, or a non-producer. The good made by a cell reaches the cells within a fixed range; on a triangular lattice with a range of one cell, this is the cell itself and its six neighbours, a group of *n* = 7. The benefit to a cell, *b*(*K*), increases with the number *K* of producers among the *n* cells within range of it, itself included. I write Δ*b*(*m*) = *b*(*m*) − *b*(*m* − 1) for the *m*-th step of the benefit: what the *m*-th producer in a group adds. For a saturating benefit the first steps are the largest; for an S-shaped benefit the largest steps are near the threshold (Fig. 1 *B* and *C*). Payoffs affect reproduction, and offspring replace neighbours. The details of the model, and the alternatives I tested, are in *SI Appendix*, Sections S1 and S2.

Under weak selection, producers are favoured (a single producer is more likely to take over the population than a single non-producer) if

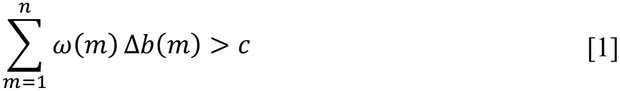

where the weights *ω*(*m*) depend on the population structure and on the update rule, but not on the good. The left-hand side, *c*\*, is the critical cost: the highest cost that producers can bear. Conditions of this kind are known (12–14); the contribution here is to find the weights for a diffusible good and to show what they imply. In a well-mixed population, every step has the same weight, *ω*(*m*) = 1/*n*, so the critical cost is the mean step (22, 23): all that matters is the total benefit that a full group of producers creates, not how it builds up. In what follows, costs are given in units of this mean step, so that the critical cost in a well-mixed population is 1 for every good.

### Selection acts at the fronts, where the first and the last producer do not count

Consider first the case in which a cell that reproduces replaces a living neighbour (birth–death updating, or pairwise comparison, in which a cell takes the type of a neighbour with a probability that increases with the payoff difference; the two give the same weights). The number of producers then changes only when a producer replaces a neighbouring non-producer, or the reverse. Everything is decided along the fronts between the two types; inside a cluster nothing can change, whatever the payoffs (Fig. 1A). I show (*SI Appendix*, Section S4) that the weight of step *m* is the probability that, at a front, the producer has at least *m* producers in range while the neighbouring non-producer has fewer than *m*, minus the probability of the reverse. A step counts only to the extent that it separates the two cells that compete.

**Fig. 1.**
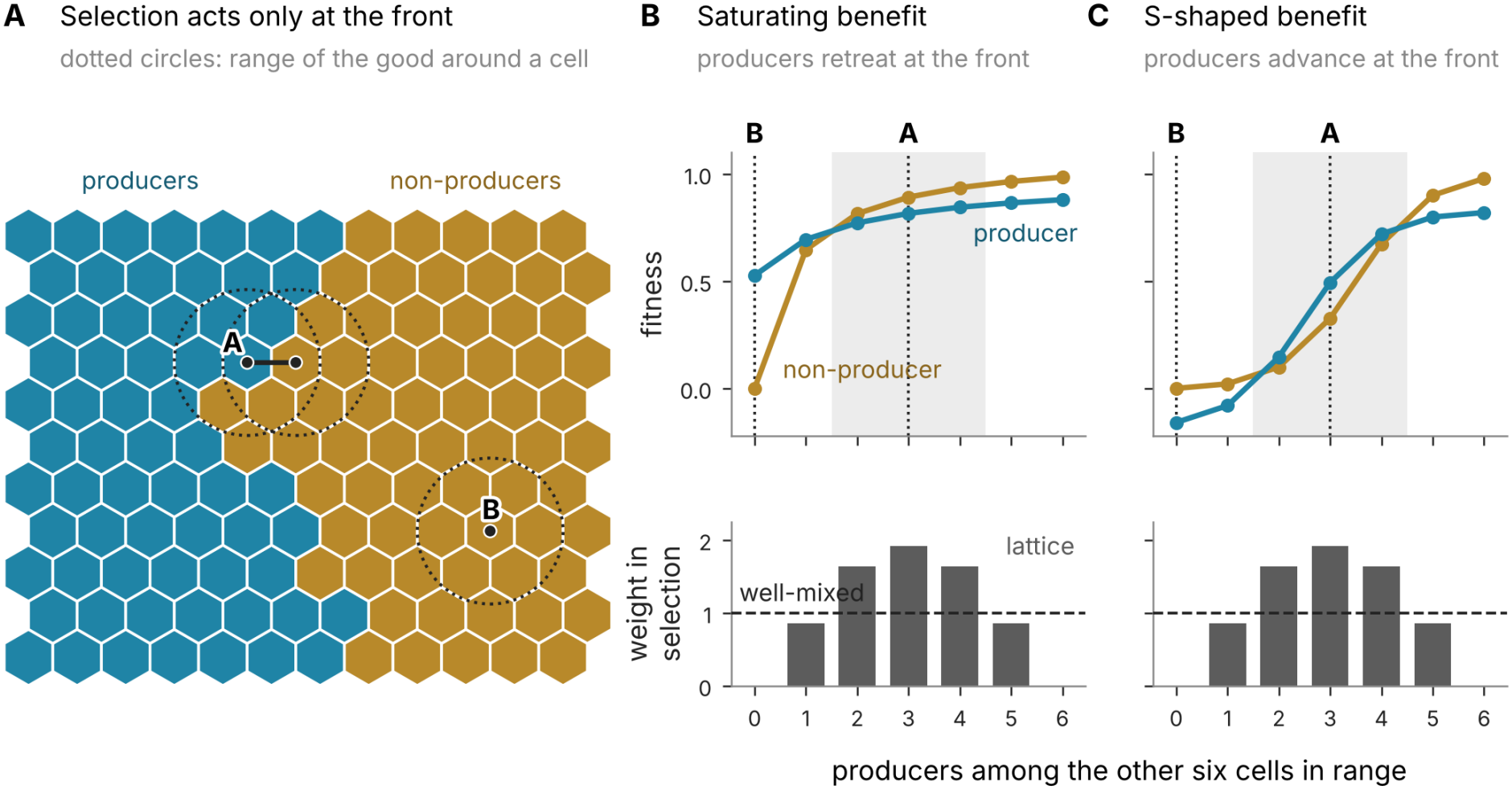
Why the shape of the benefit matters in space. (*A*) Producers (blue) and non-producers (gold) form clusters. Each cell receives the good made by the cells within its range (dotted circles). Selection compares a producer with a non-producer only where they meet (the two cells joined by the black line at A); inside a cluster (B) a cell has no neighbour of the other type, so nothing can change. (*B* and *C*) Top: fitness of a producer and of a non-producer against the number of producers among the other six cells in range. Bottom: how much each composition counts in selection, relative to a well-mixed population (dashed line); on the lattice only the intermediate compositions found at fronts count (bars; the grey band marks compositions that count more than in a well-mixed population). With a saturating benefit (*B*) producers are fitter only when they are rare, a composition that fronts never sample; at the front the non-producer is fitter and producers retreat. With an S-shaped benefit whose threshold is in the middle of the group (*C*) the producer is fitter at the front, and producers advance. Triangular lattice, range of one cell, a cell replaces a living neighbour. Saturating: Michaelis–Menten benefit, cost 0.84 (critical cost 1 in a well-mixed population, 0.42 on the lattice); S-shaped: logistic benefit, cost 1.26 (critical cost 1 and 1.54).

Two consequences follow at once. The first step has no weight: the producer at a front has at least one producer in range (itself), and so does its non-producer neighbour (that producer). Both enjoy the benefit of the first producer, so it gives the producer no advantage. The last step has no weight either, for the mirror-image reason: neither cell can have all *n* cells in range producing. So *ω*(1) = *ω*(*n*) = 0, on any regular lattice or network and for any diffusion range. The weight that the two end steps lose goes to the middle steps. On the triangular lattice the weights of the seven steps are 0, 0.86, 1.64, 1.92, 1.64, 0.86 and 0 times the well-mixed value (Fig. 1 *B* and *C*; *SI Appendix*, Fig. S1). Their sum is almost exactly the well-mixed sum, (*N* − *n*)/(*N* − 1) times it in a population of *N* cells. This is the cancellation of clustering and local competition mentioned above (8, 9, 24): a linear good, whose steps are all equal, is neither helped nor hurt by space.

### The curvature rule

Space therefore moves weight from the two ends of the benefit function to its middle, without changing the total. Whether this helps or hurts producers depends on where the large steps of the benefit are. A saturating good has its largest step at the beginning, where space gives no weight, and loses. An S-shaped good whose threshold is in the middle of the group has its largest steps where space gives most weight, and gains (Fig. 1 *B* and *C*).

The general statement is as follows (*SI Appendix*, Section S6). The spatial weights have the same mean position as the uniform weights of a well-mixed population but are less spread out. Hence, if the steps Δ*b*(*m*) are a convex function of *m*, the critical cost is lower in space than in a well-mixed population; if they are a concave function of *m*, it is higher; if they are linear in *m*, which includes linear and quadratic benefits, it is the same. Convex steps are those of all the standard saturating benefits (Michaelis–Menten, exponential saturation, powers below 1, geometric discounting (25)), in which each producer adds less than the one before and the decline slows down. Concave steps, which rise and then fall, are those of gently S-shaped benefits with a central threshold. A steep S-shaped benefit has steps that are neither convex nor concave; the weights then decide case by case, and such a good is helped when its threshold is near the middle of the group and hurt when the threshold is low or high (Fig. 2E).

The effect is large (Fig. 2, orange lines). On a triangular lattice, a Michaelis–Menten benefit that reaches half of its maximum with 0.7 producers has a critical cost of 0.42, against 1 in a well-mixed population; a logistic benefit with its threshold at half the group has a critical cost of 1.54; a linear benefit, 0.99. Across the Michaelis–Menten, exponential and geometric families, space lowered the critical cost of every good I examined, by a median of 28%, 31% and 9% and by up to 94% (*SI Appendix*, Table S4). For S-shaped benefits the change ranged from −90% when the threshold is at one end of the group to +79% when it is in the middle.

I prove the statement about the spread of the weights for every regular network in which a group has up to five cells, which includes the square and honeycomb lattices and cycles; for the triangular lattice; and for the simple cubic lattice in three dimensions (*SI Appendix*, Section S6.2). The last two proofs are computer-assisted: they bound the weights by linear programs over exact identities of the neutral process, and the resulting certificates are checked in exact arithmetic. For longer diffusion ranges, random regular networks and networks of irregular polygons the statement holds in all my numerical computations.

**Fig. 2.**
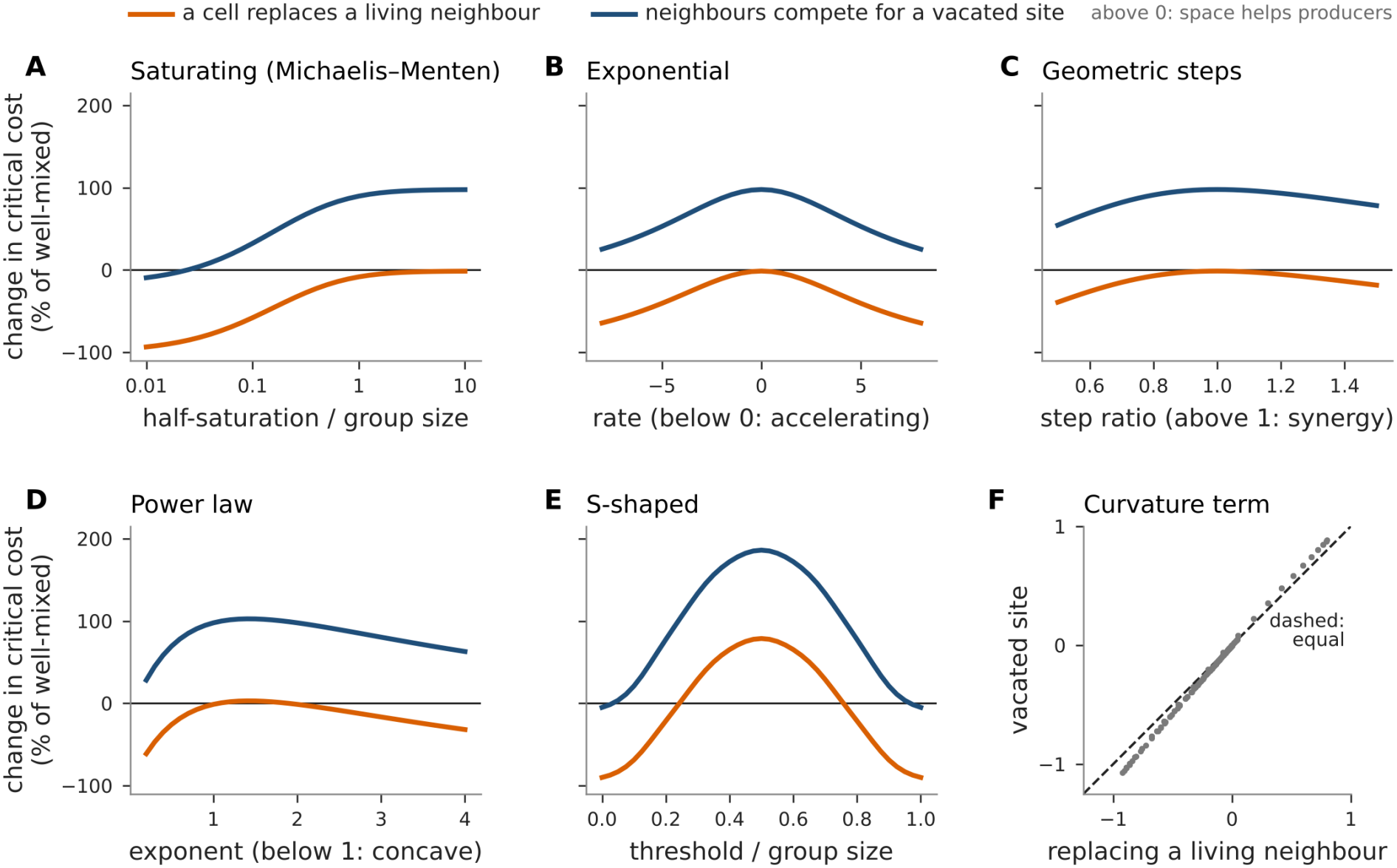
Which public goods space helps, and which it hurts. Change in the critical cost caused by spatial structure, as a percentage of the critical cost in a well-mixed population, along one parameter of each of five families of benefit functions (*A* to *E*). Orange: a cell replaces a living neighbour (birth–death updating). Blue: the neighbours of a vacated site compete to fill it (death–birth updating). The blue curves are the orange curves shifted upwards by about 100%: the demographic term, which is the same for every good. (*F*) The curvature term *κ* of Eq. 2, that is, the change in the critical cost minus the demographic term, in units of the mean step of the benefit, under the two update rules, for all the goods of *A* to *E*; points on the dashed line would have the same curvature term under both. Triangular lattice of 400 cells, range of one cell (groups of seven), weak selection.

### Two terms: demography and curvature

Cells do not always replace living neighbours. In the other main class of update rules a cell dies first and its neighbours compete to fill the vacated site (death–birth updating). A producer then competes with the other neighbours of the vacated site, which are two steps away from it, rather than with its own neighbours. Competition is spread over a wider area than the benefit of clustering, and space favours cooperation for a linear good (6, 10, 24). In these terms the sum of the weights is no longer 1 but close to 2: space adds one mean step to the critical cost of every good, whatever its shape.

The curvature rule survives this change. I show that under death–birth updating the weights are again symmetric and concentrated on the middle steps; the two end steps have a small weight instead of none (on the triangular lattice 0.83 times the well-mixed value, when the average weight is close to 2 times that value). The change that space makes to the critical cost can therefore be written as

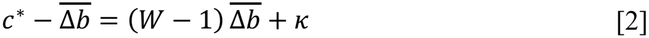

where 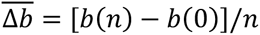 is the mean step, which is the critical cost in a well-mixed population; *W* = ∑*_m_ ω*(*m*) is the sum of the weights; and *κ* = ∑*_m_* [*ω*(*m*) − *W*/*n*]Δ*b*(*m*). The left-hand side is the change in the critical cost caused by space. The first term on the right, which I call the demographic term, depends on how cells replace one another and is the same for every good: *W* is (*N* − *n*)/(*N* − 1) when a cell replaces a living neighbour, so that the demographic term is close to zero, and 2(*N* − *n*)/(*N* − 2) when neighbours compete for a vacated site, so that it is close to one mean step (24). The second, the curvature term *κ*, depends on the shape of the benefit, and it has the same sign under both update rules: negative for convex steps, positive for concave steps. I prove this for the square and triangular lattices (SI Appendix, Section S6.2). The two curvature terms are also almost equal in size. Across the 185 goods of Fig. 2 they have a correlation of 0.9997, and the term is about 14% larger when neighbours compete for a vacated site (Fig. 2F).

The statement that space favours cooperation is thus a statement about the demographic term, which is known and does not distinguish one good from another. What is specific to a good is the curvature term. When neighbours compete for a vacated site, space helps almost every good, but in the order that the curvature rule gives: it multiplies the critical cost by 2.6 for the S-shaped good of my example, by 2.0 for the linear good and by 1.3 for the saturating good (Fig. 3). Goods that saturate very early are still hurt (Fig. 2A, blue line below zero). A population that grows into empty space belongs to this second class: when cells divide into empty sites, the outcome is close to that of death–birth updating even if only a few per cent of the sites are empty (Fig. 3, dashed lines).

**Fig. 3.**
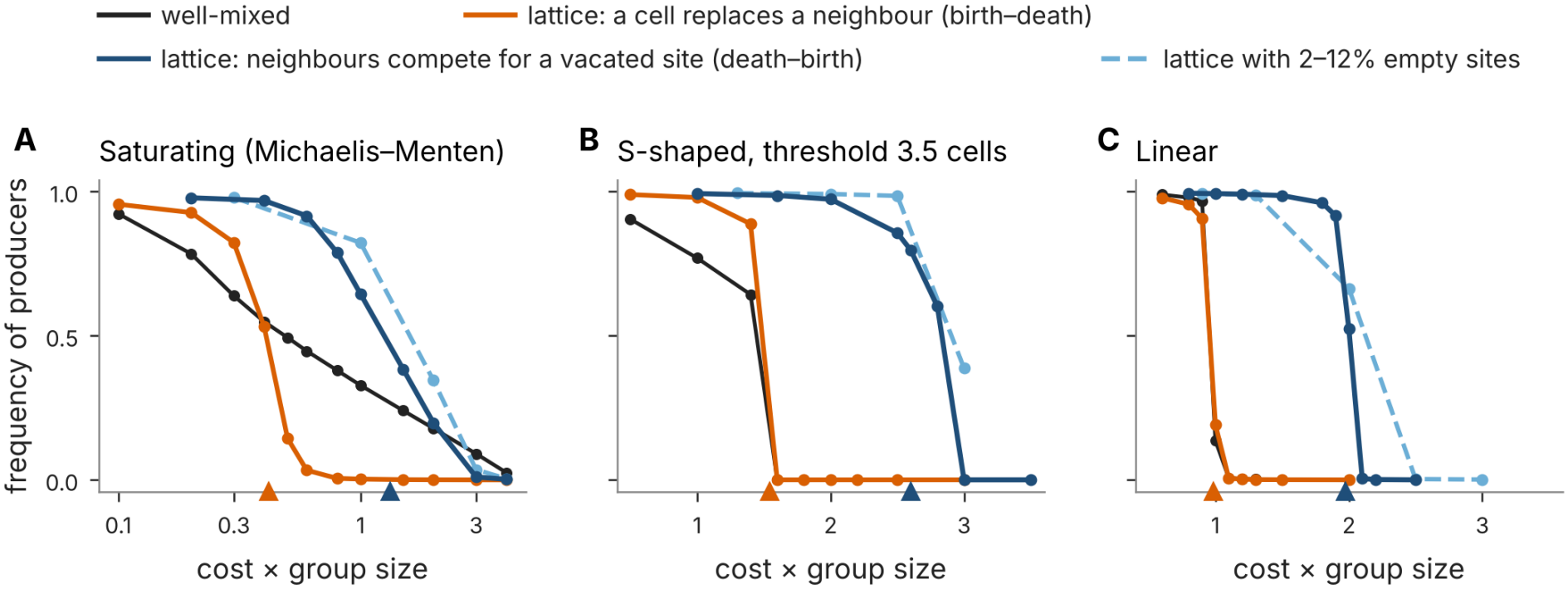
The two classes of cell replacement under strong selection. Frequency of producers against the cost of production, in a well-mixed population (black) and on the triangular lattice when a cell replaces a living neighbour (orange), when neighbours compete for a vacated site (dark blue), and when cells divide into empty sites that make up 2 to 12% of the lattice (dashed), for a saturating (*A*), an S-shaped (*B*) and a linear (*C*) benefit. Triangles: the critical costs predicted by Eq. 1 under weak selection for the two update rules. The cost axis (cost × group size) is in units of the mean step of the benefit. 900 sites; fitness 1 + 5 × payoff (1 + 2 × payoff with empty sites); mutation rate 0.001; means of two runs.

### Strong selection: the front balances the cost

Eq. 1 is derived for weak selection. I tested it in simulations with strong selection and recurrent mutation, in which the two types can coexist (Fig. 3). The cost at which producers fall to half of the population is within 4% of the critical cost of Eq. 1 when a cell replaces a living neighbour, for the three goods of Fig. 3, and within 9% when neighbours compete for a vacated site (*SI Appendix*, Table S10). Under seven combinations of update rule and selection strength, producers of the saturating good disappeared from the lattice at a cost 4 to 10 times lower than from a well-mixed population, and producers of the S-shaped good persisted to a higher cost on the lattice under six of the seven (*SI Appendix*, Table S9). What space does to a saturating good is to narrow the range of costs over which its producers persist: at costs well below the critical cost, producers were more frequent on the lattice than in the well-mixed population (Fig. 3A).

There is a reason why the weak-selection criterion keeps its meaning. When a cell replaces a neighbour with a probability proportional to the difference between their payoffs, the expected change in the number of producers is exactly the sum, over all the front edges, of the payoff differences between the producer and the non-producer of each edge. This holds for any configuration and any strength of selection (*SI Appendix*, Section S7.9). Where the two types coexist, the expected change is zero, so Eq. 1 holds as an equality, with the weights measured on the fronts that selection has shaped rather than on neutral fronts. In simulations the two sides agree within 1% (Fig. 4D). The first and the last producer have zero weight in every configuration, so their steps can never support producers. This gives an upper limit to the cost that producers can bear under selection of any strength: the largest single step of the benefit in a well-mixed population, and in space the largest gain over a few consecutive middle steps. For the saturating good of Fig. 3 the limit in space is less than half the limit in a well-mixed population; for the linear and S-shaped goods it is two to three times higher.

**Fig. 4.**
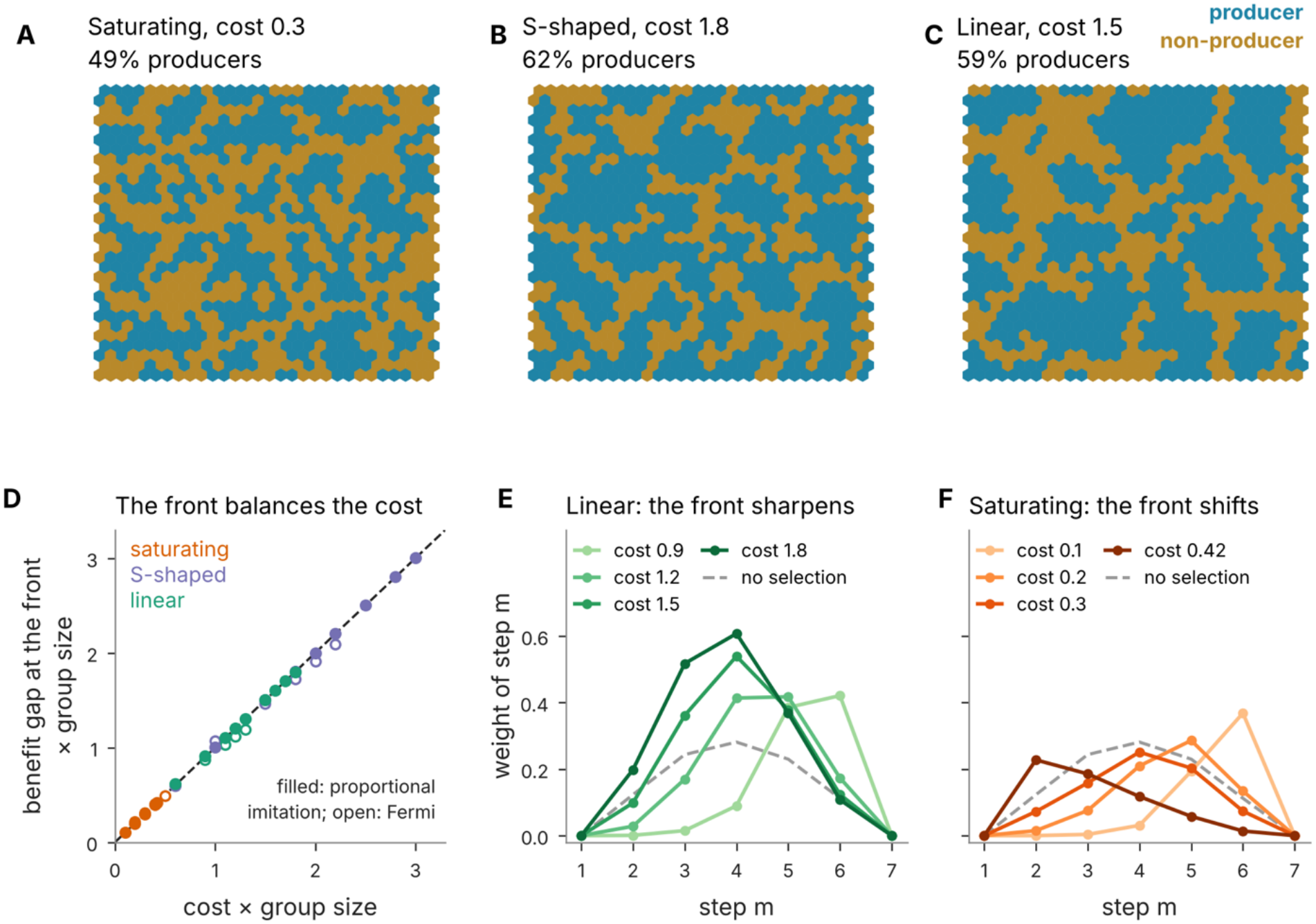
The front under strong selection. (*A* to *C*) The lattice at the end of a simulation in which a cell takes the type of a neighbour with a probability proportional to the payoff difference, for a saturating, an S-shaped and a linear benefit, at costs that leave about half of the cells as producers (blue). (*D*) The mean difference in benefit between the producer and the non-producer of a front edge equals the cost (dashed line: equality), as the exact balance at the front requires. Filled symbols: probability proportional to the payoff difference; open symbols: a logistic function of the payoff difference (Fermi rule). (*E* and *F*) Weights of the steps measured on front edges at four costs, for the linear and the saturating benefit; dashed: with no selection. Triangular lattice, range of one cell, 900 cells, mutation rate 0.001; costs and benefit gaps, multiplied by the group size, are in units of the mean step.

Under strong selection the fronts change shape (Fig. 4 *A* to *C*). For a linear good the front becomes sharper as the cost rises, which shifts weight further to the middle steps, and producers persist up to about twice the weak-selection critical cost (Fig. 4E). For a saturating good the front cannot compensate, and producers are lost at the weak-selection critical cost (0.42 to 0.44, against 0.42). A straight front between a region of producers and a region of non-producers turns into a zone in which the two types are mixed; the cost at which the producers’ edge of this zone stops advancing matches the cost at which producers are lost in two dimensions, for the three goods and under both imitation rules I tried (*SI Appendix*, Section S7.12). Exact fixation probabilities in populations of 12 to 25 cells show the saturating good hurt by space at every strength of selection, with a critical cost 0.45 to 0.28 times that of a well-mixed population (*SI Appendix*, Section S7.11).

### How general is the result?

The front argument does not depend on the lattice, and the pattern does not either. I obtained the same weights, zero at the ends and largest in the middle, for diffusion ranges of two and three cells (groups of 19 and 37), for square lattices, cycles and random regular networks, and for networks of irregular polygons that resemble an epithelium, where saturating goods lost a median of 29 to 36% of their critical cost (*SI Appendix*, Sections S7.3 and S7.5). A good whose effect declines with distance gives the same pattern as a good with a fixed range (Section S7.7). A good that improves survival rather than reproduction gives exactly the same weights; what matters is which cells compete (Section S7.4).

One assumption does matter. I let each cell collect the good from its own neighbourhood, which is the natural description of a diffusible molecule that acts on the cell that takes it up. Much of the theory of multiplayer games on networks assumes instead that each cell takes part in all the games centred on its neighbours and adds up the payoffs (15, 26, 27). The weights are then flatter; the curvature rule still holds on the lattice, with a smaller effect, and on a cycle the effect disappears (26) (*SI Appendix*, Section S8).

## Discussion

The usual question, whether spatial structure favours cooperation, has no single answer for public goods. These results replace it with two questions that can be answered separately (Fig. 5). How do cells replace one another? This sets a demographic term that is the same for every good, and that has been understood for some time (6, 8, 10, 24). And what is the shape of the benefit? This sets a curvature term that is negative for goods whose benefit saturates and positive for goods whose benefit has a threshold in the middle of the group. The second term has a simple origin. In a structured population only the cells at the border between producers and non-producers compete, and at a border both cells already have some producers around them. The contribution of the first producer in a neighbourhood, which is most of the value of a saturating good, is shared by both and gives no advantage to either.

Why has this not been part of the standard picture? For a linear benefit the curvature term is exactly zero. Linear benefits are the case on which the theory of cooperation in structured populations was built: the Prisoner’s Dilemma and the donation game, in which each cooperator adds the same amount (5, 6, 10). Only the demographic term then exists, and the conclusion is that spatial structure favours cooperation or, at worst, leaves it unchanged. I find the same: a linear good is never hurt by space. But that conclusion describes linear games. It does not carry over to goods whose benefit saturates, as the effects of growth factors and secreted enzymes do. For these the curvature term is negative, and it can be as large as the whole demographic term. The standard theory is a good guide to the Prisoner’s Dilemma; for the public goods of tumours and microbial colonies the shape of the benefit has to be taken into account. Simulations of particular models had pointed in this direction (3, 11, 16), but without a rule that says when and why.

This matters for three reasons. First, the benefits of many diffusible goods saturate, because receptors and substrates become saturated; S-shaped responses arise when binding is cooperative or a threshold concentration is needed (4). The common expectation that staying together protects producers is therefore least justified where it is most often invoked. If cells replace living neighbours, as when a dividing cell pushes a neighbour out of a crowded layer, structure cuts the cost that producers of a typical saturating good can bear by more than half. If cells divide into vacated space, structure helps, but it helps a saturating good least. Second, the rule tells which goods to expect in structured populations such as tissues, tumours and biofilms: those with threshold effects are the ones that structure supports beyond what demography alone would give. Third, the rule gives one explanation for a scattered set of earlier findings: that simulated producers of S-shaped goods persist on lattices while producers of concave or linear goods mostly do not (3, 16), that a linear diffusible good on a lattice behaves as in a well-mixed population (18), that only the boundary between cell types matters in such models (16, 18), and that some threshold goods do worse in structured populations even when neighbours compete for vacated sites (13, 28).

The comparison with a well-mixed population also means something different for nonlinear goods. With a linear good a well-mixed population ends up with all producers or all non-producers, depending on the cost; a mixture is never stable, and assortment, such as that created by spatial structure, is what allows producers to persist at higher costs. Nonlinear goods do not need assortment: in a well-mixed population, producers and non-producers of a saturating or S-shaped good can coexist stably, because the advantage of producing depends on how many producers are already present (4, 29–33). This is the explanation that has been proposed for the stable mixtures of producers and non-producers observed in yeast (1) and in cancer cells (2). For these goods the question is not whether spatial structure can rescue producers, but whether it preserves a coexistence that exists without it. For saturating goods, when a cell replaces a living neighbour, it does not: producers are lost from the lattice at costs that a well-mixed population tolerates (Fig. 3A; *SI Appendix*, Section S7.8).

The theory makes predictions that can be tested with co-cultures of producer and non-producer cells. If the benefit curve of the good and the number of cells it reaches are measured, Eq. 1 predicts the cost above which producers decline in an unstirred culture, and how this differs from a culture that is mixed regularly. A simpler assay is to seed the two types side by side: the theory predicts in which direction each type spreads into the other’s territory, and that for a saturating good at intermediate cost the two types invade each other (*SI Appendix*, Section S7.12). The class of cell replacement can be observed directly by time-lapse imaging: whether cells are lost next to dividing cells, or cells divide next to sites where a cell was lost. Both happen in epithelia, where crowding leads to the extrusion of live cells (34) and stretching at low density triggers division (35), so the class cannot be assumed and has to be measured for each system.

Several limits should be kept in mind. The proofs are for weak selection and for regular lattices with short diffusion ranges; for stronger selection, longer ranges and irregular networks I rely on an exact identity at the front, on exact computations in small populations and on simulations. Under very strong selection the fate of an S-shaped good depends on whether one asks about invasion by a single mutant or about persistence in a large population with recurrent mutation (*SI Appendix*, Section S7.11). The class of benefits that space hurts is defined by the curvature of the steps, which is not the same as saturation: all the standard saturating benefits belong to it, but so do goods with strongly accelerating steps, and a quadratic benefit is unaffected. The model has two fixed types and a fixed cost, and the good acts on the cell that takes it up; cells that adjust production to their surroundings (36), or payoffs that are accumulated over overlapping groups, behave differently. A full list is in *SI Appendix*, Section S10, and the relation of each result to earlier work, including the effect of assortment in groups without local competition (37), in Section S9.

Spatial structure, then, does not simply help cooperation. It changes which producers count: those in the middle of a group count more, and the first and the last count less. When every producer adds the same benefit, as in the linear games of standard theory, this makes no difference. For the nonlinear goods that cells actually produce, it decides whether structure helps producers or hurts them.

**Fig. 5.**
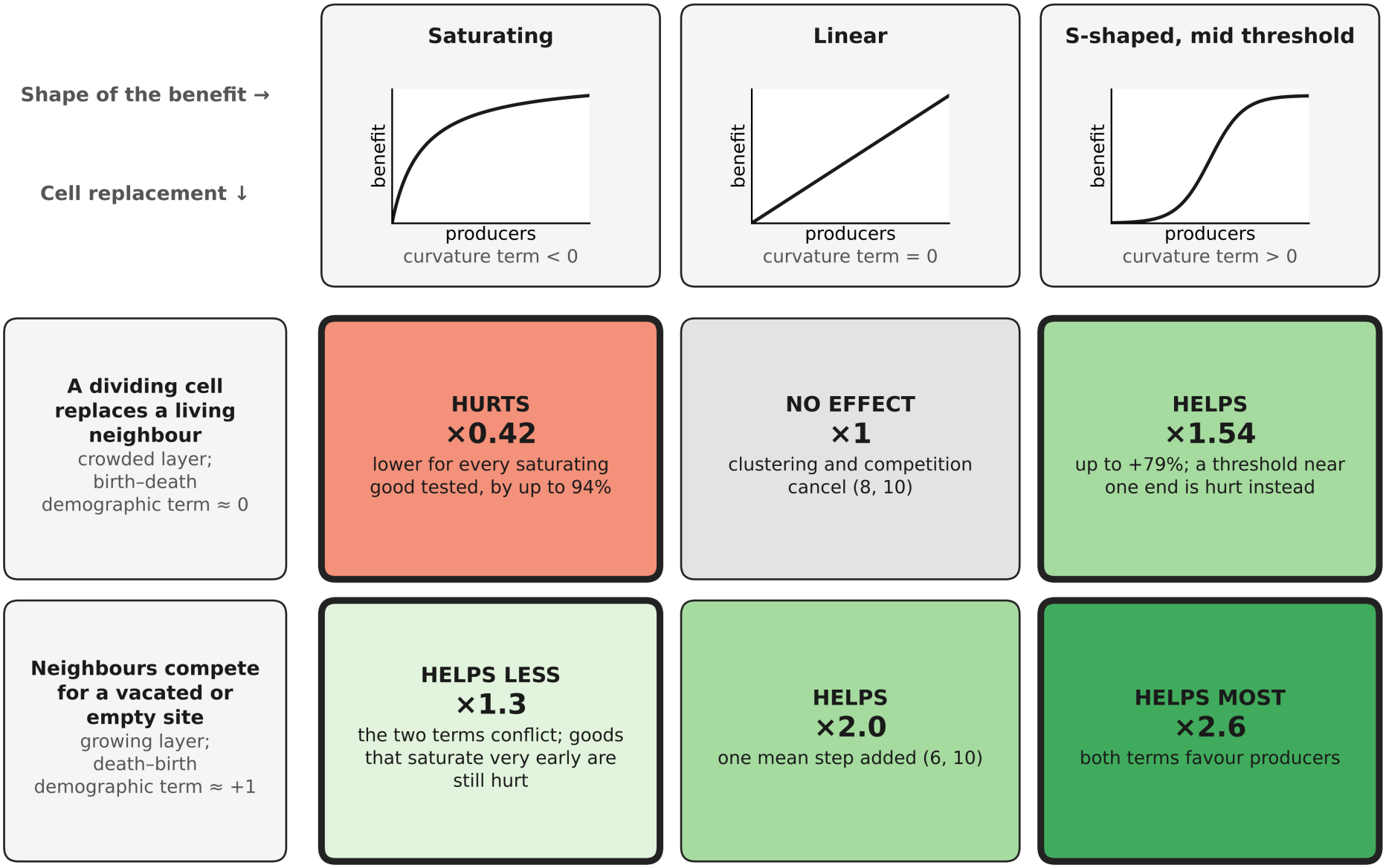
Whether spatial structure helps or hurts a public good depends on how cells replace one another and on the shape of the benefit. Each cell gives the critical cost on the triangular lattice (*n* = 7) as a multiple of its value in a well-mixed population, for the example goods of Figs. 1–3. Rows: the demographic term, which depends only on how cells replace one another. It is close to zero when a dividing cell replaces a living neighbour (birth–death updating, as in a crowded layer), and close to one mean step when neighbours compete for a vacated or empty site (death–birth updating, or growth into empty space). Columns: the curvature term, which depends only on the shape of the benefit (sketches: benefit against the number of producers). It is negative for saturating benefits, zero for linear and quadratic benefits, and positive for S-shaped benefits with a threshold in the middle of the group; S-shaped benefits with a threshold near one end of the group behave like saturating ones. The two terms add (Eq. 2). They have opposite signs only for saturating goods when neighbours compete for a vacated site; the demographic term then usually prevails, but goods that saturate very early are still hurt (Fig. 2A). The middle column is the case of linear games, from which the view that spatial structure favours cooperation, or at worst makes no difference, was drawn (5, 6, 8, 10). Thick outlines mark the cases in which the shape of the benefit changes that conclusion.

## Materials and Methods

### Model

Cells occupy the *N* sites of a regular network (in most cases a triangular lattice with periodic boundaries). A cell’s payoff is *b*(*K*) − *c* if it is a producer and *b*(*K*) otherwise, where *K* is the number of producers within the diffusion range of the cell, itself included. Benefits are scaled so that *b*(0) = 0 and *b*(*n*) = 1. Under birth–death updating a cell is chosen to reproduce with probability proportional to its fitness, 1 + *δ* × payoff, and its offspring replaces a random neighbour; under death–birth updating a random cell dies and its neighbours compete for the site in proportion to fitness. I also used pairwise comparison (a random cell takes the type of a random neighbour with a probability that increases with the payoff difference, either linearly or as a logistic function) and a model with empty sites. Well-mixed controls use groups of *n* cells drawn at random.

### Weights and critical costs

For each structure and update rule the weights *ω*(*m*) were obtained from the neutral process, by Monte Carlo sampling of the time between the appearance of a single mutant and its loss or fixation, and exactly for networks of up to 16 cells. Critical costs follow from Eq. 1. Proofs, including the linear-programming certificates and their verification in exact arithmetic, are in *SI Appendix*, Section S6.

### Simulations and exact computations

Simulations under strong selection used 400 to 2,500 cells and a mutation rate of 0.001 to 0.01; frequencies are time averages after a burn-in period. Fixation probabilities at arbitrary selection strength were computed exactly for triangular lattices of 12 to 25 cells by solving the Markov chain on configurations, reduced by the symmetries of the lattice. Parameters of every simulation are given in the figure legends and in *SI Appendix*, Section S12.

## Data, Materials, and Software Availability

The code, the linear-programming certificates of Theorems C, C′ and D, and the result tables behind every figure and table are provided as Dataset S1.

## Supporting Information

Notation. As in the main text, Δ*b*(*m*) = *b*(*m*) − *b*(*m* − 1) is the m-th step of the benefit, the change brought by the m-th producer, and the mean step is [*b*(*n*) − *b*(0)]/*n*; BD, PC and DB stand for birth–death, pairwise-comparison and death–birth updating; and costs are sometimes given as cost × group size, the unit of the main text (the mean step). Citations are by author and year; the full list is at the end. File names of code and result tables refer to Dataset S1.

### S1. Removing the effect of local competition

Archetti 2026a shows that positive assortment can impair cooperation in nonlinear public goods games because assortment shifts weight among the steps of the benefit function. Spatial structure creates positive assortment, so the same could happen in space. But in space, assortment is always accompanied by local competition (relatives compete with relatives), and that alone can cancel or reverse any benefit of assortment. A claim that ‘space impairs cooperation’ would be trivial if it only meant local competition.

Taylor 1992 and Grafen & Archetti 2008 showed that, in an inelastic viscous population, the benefit of assortment and the cost of local competition cancel exactly for additive social actions when the action affects fecundity and density regulation is local. The cancellation (Taylor’s cancellation) does not depend on the dispersal range. In evolutionary-graph terms this is birth–death (BD) updating, where *σ* = 1 for two-player games. Under death–birth (DB) updating competition is weaker than assortment and space helps, giving the *b*/*c* > *k* rule of Ohtsuki et al. 2006.

#### My calibration

I use BD, and the clonal pairwise-comparison (PC) rule of Masroni et al. 2023, as the null demography. With these, any linear or pairwise game is unaffected by space, up to an exact finite-size term (*n* − 1)/(*N* − 1) (Section S6.2), so any effect I find is due to nonlinearity alone. This is what makes the result non-trivial. DB is treated separately (Sections S6.2 and S7.8).

### S2. Model

- *N* cells on a regular graph of degree *k* (cycle *k* = 2, square lattice *k* = 4, triangular lattice *k* = 6 as a model of an epithelium, random 6-regular graph). Periodic boundaries.
- **Public good with diffusion range *D*.** Cell i’s group *G*(*i*) is itself plus all cells within graph distance *D* (*n* = 7, 19, 37 for *D* = 1, 2, 3 on the triangular lattice). *K*(*i*) = number of producers in *G*(*i*). Payoff *π*(*i*) = *b*(*K*(*i*)) − *c*·*s*(*i*). Steps Δ*b*(*m*) = *b*(*m*) − *b*(*m* − 1), *m* = 1, …, *n*.
- **Update rules.** BD: a parent is chosen in proportion to fitness 1 + *δπ* and its offspring replaces a random neighbour. PC: a random cell copies a random neighbour with probability given by the Fermi function of their payoff difference (the clonal ‘genetic’ rule of Masroni et al. 2023). DB: a random cell dies and neighbours compete for the gap in proportion to fitness.
- **Weak selection (*δ* → 0), rare mutation.** The first-order selection term per configuration is averaged over the neutral process. The neutral process (a random cell copies a random neighbour) is identical for BD, PC and DB on regular graphs; only the selection term differs.
- Weights *ω*(*m*) are computed by Monte Carlo over neutral excursions from a single mutant (Methods, Section S12), for the step payoffs 1[*K* ≥ *m*] and for the cost.

### S3. Space reweights the steps of the benefit

Producers are favoured by selection (higher abundance in mutation–selection balance, equivalently *ρ*(C) > *ρ*(D)) iff

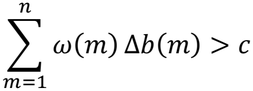

In a well-mixed population *ω*(*m*) = 1/*n* for every *m* (Gokhale & Traulsen 2010; Kurokawa & Ihara 2009), so the condition is [*b*(*n*) − *b*(0)]/*n* > *c*. Space acts only through the vector *ω*. This is the structure-coefficient form for multiplayer games of Tarnita et al. 2009, McAvoy & Hauert 2016 and Peña et al. 2016, and the step form of Archetti 2026a, where the weights come from the distribution of producers in a group.

#### Relation to structure coefficients

In the notation of Peña et al. 2016, with normalised coefficients *ς*(*j*) read as the distribution of the number *J* of producers among a focal individual’s *n* − 1 co-players, my weights are *ω*(*m*) = *P*(*J* ≥ max(*m* − 1, *n* − *m*)) − *P*(*J* ≤ min(*m* − 2, *n* − 1 − *m*)). Three properties then hold for every population structure, not only for mine: *ω*(*m*) = *ω*(*n* + 1 − *m*); the total is Σ*ω* = 2E[*J*] + 2 − *n*; and *ω*(1) = *ω*(*n*) = *ς*(*n* − 1). So the comparison between a structure and the well-mixed case rests on two things only: the total, and how the weights are spread around the middle step.

Fig. S1 shows the weights. Their shape is common to every graph, diffusion range and rule I tried: they are bell-shaped, with middle steps above 1/*n* and extreme steps below.

**Fig. S1.**
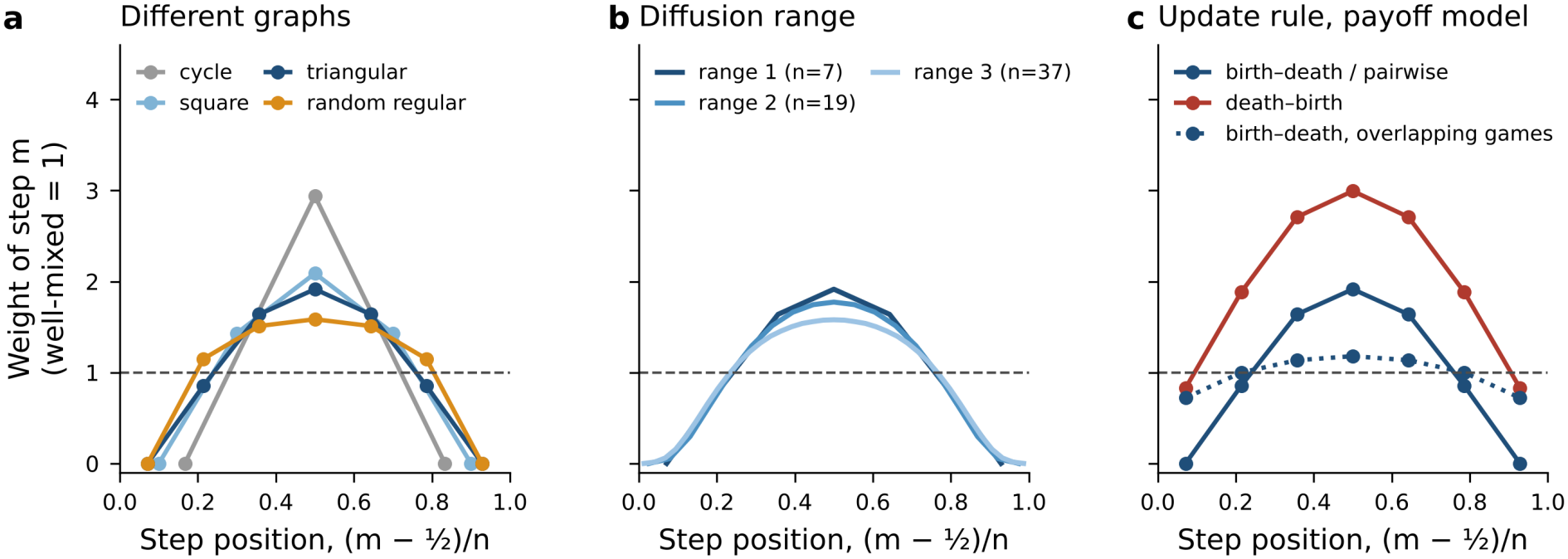
Weight of each step of the benefit function, relative to the well-mixed value 1/*n* (dashed line), for producers of a public good on regular graphs under weak selection. (a) Four graphs, birth–death updating, range 1. (b) Triangular lattice, diffusion ranges 1–3, birth–death. (c) Triangular lattice, range 1: birth–death or pairwise comparison (identical), death–birth, and birth–death with overlapping games. *N* = 400 (cycle *N* = 100). Weights from neutral excursions (Section S12).

**Table S1.**
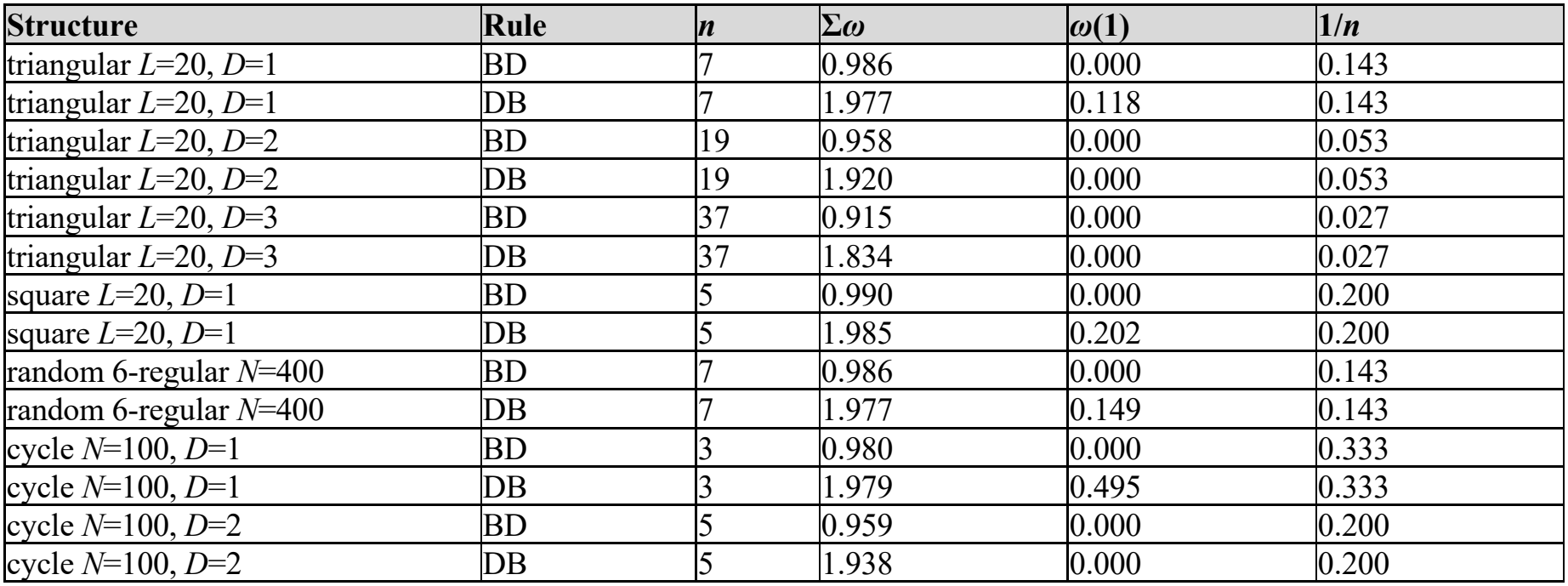
Total weight and weight of the first step, from neutral excursions (Monte Carlo). BD and PC are identical to three decimals in every case (not shown). The exact BD total is (*N* − *n*)/(*N* − 1) (Section S6.2): 0.985 for *N* = 400, *n* = 7; 0.955 for *n* = 19; 0.910 for *n* = 37; the simulated values agree within Monte Carlo error (about 0.001–0.005). The deficit from 1 is a finite-size effect.

### S4. The front identity

On a regular graph the first-order selection term under BD is 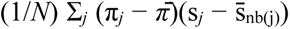. Because Σ*_j_* (s*_j_* − s̄_nb(j)_) = 0 on a regular graph, the mean-payoff term drops, and the rest is a sum over edges of (π*_j_* − π*_l_*)(s*_j_* − s*_l_*)/*k*, which is non-zero only on edges joining a producer (C) and a non-producer (D). PC gives the same sum up to a constant. Hence, under both rules,

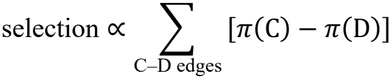

and the weight of step *m* is

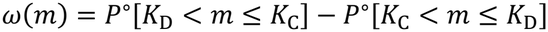

over boundary edges sampled from the neutral process (P°). Selection sees only the cluster front, and only the steps that separate the two sides of the front. This is the picture of an expanding front: inside a producer cluster all cells have the same payoff and nothing is selected; at the front, a producer whose group crosses a step that its non-producer neighbour’s group does not cross gains an advantage. For an S-shaped good with an intermediate threshold, the front typically sits on the steep part of the curve, so producers win there: the two fitness curves cross twice when the inflection point is intermediate.

BD and PC have identical weak-selection behaviour on regular graphs (Table S1). This is known. Allen & Nowak 2014 show that on vertex-transitive graphs birth–death, pairwise comparison and death–birth with selection on death all reduce to one condition: a cooperator must have a higher payoff than its neighbours, on average over the neutral process. They state it for pairwise games, but the argument does not depend on the game. The sum over front edges above is the same condition written differently, because edges between two producers cancel. What is new here is the formula for *ω*(*m*) in terms of the two ends of a front edge, which turns that condition into weights on the steps of any nonlinear good, for any range. Masroni et al. 2023 found that concave goods collapse under the clonal rule. That finding is a special case of the next two results.

#### The identity holds on any graph

When cells differ in their number of neighbours, pairwise comparison gives the same identity: selection is proportional to the sum over producer–non-producer edges of *π*(C) − *π*(D). A cell with *d* neighbours compares itself with each of them with probability 1/*d*, but its reproductive value is proportional to *d*, and the two cancel. Under birth–death the same holds with each edge weighted by 1/(d_C_·d_D_), because reproductive value is then proportional to 1/*d*. Both statements were checked against exact fixation probabilities on a 12-cell Voronoi graph (Section S7.5).

### S5. The end steps have no weight

With diffusion range *D* ≥ 1, the two cells of a boundary edge belong to each other’s group. So both groups contain at least one producer and at least one non-producer. The indicator 1[*K* ≥ 1] equals 1 on both sides and 1[*K* ≥ *n*] equals 0 on both sides. Therefore *ω*(1) = *ω*(*n*) = 0 exactly, on every regular graph, under BD and PC. For a cycle with *D* = 2 the same argument also removes steps 2 and *n*−1 (Table S1: weights 0, 0, 0.959, 0, 0). The first producer — the step that carries most of the value of saturating goods — is never rewarded at the front.

For the cycle with nearest-neighbour goods this is already in Renton & Page 2021: their BD structure coefficients are (1, *Z* − 2, 0) for a population of size *Z*, so that only the middle step of the benefit enters the condition for cooperation. The statement for any regular graph and any range, and the argument from the two ends of a front edge, are new as far as I found.

### S6. The curvature theorem

Let *d*(*m*) = *ω*(*m*) − 1/*n*. By the symmetry *ω*(*m*) = *ω*(*n*+1−*m*) (swapping types reverses the step order), and by Σ*ω* = 1 (large *N*, BD/PC), *d* has zero total and zero mean: Σ *d*(*m*) = 0 and Σ *m*·*d*(*m*) = 0. Summation by parts twice gives

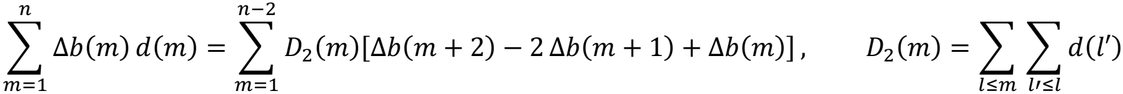

where the term in brackets is the second difference of the steps, a third difference of *b*, written Δ³*b* below. If *D*_2_(*m*) ≤ 0 for all *m* (*ω* is smaller than uniform in the convex order: it is less dispersed), then:

- space **impairs** cooperation (lowers the critical cost) for every good whose steps are convex (Δ³*b* ≥ 0);
- space **promotes** cooperation for every good whose steps are concave (Δ³*b* ≤ 0);
- space is **neutral** for linear and quadratic *b* (Δ³*b* = 0).

A sufficient condition for *D*_2_ ≤ 0 is that the weights are symmetric and unimodal (Section S6.1). I verified *D*_2_ ≤ 0 (maximum 0 within 10⁻¹⁵) for all 14 structure × rule combinations, and checked the theorem on 5,000 random convex-step and 5,000 random concave-step goods per combination: 100% of convex-step goods were impaired and 100% of concave-step goods were promoted, relative to the same-total uniform weights (theorem_check.csv).

#### Relation to the ordering of population structures

The device used here, comparing two sets of weights through convex functions when they cross twice, is in the supplement of Peña, Wu & Traulsen 2016 (their Lemma 1 and Proposition 2): if the difference between the normalised structure coefficients of two structures has the sign pattern +, −, +, the first is larger in the increasing convex order, and there are games with convex gains from flipping that only the first favours and games with concave gains that only the second favours. They use this to show that such structures cannot be ranked, with a club good as the example, and note the same pattern for aspiration dynamics (binomial coefficients) against the Moran process (uniform coefficients). Two things are added here. First, the weights: for space under BD and PC they are bell-shaped with zero ends and the same total as the uniform weights, so space and the well-mixed population are exactly such an unrankable pair. Second, the condition: for a public good the gains from flipping, *b*(*j*+1) − *b*(*n*−1−*j*) − *c*, are neither convex nor concave for the standard saturating and S-shaped benefits, so their proposition does not say which goods fall on which side. Because the weights are symmetric, only the symmetrised gains matter, and these are convex or concave exactly when the steps of *b* are. That is the condition Δ³*b* ≥ 0 or ≤ 0 above.

#### S6.1 Proof that the weights are less spread out than uniform

The theorem needs *ω* to be smaller than uniform in the convex order. The proof splits into a general lemma, which reduces this to a simple shape condition, and results showing when the shape condition holds.

##### **Lemma 1** (shape is enough)

If the weights are symmetric (*ω*(*m*) = *ω*(*n*+1−*m*)) and unimodal (rising to the middle step and falling after it), then *ν* = *ω*/Σ*ω* is smaller than the uniform distribution on {1, …, *n*} in the convex order. *Proof.* Slice *ω* horizontally (a layer-cake decomposition): a symmetric unimodal sequence is a sum, with nonnegative coefficients, of indicator functions of centred blocks of consecutive steps. The coefficient of each block is the drop in *ω* at its edge, which is nonnegative exactly because *ω* is unimodal. For a centred block *J* and a convex function *φ*, the symmetrised function *φ*(*c*+*y*) + *φ*(*c*−*y*) increases with |*y*|, so its values outside *J* are at least its maximum inside *J*; hence the average of *φ* over all *n* steps is at least its average over *J*. So each block’s uniform distribution lies below the full uniform in the convex order, and so does any mixture of them with the same mean. ∎

This gives the exact decomposition, valid for *any* update rule and payoff model with symmetric weights:

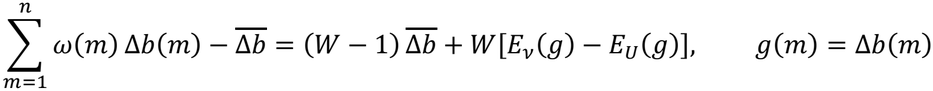

Here *W* = Σ*ω* is the total weight. The first term is the demographic term: the net balance of assortment and local competition, which acts like a linear good. It is zero under BD and PC (*W* = 1), positive under DB. The second term, *κ*, is the curvature term: by Lemma 1, whenever the weights are unimodal it is ≤ 0 for every good with convex steps, ≥ 0 for every good with concave steps, and 0 for linear and quadratic goods. This makes formal the statement that the effect is not due to local competition: the competition balance enters only through the first term.

##### **Lemma 2** (unimodality means assortment at the front)

Under BD and PC, on any regular graph and for any diffusion range, *ω*(*m*) = *P*(K_C_ ≥ *m*) − *P*(K_D_ ≥ *m*) over boundary edges (Section S4), and the symmetry between types gives law(K_D_) = law(*n* − K_C_). Therefore *ω*(*m*+1) − *ω*(*m*) = *P*(K_D_ = *m*) − *P*(K_C_ = *m*), and *ω* is unimodal if and only if

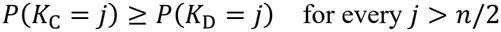

In words: at the front, a group with any given producer majority is at least as likely to surround the producer as the non-producer. This is positive assortment measured at the front, one group composition at a time. A sufficient condition is that K_C_ is larger than K_D_ in the likelihood-ratio order. So the full result reads: **wherever spatial assortment holds at the cluster front in this sense, space impairs every public good with convex steps and promotes every good with concave steps.**

##### Where front assortment is proven

- **Cycle, any range *D*, any *N* (exact).** With nearest-neighbour replacement, the mutant lineage always occupies a single interval of the cycle. A boundary producer then has K_C_ = min(*L*, *D*+1) producers in its group and its non-producer neighbour K_D_ = min(*L*, D), where *L* is the length of the interval, so every boundary edge contributes only to step *D*+1. The weights are a point mass on the middle step, the least spread-out distribution possible (matches the simulated (0, 0, 0.959, 0, 0) for *D* = 2).
- **Random regular graphs, any degree *k* ≥ 3 (pair approximation).** At producer frequency *x*, the other *k*−1 neighbours of a producer are producers independently with probability *x* + *θ*(1−*x*), and those of a non-producer with probability *x*(1−*θ*), where *θ* = 1/(*k*−1) is the neutral (voter-model) pair correlation. Boundary edges at frequency *x* are weighted by their number, ∝ *x*(1−*x*), times the neutral sojourn density, ∝ 1/*x* + 1/(1−*x*), which gives a flat weight in *x*. The difference of binomial tails is an integral of a Bernstein basis polynomial, which gives

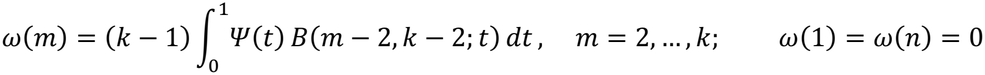

where *B*(*j*, *N*; *t*) is the Bernstein basis polynomial and Ψ(*t*) is the length of the set of frequencies whose window [*x*(1−*θ*), *x*(1−*θ*)+*θ*] contains *t*: a symmetric trapezoid, hence unimodal. The Bernstein basis is a totally positive kernel that maps constants to constants, so by the variation-diminishing property a unimodal Ψ gives unimodal weights. Lemma 1 then applies, for every *k*. The same formula gives Σ*ω* = (*k*−1)*θ* = 1 exactly (Taylor’s cancellation). For *k* = 6 it predicts (0, 0.154, 0.225, 0.242, 0.225, 0.154, 0); simulation gives (0, 0.164, 0.216, 0.226, 0.216, 0.164, 0). As *k* grows the weights flatten towards uniform over the interior steps (*k* = 12: 0.062, 0.090, 0.098, 0.100, …), so the effect shrinks with degree. This links the result to the Bernstein-polynomial framework of Archetti 2026b: the spatial weights are the Bernstein coefficients of a smoothed version of the front window.

- **Numerically, everywhere else.** All 27 simulated weight vectors (four graphs, ranges 1–3, BD, PC, DB, own-neighbourhood and overlapping-games payoffs) are symmetric to 10⁻¹⁶ and unimodal. In 120,000 random symmetric unimodal sequences (*n* = 3 to 37), the largest value of *D*_2_ was 9×10⁻¹⁵, i.e. zero, as Lemma 1 requires.

##### Status

Front assortment on two-dimensional lattices is established numerically, not proven; the pair approximation is only an approximation (it overestimates the peak by about 7% at *k* = 6). Section S6.2 takes a different route, which needs neither unimodality nor front assortment, and gives proofs for lattices.

#### S6.2 Proofs for lattices from three exact facts

A second route gives rigorous results for lattices without knowing the shape of the weights. Under BD and PC, on any regular graph and for any diffusion range, the distribution of K_C_ (producers in the group of the producer end of a boundary edge) satisfies three exact facts.

- **Fact 1 (end steps).** 1 ≤ K_C_ ≤ *n* − 1, because the two ends of a boundary edge are in each other’s group (Section S5).
- **Fact 2 (type symmetry).** K_D_ has the same distribution as *n* − K_C_.
- **Fact 3 (exact total; Taylor’s cancellation in closed form).** Σ*ω* = E[K_C_ − K_D_] = (*N* − *n*)/(*N* − 1).

*Proof of Fact 3.* Let *τ*(*x*, *y*) be the expected number of updates during which cells *x* and *y* differ in the neutral process, started from a single mutant. Averaging over one update gives 2*τ*(*x*, *y*) − ⟨*τ*(*z*, *y*)⟩ − ⟨*τ*(*x*, *z*′)⟩ = 2 for *x* ≠ *y*, where the brackets average over the neighbours *z* of *x* and *z*′ of *y*. Summing this over all pairs of cells shows that the mean of *τ* over edges is *N* − 1. The time-integrated sum of K_C_ − K_D_ over boundary edges can be written with the same pair terms *τ*, and the same equation, summed over each cell’s group, gives (*N* − 1) − (*n* − 1) per edge. The ratio is (*N* − *n*)/(*N* − 1). ∎

On vertex-transitive graphs Fact 3 is also a special case of Theorem 16 of Allen & Nowak 2014 for separate interaction and replacement graphs: a linear good shared equally among the *n* cells in range is a donation game on an interaction graph in which each cell interacts with itself with weight 1/*n*, and their condition −*c*(*N* − 1) + *B*(*N*/*n* − 1) > 0, with B = nβ the total benefit produced, is *β*(*N* − *n*) > *c*(*N* − 1). The supplement of Allen, Gore & Nowak 2013 gives the same condition directly for a linear diffusible good under birth–death, *b*(Nφ₀ − 1) > *c*(*N* − 1), where *φ*₀ is the share of its product that a producer keeps (1/*n* here).

For nearest-neighbour groups Fact 3 is equivalent to a known threshold for linear public goods, *r* > *n*(*N* − 1)/(*N* − *n*): Renton & Page 2021 for the cycle (*b*/*c* > 3(*Z* − 1)/(*Z* − 3)) and Wang & Su 2026 for regular graphs. It is the same threshold as in a well-mixed population of finite size (Kurokawa & Ihara 2009; Gokhale & Traulsen 2010). The extension to any symmetric interaction neighbourhood is, as far as I found, new in this form; it is what the cancellation of Taylor 1992 and Grafen & Archetti 2008 leads one to expect.

Fact 3 holds for any group that contains the focal cell, has the same size *n* everywhere and is defined by a symmetric relation (for example all cells within distance *D*). By Facts 1–3, *ω*(*m*) = *P*(K_C_ ≥ *m*) − *P*(K_C_ ≤ *n* − *m*) is a linear function of a probability distribution on {1, …, *n* − 1} whose mean is fixed. The set of such distributions is a polytope whose corners are distributions on two values. Any linear inequality in *ω* therefore only needs checking at these few corners.

##### Theorem A (full curvature theorem, groups of up to 5)

For every regular graph with group size *n* ≤ 5 and *N* ≥ 15, *ω*/Σ*ω* is smaller than uniform in the convex order; so space impairs every convex-step good and promotes every concave-step good. This covers the **square lattice** and the **honeycomb lattice** with nearest-neighbour goods, cycles with range 1 or 2, and any graph of degree 3 or 4. For *n* = 6 (degree 5) the same holds in the large-population limit. *Proof for n = 5.* By Facts 1 and 2, *ω* = (0, *α*, *σ* − 2*α*, *α*, 0) with *σ* = Σ*ω* and *α* = *P*(K_C_ = 4) − *P*(K_C_ = 1). The convex-order conditions reduce to *α* ≤ 0.6*σ*. Fact 3 gives 3*α* + [*P*(K_C_ = 3) − *P*(K_C_ = 2)] = *σ*; since the probabilities sum to at most 1, *α* ≤ (1 + *σ*)/4, and (1 + *σ*)/4 ≤ 0.6*σ* when *σ* ≥ 5/7, i.e. *N* ≥ 15. For *n* = 4 the weights are forced to be (0, *σ*/2, *σ*/2, 0). ∎

##### Theorem B (Bernstein goods, groups of up to 7, every population size)

For every regular graph with group size *n* ≤ 7, which includes the **triangular lattice** with nearest-neighbour goods, space strictly lowers the critical cost of every good whose steps are geometric, Δ*b*(*m*) ∝ w^m^ with *w* ≠ 1, and of every positive mixture of such goods. By Bernstein’s theorem on completely monotone functions, the mixtures with *w* < 1 include every good whose benefit is a Bernstein function (a function whose derivative is completely monotone): Michaelis–Menten *j*/(*K* + *j*), exponential saturation 1 − *e*^−λj^, powers j^q^ with *q* < 1, log(1 + *j*). With *w* > 1 they include Hauert et al.’s synergy and exponentially accelerating goods. *Proof.* For fixed *w* the spatial critical cost is linear in the distribution of K_C_, so its maximum over the polytope is at a corner. For *n* = 7 there are nine corner families (K_C_ on {i, *j*}, i ≤ 3, *j* ≥ 4). At each, well-mixed minus spatial critical cost is a polynomial of degree 6 in *w*, linear in *σ*. It is non-negative on 0 < *w* < 1 at *σ* = 0 and strictly positive at *σ* = 1, hence positive for every *N*; this was checked exactly with Sturm sequences (computer algebra). The case *w* > 1 follows from *ω*(*m*) = *ω*(*n* + 1 − *m*). ∎

Theorem B is the link to the Bernstein framework of Archetti 2026b in a second sense: the saturating goods for which space is provably harmful are the Bernstein functions.

##### Where the three facts stop

For *n* = 7 the three facts do not settle the full class of convex-step goods: a front distribution with K_C_ = 3 or 6 (probabilities 2/3 and 1/3) satisfies all three and violates the convex order. What is needed is small: two inequalities, *ω*(2) ≤ (3/7)Σ*ω* and 2*ω*(2) + *ω*(3) ≤ (6/7)Σ*ω*, which are *D*_2_(2) ≤ 0 and *D*_2_(3) ≤ 0. Simulation gives *D*_2_(2) = −0.303 ± 0.001 and *D*_2_(3) = −0.369 ± 0.001 at *N* = 400. For the triangular lattice both can be proven by adding more exact information about the neutral process (Theorem C).

##### Theorem C (triangular lattice, full curvature theorem; computer-assisted)

On the *L* × *L* triangular torus with nearest-neighbour goods (*n* = 7), under BD and PC, *ω*/Σ*ω* is smaller than uniform in the convex order for every *L* from 5 to 1,200, for *L* = 1,500, 2,000, 3,000 and 4,000, and in the infinite-lattice limit. So on the triangular lattice space impairs every convex-step good and promotes every concave-step good.

*Proof.* The argument has four parts.

- **A cell and its six neighbours.** With range 1, a producer with *K* cells of its own type in its closed neighbourhood (itself included) has 7 − *K* front edges, each with K_C_ = *K*. So *P*(K_C_ = *k*) is proportional to (7 − *k*) *q*(*k*), where *q*(*k*) is the time, in the neutral process, during which a cell has exactly *k* cells of its own type in its closed neighbourhood. The weights therefore depend only on the two-type pattern that a cell and its six neighbours form.
- **Exact constraints on the patterns.** Let *μ* be the time-integrated measure, started from one mutant and symmetrised over the two types, of every two-type pattern in the 19 cells within two steps of a cell (262,143 non-uniform patterns). It is non-negative and satisfies four sets of linear equations. (a) Pair functions: the patterns that separate two given cells have total measure *a*(*d*) = *G*(0) − *G*(*d*), where *G* is the Green function of the random walk on the torus; in the infinite lattice a is the potential kernel, with *a*(1) = 1, *a*(√3) = 6√3/*π* − 2 and *a*(2) = 8 − 12√3/*π*. (b) Translation invariance: the pattern around a neighbour has the same measure as the same pattern around the cell. (c) Flow balance: for each of the 63 non-uniform patterns of the inner seven cells, updates of those cells carry as much measure into the pattern as out of it, apart from a source of 6/*N* for the seven patterns in which one cell stands alone; this uses the 12 outer cells, from which the inner cells copy. (d) The 12 symmetries of the lattice that fix the cell.
- **First inequality, by hand.** For a pattern in which the set A of neighbours shares the centre’s type, let E_adj_ and E_opp_ be the numbers of adjacent and of opposite pairs of neighbours that A separates, and *K* = 1 + |A|. For all 63 patterns, −¼(7 − *K*) + ¾E_adj_ − ¼E_opp_ is at least 1 if *K* = 6, at least −6 if *K* = 1 and at least 0 otherwise (direct enumeration). Integrating against *μ* and using (a) gives 6*ω*(2) ≤ 3 − ¾a(2), that is *ω*(2) ≤ 3√3/(2*π*) − ½ = 0.327 in the infinite lattice, below 3/7 = 0.429.
- **Second inequality, by linear programming.** The largest value of 2*ω*(2) + *ω*(3) over all non-negative measures that satisfy (a)–(d) is the value of a linear program. By duality, an upper bound is given by any vector of multipliers, one per equation, whose combination dominates the objective on every pattern; the bound is then the same combination of the right-hand sides. One vector of 148 multipliers, found for the infinite lattice, satisfies the 262,143 pattern inequalities (largest violation 10⁻¹⁴ in floating point, which is added to the bound) and serves every population size, because only the right-hand sides, 22 values of the pair function and the source 6/*N*, depend on *N*. It gives 2*ω*(2) + *ω*(3) ≤ 0.648 in the infinite lattice, against 6/7 = 0.857, and *ω*(2) ≤ 0.213. For every torus listed in the theorem the two bounds are below the thresholds (3/7)Σ*ω* and (6/7)Σ*ω*, by at least 0.114 and 0.064; the smallest margins are at *L* = 5. ∎

The same linear programs bound each weight of the infinite triangular lattice from both sides: 0.022 ≤ *ω*(2) ≤ 0.213, 0.164 ≤ *ω*(3) ≤ 0.320 and 0.113 ≤ *ω*(4) ≤ 0.490 (Monte Carlo: 0.122, 0.234, 0.274). As a check of the equations, a simulation of 400,000 neutral excursions on the 6 × 6 torus satisfies the pair equations and the flow-balance equations within 0.12%, which is the sampling error; without the source term the flow balance is off by 23%.

##### Limits of Theorem C

Dual feasibility of the certificate has been checked in exact arithmetic: the multipliers were rounded to multiples of 10⁻⁶ and the 262,143 pattern inequalities were evaluated with integers (the constraint matrices and the objective are integer-valued). The rounded multipliers violate the inequalities by at most 4.5 × 10⁻⁶ per pattern, which is added to the bound; the margins are unchanged (0.114 and 0.064 at *L* = 5; 0.216 and 0.209 in the limit). The only floating-point quantities left are the 22 values of the pair function. On the tori where I compared them with 40-digit direct sums (*L* = 5, 6, 7, 12, 30) they agree to 10⁻¹⁵, and an error *ε* in a pair function changes the bounds by at most 1.8*ε*. Tori larger than 4,000 × 4,000 are covered only through the limit, where I take the convergence of the pair functions as given (at *L* = 4,000 they differ from their closed forms by 2 × 10⁻⁷). Rectangular tori were not checked. The method does not extend to larger groups as it stands: for range 2 the corresponding window has 2³⁶ patterns, and for the Moore neighbourhood (5 × 5 window, about 2 million orbits) the linear program has several hundred million non-zero coefficients, more than the memory of the machine I used. For larger groups (*n* = 9, the Moore neighbourhood; *n* = 19, range 2) the three facts prove impairment only for strongly saturating goods (for *n* = 9: Michaelis–Menten with *K*/*n* ≤ 0.15, geometric steps with *w* ≤ 0.32, powers *q* ≤ 0.9), and the full theorem rests on numerical weights.

##### Theorem C′ (simple cubic lattice; computer-assisted)

On the *L* × *L* × *L* cubic torus with nearest-neighbour goods (six neighbours, *n* = 7), under BD and PC, *ω*/Σ*ω* is smaller than uniform in the convex order for every *L* from 7 to 40, for *L* = 48, 64, 80, 96, 128 and 160, and in the infinite-lattice limit. So in three dimensions, too, space impairs every convex-step good and promotes every concave-step good.

*Proof.* As for Theorem C, with the 25 cells within two steps of a cell: 16,777,215 non-uniform patterns in 372,263 orbits under the 48 symmetries of the cube; 20 pair equations, 63 translation equations and 63 flow-balance equations. One vector of 146 multipliers per inequality, found at *L* = 96 and rounded to multiples of 10⁻⁶, satisfies every pattern inequality in exact integer arithmetic up to 1.2 × 10⁻⁵ per pattern, which is added to the bound. In the limit it gives *ω*(2) ≤ 0.351 against 3/7 = 0.429, and 2*ω*(2) + *ω*(3) ≤ 0.848 against 6/7 = 0.857. The margins are 0.078 and 0.0095, and they stay positive down to *L* = 7 (0.070 and 0.0024). ∎

The second margin is thin. For *L* = 5 and *L* = 6 the linear program falls short by 0.008 and 0.001 even when it is solved for that size, so these two sizes are not covered. As on the triangular lattice, the pair functions alone are not enough (bounds 0.463 and 1.000); the flow-balance equations carry the proof. The bounds on single weights at *L* = 96 are 0.007 ≤ *ω*(2) ≤ 0.351 and 0.106 ≤ *ω*(3) ≤ 0.354; *ω*(4) is bounded only from above (0.603).

##### Death–birth: the weights have the same structure

Under death–birth a random cell dies and its neighbours compete for the site in proportion to their fitness. To first order in selection strength, the expected change in the number of producers is proportional to Σ p₂(*x*, *y*)(π*_x_* − π*_y_*) over producers *x* and non-producers *y*, where p₂(*x*, *y*) is the probability that a two-step random walk from *x* ends at *y*. A producer competes with the cells two steps away, because those are the other neighbours of the site to be filled (this is the condition *f*(0) > *f*(2) of Allen & Nowak 2014 for pairwise games). The neutral process is the same as under birth–death. So the death–birth weights are

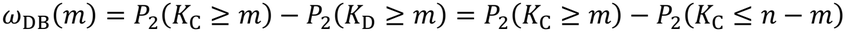

where P₂ runs over pairs of a producer and a non-producer weighted by p₂, and the second form uses the symmetry between the two types. Three things follow. The death–birth weights are symmetric, ω_DB_(*m*) = ω_DB_(*n* + 1 − *m*), like the birth–death ones; this holds to 10⁻⁶ on the 12-cell graphs of Section S7.4 and, within sampling error, in all my Monte Carlo weights (weights_by_structure.csv). The end weights are ω_DB_(1) = ω_DB_(*n*) = P₂(K_C_ = *n*), the probability that the producer of such a pair is surrounded by producers: zero as soon as the good reaches the cells two steps away, positive for nearest-neighbour goods. And the total is 2(*N* − *n*)/(*N* − 2) (Allen & Nowak 2014, Theorem 18).

##### Theorem D (death–birth, square and triangular lattices; computer-assisted)

Under death–birth with nearest-neighbour goods, ω_DB_/Σω_DB_ is smaller than uniform in the convex order on the *L* × *L* square torus for every *L* from 6 to 80 and on the *L* × *L* triangular torus for every *L* from 10 to 80, on both for *L* = 100, 150, 240, 400, 800, 1,200, 2,000 and 4,000, and in the infinite-lattice limit. On these lattices the critical cost under death–birth is therefore

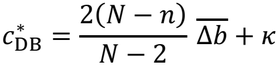

with a curvature term *κ* that is negative for every good with convex steps and positive for every good with concave steps, as under birth–death. Death–birth changes the demographic term, not the rule for the shape.

*Proof.* A producer and a non-producer two steps away lie inside the two-ring window of Theorem C, so P₂(K_C_ = *k*) is a linear function of the same pattern measure *μ*, with the same constraints. Because the weights are symmetric and have a known total, the convex order is equivalent to (*n* − 1)/2 inequalities: Σ over *l* ≤ *j* of (*j* + 1 − *l*)·ω_DB_(*l*) ≤ *j*(*j* + 1)Σω_DB_/(2n), for *j* = 1, 2 on the square lattice and *j* = 1, 2, 3 on the triangular lattice. Each is bounded by a dual certificate, rounded to multiples of 10⁻⁶ and checked in exact integer arithmetic (violations up to 1.1 × 10⁻⁵ per pattern, added to the bound). In the limit the bounds and thresholds are 0.339 < 0.400 and 1.137 < 1.200 on the square lattice, and 0.219 < 0.286, 0.794 < 0.857 and 1.665 < 1.714 on the triangular lattice. One certificate per inequality serves every size from *L* = 6 (square) and *L* = 11 (triangular); at *L* = 10 on the triangular lattice the third inequality needs its own linear program (margin 0.001). ∎

Three remarks. (i) The same linear program returns the total exactly: its upper and lower bounds on Σω_DB_ coincide with 2(*N* − *n*)/(*N* − 2) to five digits, an independent check of the death–birth objective. (ii) The bounds on single weights are 0.070 ≤ ω_DB_(1) ≤ 0.339 on the square lattice (Monte Carlo 0.202) and 0.042 ≤ ω_DB_(1) ≤ 0.220 on the triangular lattice (Monte Carlo 0.119). (iii) For smaller tori (square *L* = 5; triangular *L* = 5 to 9) the linear program is not tight enough and the statement is not proven, although the exact weights of the 12-cell tori satisfy it. On the cycle with range 1 the normalised death–birth weights are (¼, ½, ¼) at the sizes computed (12 and 100 cells), again less spread out than uniform. On random regular graphs of degree 6 the Monte Carlo weights satisfy the three inequalities with margins of 0.13 to 0.29. For the simple cubic lattice the method does not settle death–birth: the bound on ω_DB_(1) is 0.360 against a threshold of 0.286.

##### Exact checks

I solved the neutral process exactly (all 2^N^ configurations) on 11 small graphs: cube, Petersen graph, Frucht graph (no symmetries), honeycomb, square and triangular tori with 15–16 cells, two circulant graphs, a cycle with range 2 and a square torus with range 2. In every case the end weights are zero, Fact 2 holds, and the total equals (*N* − *n*)/(*N* − 1), all to 10⁻¹³; *D*_2_ ≤ −1/*n* < 0 in every case (exact_small_graphs.csv).

**Table S2.** What is proven. ‘Proven’ means from Facts 1–3 alone, except for the triangular and cubic lattices (Theorems C and C′), for the own-neighbourhood payoff model under birth–death or pairwise-comparison updating. Under death–birth the same convex order is proven for the square lattice (*L* ≥ 6) and the triangular lattice (*L* ≥ 10) (Theorem D).

| **Structure (BD or PC)** | **Group size *n*** | **All convex-step / concave-step goods** | **Bernstein goods; geometric steps** |
|---|---|---|---|
| Cycle, any range | any | proven (exact weights) | proven |
| Honeycomb lattice; any graph of degree 3 | 4 | proven | proven |
| Square lattice (4 neighbours); any graph of degree 4 | 5 | proven (*N* ≥ 15) | proven |
| Any graph of degree 5 | 6 | proven in the large-N limit | proven |
| Triangular lattice | 7 | proven, computer-assisted (*L* × *L* tori, *L* ≥ 5; Theorem C) | proven |
| Simple cubic lattice (6 neighbours, three dimensions) | 7 | proven, computer-assisted (*L* × *L* × *L* tori, *L* ≥ 7; Theorem C′) | proven |
| Other graphs of degree 6 | 7 | numerical | proven |
| Random regular graphs, any degree | any | pair approximation | pair approximation; proven if *n* ≤ 7 |
| Square lattice, Moore neighbourhood; range 2 or more | 9 or more | numerical | proven only if strongly saturating |

**Which goods have convex steps?** This is the key practical point: the class is large and contains most goods studied in the literature.

**Table S3.** Classes of goods and the predicted effect of space under the calibrated (BD or PC) demography. Note that ‘convex steps’ is about the third difference of *b*, not about whether *b* is concave: concave saturating goods and strongly convex goods both have convex steps.

| **Benefit function** | **Steps** | **Effect of space (BD/PC)** |
|---|---|---|
| Michaelis–Menten *j*/(*K*+*j*) | convex (decreasing, flattening) | impairs |
| Exponential saturation 1 − *e*<sup>−λj</sup>, either sign of *λ* | convex (geometric) | impairs |
| Geometric discounting and synergy (Hauert et al. 2006) | convex (geometric) for every *w* | impairs |
| Power j<sup>q</sup>, *q* < 1 | convex | impairs |
| Power j<sup>q</sup>, 1 < *q* < 2 | concave | promotes (weakly) |
| Power j<sup>q</sup>, *q* > 2 | convex | impairs |
| Volunteer's dilemma / first producer 1[*j* ≥ 1] | *a* single step at *m* = 1 | impairs strongly |
| Sigmoid, threshold near 0 or *n* | convex over the group | impairs |
| Sigmoid, threshold in the middle of the group | concave if gentle; bell-shaped if steep (theorem not applicable) | promotes (steep case: from the weights, Fig. S2) |
| Linear, quadratic | constant / linear | neutral |

### S7. How large is the effect, and does it survive strong selection?

#### S7.1 Shape families (weak selection)

I computed the percentage change in the critical cost caused by space, 100·(c_space_ − c_wm_)/c_wm_, where c_space_ and c_wm_ are the critical costs, across five one-parameter families (Fig. S2, Table S4).

**Fig. S2.**
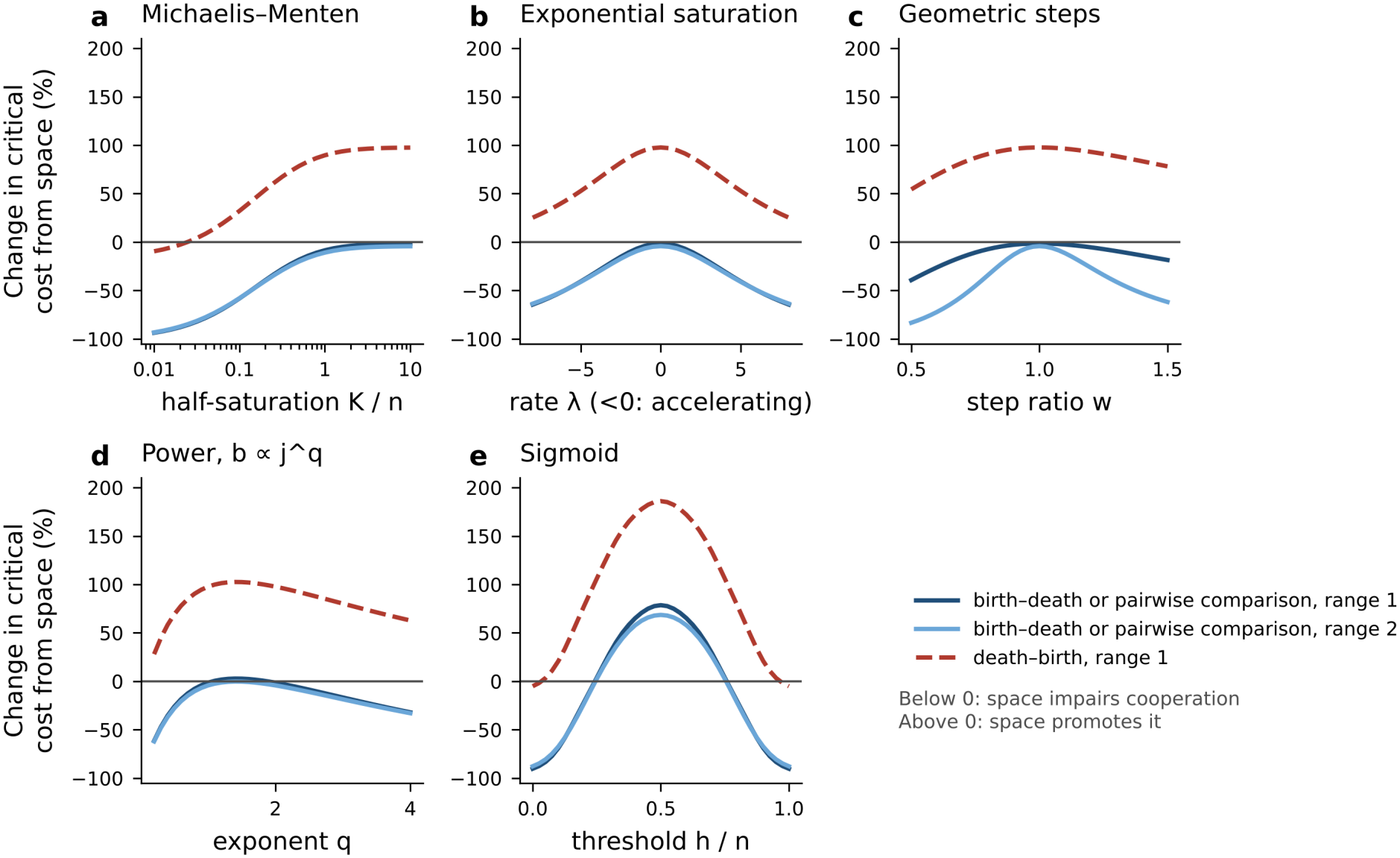
Change in the critical cost caused by spatial structure (triangular lattice, *N* = 400) for five families of benefit functions. Below 0, space impairs cooperation. Solid lines: birth–death or pairwise comparison (calibrated so that linear goods are neutral) with diffusion range 1 and 2. Dashed: death–birth, range 1. Weak selection; critical costs from the weights in Fig. S1.

**Table S4.** How often space lowers the critical cost, and by how much, across the parameter grid of each family (triangular lattice, *N* = 400). The linear member of each family shows −1.4% (range 1) and −4.2% (range 2): the finite-size deficit of Table S1. In particular, at range 2 this offset makes all powers ‘impaired’; in a large population powers with 1 < *q* < 2 would be weakly promoted.

| **Family** | **Rule, range** | **Impaired** | **Median change** | **Range** |
|---|---|---|---|---|
| Michaelis-Menten *K* | BD, range 1 | 31/31 | -28% | -94% to -2% |
| exponential saturation lambda | BD, range 1 | 33/33 | -31% | -64% to -1% |
| geometric step ratio *w* | BD, range 1 | 41/41 | -9% | -39% to -1% |
| power *q* | BD, range 1 | 31/39 | -12% | -61% to +3% |
| sigmoid threshold *h* | BD, range 1 | 20/41 | +4% | -90% to +79% |
| Michaelis-Menten *K* | DB, range 1 | 4/31 | +67% | -10% to +98% |
| exponential saturation lambda | DB, range 1 | 0/33 | +64% | +25% to +98% |
| geometric step ratio *w* | DB, range 1 | 0/41 | +89% | +54% to +98% |
| power *q* | DB, range 1 | 0/39 | +86% | +28% to +103% |
| sigmoid threshold *h* | DB, range 1 | 4/41 | +106% | -5% to +186% |
| Michaelis-Menten *K* | BD, range 2 | 31/31 | -29% | -93% to -4% |
| exponential saturation lambda | BD, range 2 | 33/33 | -32% | -64% to -4% |
| geometric step ratio *w* | BD, range 2 | 41/41 | -40% | -83% to -4% |
| power *q* | BD, range 2 | 39/39 | -14% | -62% to -0% |
| sigmoid threshold *h* | BD, range 2 | 20/41 | +2% | -88% to +69% |
| Michaelis-Menten *K* | DB, range 2 | 11/31 | +48% | -83% to +92% |
| exponential saturation lambda | DB, range 2 | 6/33 | +45% | -13% to +92% |
| geometric step ratio *w* | DB, range 2 | 11/41 | +30% | -52% to +92% |
| power *q* | DB, range 2 | 1/39 | +75% | -21% to +99% |
| sigmoid threshold *h* | DB, range 2 | 10/41 | +111% | -59% to +207% |

#### S7.2 Validation and strong selection

Weak selection with rare mutation is the regime where the theory is exact. I checked it two ways.

**Table S5.**
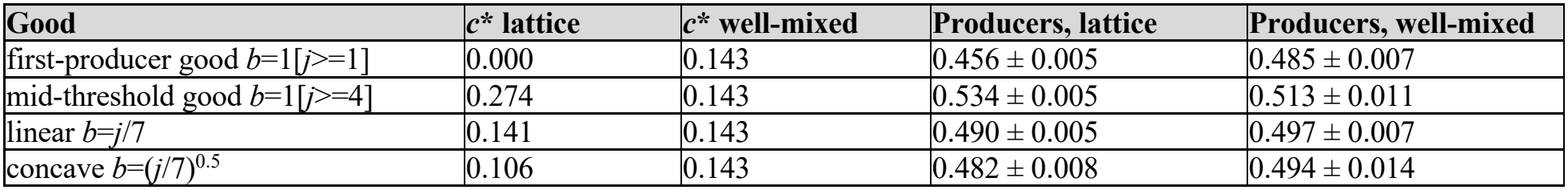
Birth–death, *δ* = 0.05, *u* = 0.01, *N* = 400, 4×10⁷ events, 4 replicates (mean ± SD). Cost set halfway between the two predicted critical costs. In every case the lattice-minus-well-mixed difference has the predicted sign. Absolute levels in the well-mixed runs do not match the weak-selection threshold because Nδ = 20 is not small; the comparison is therefore about the direction of the spatial effect.

| **Good** | ***c*\* lattice** | ***c*\* well-mixed** | **Producers, lattice** | **Producers, well-mixed** |
|---|---|---|---|---|
| first-producer good *b*=1[*j*>=1] | 0.000 | 0.143 | 0.456 ± 0.005 | 0.485 ± 0.007 |
| mid-threshold good *b*=1[*j*>=4] | 0.274 | 0.143 | 0.534 ± 0.005 | 0.513 ± 0.011 |
| linear *b*=*j*/7 | 0.141 | 0.143 | 0.490 ± 0.005 | 0.497 ± 0.007 |
| concave *b*=(*j*/7)<sup>0.5</sup> | 0.106 | 0.143 | 0.482 ± 0.008 | 0.494 ± 0.014 |

##### Strong selection

I simulated eight goods on the triangular lattice (*N* = 400, range 1) against well-mixed populations, under BD with *δ* = 5 and PC with Fermi intensity 10, mutation 0.001, at four costs (0.4, 0.7, 1.0, 1.3 × 1/*n*). Fig. S3 shows lattice minus well-mixed producer frequency.

**Fig. S3.**
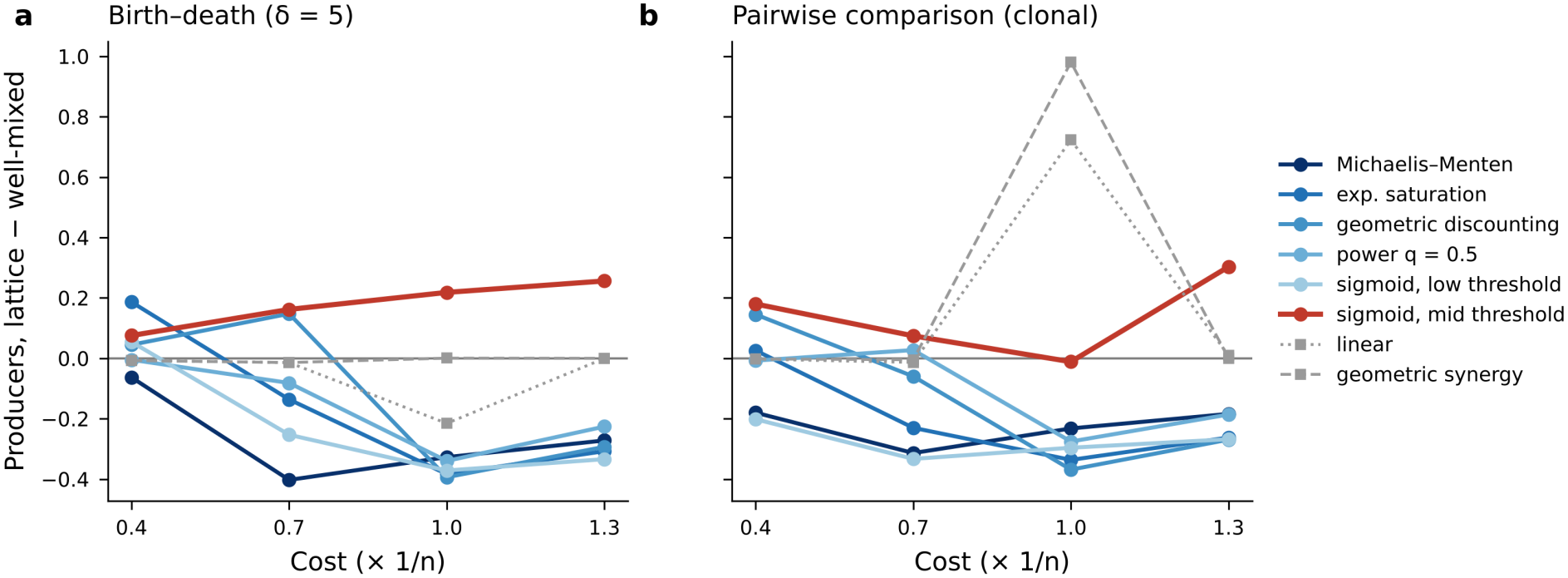
Strong selection. Difference in time-averaged producer frequency between the triangular lattice and a well-mixed population (random groups of 7). Blue: goods predicted to be impaired by space (weak-selection theory). Red: sigmoid with intermediate threshold, predicted to be promoted. Grey: goods predicted to be near-neutral (linear; geometric synergy *w* = 1.4, weak-selection effect −2%). Each point is the mean of 2 runs of 3×10⁷ events (5×10⁶ burn-in), mutation 0.001.

**Table S6.**
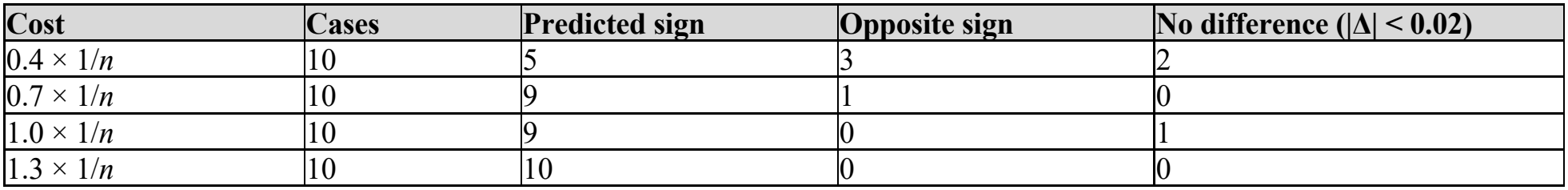
Agreement between the sign predicted at weak selection and the sign observed under strong selection, for the five goods with a clear weak-selection prediction (|predicted change in critical cost| > 0.03, i.e. > 21% of 1/*n*: Michaelis–Menten, exponential saturation, power 0.5, both sigmoids) × two rules.

| **Cost** | **Cases** | **Predicted sign** | **Opposite sign** | **No difference (\|Δ\| < 0.02)** |
|---|---|---|---|---|
| 0.4 × 1/*n* | 10 | 5 | 3 | 2 |
| 0.7 × 1/*n* | 10 | 9 | 1 | 0 |
| 1.0 × 1/*n* | 10 | 9 | 0 | 1 |
| 1.3 × 1/*n* | 10 | 10 | 0 | 0 |

Agreement is 33 of 40 cases overall and 19 of 20 at costs of 1.0/*n* and above. The four opposite-sign cases are at low cost: exponential saturation under BD at 0.4/*n* (+0.19) and sigmoid with low threshold under BD at 0.4/*n* (+0.05), and small differences for exponential saturation under PC at 0.4/*n* (+0.03) and power 0.5 under PC at 0.7/*n* (+0.03). Geometric discounting (weak-selection prediction −0.022, not counted) behaves the same way: slightly better on the lattice at low cost, much worse at higher cost. At low cost both populations are mostly producers; producers then form large clusters whose interior is protected, and the weak-selection argument, which describes rare clusters, does not apply. Near and above the threshold the effect is large: for saturating goods producers essentially disappear on the lattice (≤ 4%) while persisting at 18–45% in the well-mixed population. The sigmoid with intermediate threshold stays at 96–99% producers on the lattice under BD against 70–92% well-mixed. The grey controls are flat except at *c* = 1/*n*. There the linear good does better on the lattice under PC (0.77 against 0.04) and slightly worse under BD (0.12 against 0.33). The PC difference is real: under strong selection the cancellation of assortment and local competition is no longer exact (Section S7.6).

#### S7.3 Range of the results

**Fig. S4.**
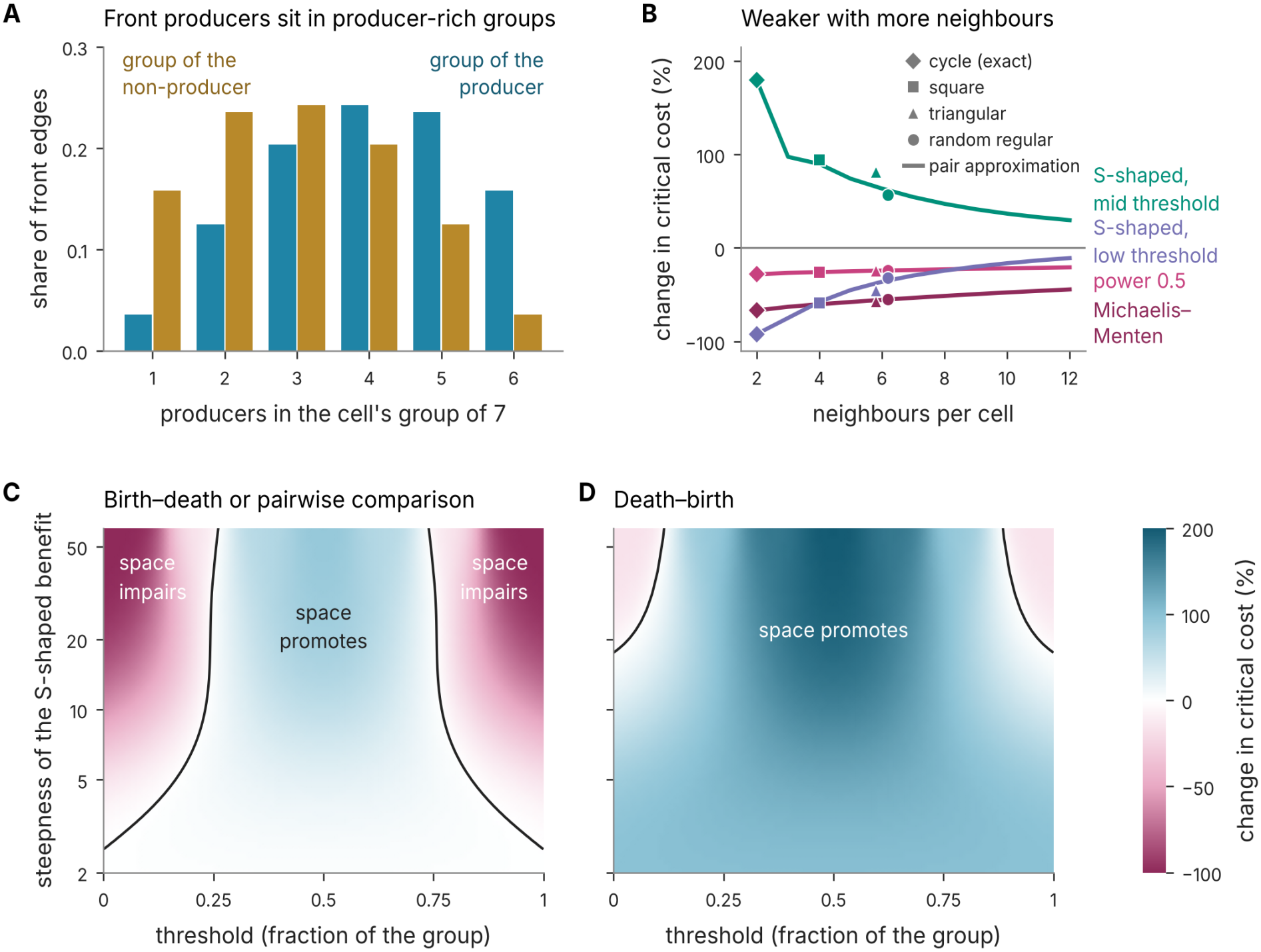
Range of the results. (A) Compositions at the front: share of boundary edges at which the group of the producer end (blue) or of the non-producer end (gold) holds a given number of producers (neutral process, triangular lattice, *N* = 400, range 1). The two distributions are mirror images; the producer’s group is richer in producers, which is assortment measured at the front. (B) Change in critical cost caused by space against the number of neighbours per cell, for four goods. Lines: pair approximation for random regular graphs. Markers: cycle (exact), square and triangular lattices and a random 6-regular graph (Monte Carlo weights, *N* = 400, normalised to total weight 1). The sign is the same at every degree and the size shrinks as cells have more neighbours. (C, D) Change in critical cost for S-shaped (logistic) benefits over all thresholds and steepness values, on the triangular lattice. Black line: no change. Under birth–death or pairwise comparison (C) space impairs goods with low or high thresholds and promotes goods with intermediate thresholds, more strongly the steeper the benefit. Under death–birth (D) a linear bonus is added and only steep goods with extreme thresholds are impaired.

Fig. S4 shows three further points. First, front assortment is visible directly: the producer end of a boundary edge has on average one more producer in its group than the non-producer end, exactly as Taylor’s cancellation requires, and its whole distribution is shifted (Fig. S4A). Second, the classification does not depend on the lattice: the pair approximation and the simulated graphs agree within a few percentage points for saturating goods, and the effect decays slowly with the number of neighbours (Fig. S4B). The effect is therefore largest in epithelia and other tissues where a cell has few neighbours and the good has a short range. Third, for S-shaped goods the boundary between ‘impairs’ and ‘promotes’ lies near thresholds of one quarter and three quarters of the group, almost independently of steepness once the benefit is steep (Fig. S4C).

#### S7.4 Goods that act on survival, and other update rules

Grafen & Archetti 2008 stress that it matters whether a social act changes fecundity or survival. I therefore computed the weights for five update rules, two of them with selection on survival. For each rule I solved the fixation probabilities of a single producer and a single non-producer exactly, over all 4,096 configurations of three 12-cell graphs, and took the derivative with respect to selection strength. This calculation does not use the front identity or the neutral-process code, so it also checks the whole framework.

**Table S7.** Exact weights for five update rules on 12-cell regular graphs (cycle, 3×4 square torus, 3×4 triangular torus), from exact fixation probabilities. ‘Identical’ means equal to the row above to six digits, the accuracy of the numerical derivative.

| **Update rule** | **Selection acts on** | **Total weight: cycle, square, triangular (*N* = 12)** | **Weights on the triangular torus** |
|---|---|---|---|
| Birth–death: parent chosen by fitness, offspring replaces a random neighbour | reproduction | 0.818, 0.636, 0.455 | 0, 0.072, 0.102, 0.106, 0.102, 0.072, 0 |
| Death by fitness, a random neighbour fills the gap | survival | 0.818, 0.636, 0.455 | identical |
| Pairwise comparison (clonal) | replacement | 0.818, 0.636, 0.455 | identical |
| Death–birth: random death, neighbours compete by fitness to fill the gap | reproduction | 1.800, 1.400, 1.000 | 0.080, 0.149, 0.179, 0.183, 0.179, 0.149, 0.080 |
| Random parent, its neighbours compete by fitness to survive | survival | 1.800, 1.400, 1.000 | identical |

The five rules fall into two classes, and the line between them is not survival against reproduction. In the first class (the first three rules) a cell’s fitness is compared with the whole population or with one neighbour; assortment and local competition cancel, the total weight is exactly (*N* − *n*)/(*N* − 1), and the end steps get zero weight. In the second class the neighbours of one cell compete among themselves, to fill a gap or to avoid dying; assortment outweighs competition and the total weight is 2(*N* − *n*)/(*N* − 2) on all three graphs. (For the cycle this is the exact result of Peña et al. 2016.) Both the two classes and the two totals follow from Allen & Nowak 2014, who show for pairwise games on vertex-transitive graphs that birth–death, pairwise comparison and death–birth with selection on death share one condition (the focal cell’s payoff against that of its neighbours), and death–birth and birth–death with selection on death another (its payoff against that of its neighbours’ neighbours). For a linear good shared among the *n* cells in range, their Theorem 18 gives −*c*(*N* − 2) + *B*(2N/*n* − 2) > 0, that is 2*β*(*N* − *n*) > *c*(*N* − 2), whenever the range includes the nearest neighbours. The supplement of Allen, Gore & Nowak 2013 has the same result for a linear diffusible good under death–birth, *b*(*N*(*φ*₀ + *φ*₁) − 2) > *c*(*N* − 2), with *φ*₁ the share received by a neighbour. Débarre, Hauert & Doebeli 2014 give the general statement behind the two classes: an effect on fecundity under birth–death is equivalent to an effect on survival under death–birth, and what matters is which step of the life cycle the effect acts on. So the total 2(*N* − *n*)/(*N* − 2) is proven for the second class on vertex-transitive graphs; it is 1.975 for the triangular lattice with 400 cells and range 1, against 1.977 from my Monte Carlo weights. So a good that improves survival is covered by the same theorem as a good that improves reproduction, provided the pattern of competition is the same. Populations that can grow are not covered.

#### S7.5 Voronoi networks

Cells in a monolayer do not all have six neighbours. I built Voronoi networks from random points in a periodic square (number of neighbours 3 to 12, standard deviation 1.33) and from points made more regular by three Lloyd relaxation steps (4 to 9 neighbours, standard deviation 0.88), with 400 cells and six networks of each kind. The benefit depends on the number of producers among a cell and its neighbours, so group size now varies from cell to cell. The reference is a well-mixed population in which each cell draws the same number of co-players at random.

**Fig. S5.**
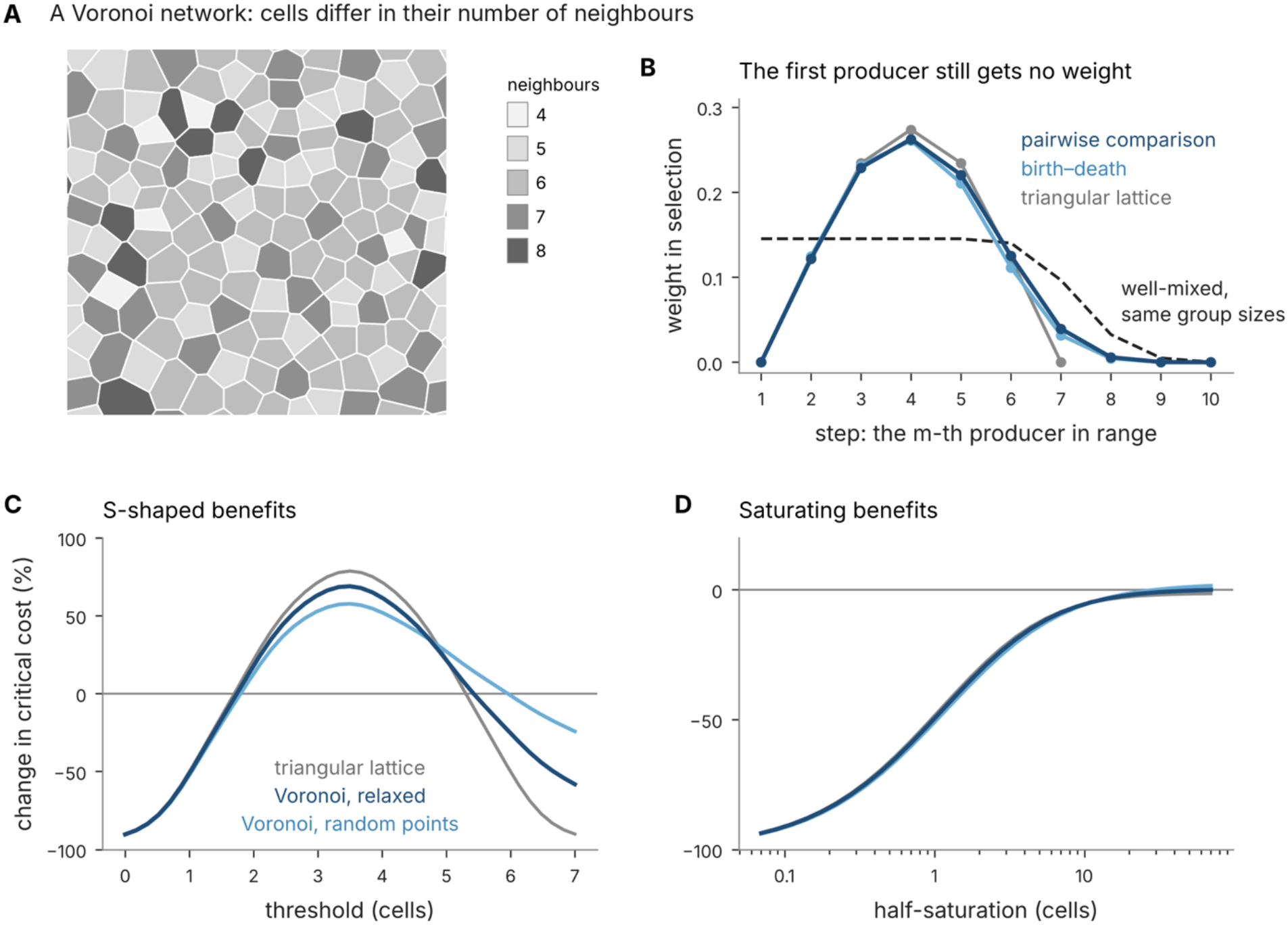
Voronoi networks. (A) Example of a relaxed network; shade shows the number of neighbours. (B) Weight of each step for relaxed networks under pairwise comparison and birth–death, with the triangular lattice for comparison. Dashed: well-mixed population with the same group sizes (flat up to the smallest group size, then falling because few cells have large groups). (C, D) Change in critical cost against that well-mixed reference for S-shaped (steepness 20) and Michaelis–Menten benefits, pairwise comparison; thresholds and half-saturation in cells. Means of six networks of 400 cells; weak selection.

The results match the lattice (Fig. S5). The first producer gets exactly zero weight, as the argument of Section S5 requires on any graph. The weights are bell-shaped. The total weight is close to 1 but not exactly 1: 1.004 (relaxed) and 1.025 (random points) under pairwise comparison, 0.975 and 0.965 under birth–death; so a linear good is nearly neutral, slightly helped under one rule and slightly impaired under the other. Saturating goods are impaired at every parameter value under birth–death and at all but the most nearly linear values under pairwise comparison, with medians of −29 to −32% for Michaelis–Menten (triangular lattice −28%) and −34 to −36% for exponential saturation (lattice −32%). S-shaped goods are impaired below a threshold of about 1.7 cells and above about 5.3 to 6 cells, and promoted in between by up to +56 to +69% (lattice +79%). On random-point networks a high threshold is impaired less, because some cells have many neighbours.

The front identity itself was checked exactly on a 12-cell Voronoi graph with 5 to 7 neighbours per cell: the critical cost computed from exact fixation probabilities and the one computed from the front formula agree to six digits for linear, Michaelis–Menten, sigmoid and first-producer goods, under both pairwise comparison and birth–death. The proofs of Section S6.2 do not extend to irregular graphs as they stand, because the total weight is no longer fixed.

If the benefit depends on the fraction of producers in range instead of their number, the pattern is the same and becomes symmetric in the threshold: S-shaped goods are impaired below a threshold of about 0.25 and above about 0.75, and promoted in between by up to +66 to +73%; Michaelis–Menten goods are impaired at every half-saturation (median −29 to −32%). A linear good is then impaired by 4 to 8%.

#### S7.6 Strong selection: how many producers, not only which type is favoured

The theory says which type is favoured under weak selection. Nonlinear goods, however, often maintain a stable mixture of producers and non-producers in well-mixed populations, so the question for an experiment is how many producers there are. I swept the cost under strong selection (clonal pairwise comparison, Fermi intensity 10, mutation 0.001, 900 cells, three runs per point) on the triangular lattice, on relaxed Voronoi networks and in well-mixed populations.

**Fig. S6.**
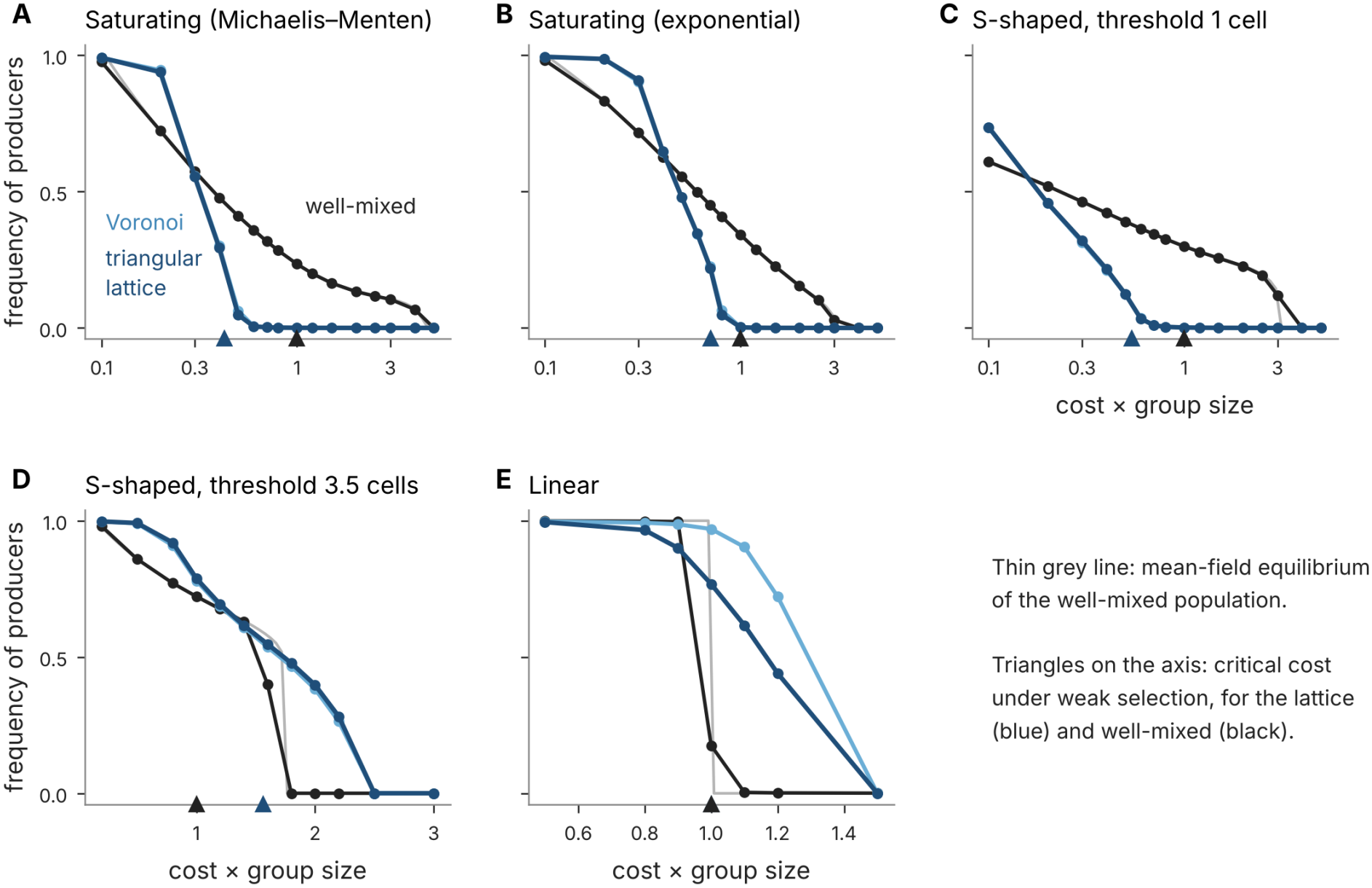
Frequency of producers against cost under strong selection. Dark blue: triangular lattice; light blue: Voronoi network (mostly hidden under the lattice line); black: well-mixed population with groups of 7; thin grey: mean-field equilibrium of the well-mixed process. Triangles on the axis: critical cost under weak selection for the lattice (blue) and the well-mixed population (black). Cost is multiplied by the group size, so that 1 is the well-mixed critical cost of every good shown. Means of three runs of 1.5×10⁷ events (first 4×10⁶ discarded).

**Table S8.** Highest cost on the grid at which producers stay above 1%, in units of 1/(group size); the next grid value is 0.1 to 1 higher (Fig. S6). The weak-selection critical cost of the well-mixed population is 1 for every good.

| **Good** | **Weak-selection critical cost, lattice** | **Producers lost above cost: lattice** | **Voronoi** | **well-mixed** |
|---|---|---|---|---|
| Michaelis–Menten, half-saturation 0.7 cells | 0.42 | 0.5 | 0.5 | 4.0 |
| Exponential saturation | 0.70 | 0.8 | 0.8 | 3.0 |
| S-shaped, threshold 1 cell | 0.54 | 0.7 | 0.6 | 3.0 |
| S-shaped, threshold 3.5 cells | 1.56 | 2.2 | 2.2 | 1.6 |
| Linear | 1.00 | 1.2 | 1.2 | 1.0 |

##### Space removes the coexistence that depends on the end steps

In the well-mixed population the frequency of producers falls gradually as the cost rises: a stable mixture, as the Bernstein gradient predicts. For a saturating good it is held in place mainly by the two end steps. When producers are rare, a producer gains the large first step; when they are common, a non-producer loses only the small last step. In space both end steps have zero weight (Section S5), so both of these stabilising forces are gone, and what happens at the front is set by the interior steps. Coexistence does not disappear altogether: producers and non-producers still coexist in space over a range of costs, narrow for saturating goods and wide for S-shaped goods, as Archetti 2013 and 2014 found.

##### Saturating goods

The middle steps of a saturating good are small. Producers therefore disappear in space at a cost 4 to 8 times lower than in the well-mixed population (Table S8), and the cost at which they disappear is close to the weak-selection critical cost. Below that cost they are more frequent in space than in the well-mixed population (for Michaelis–Menten at cost 0.2: 94% against 72%). This is the low-cost reversal noted in Section S7.2, and it has the same cause. ‘Space impairs cooperation’ therefore means that space narrows the range of costs at which producers of a saturating good can persist; at the lowest costs they can do better than in a well-mixed population.

##### S-shaped goods with a middle threshold

Producers persist in space up to a cost of 2.2, against 1.6 in the well-mixed population, and are at least as frequent at almost every cost.

##### Linear goods, and a limit of the calibration

Under strong selection the linear good is not neutral: producers persist up to a cost of 1.2 in space, against 1.0 in the well-mixed population. The cancellation of assortment and local competition is a weak-selection result. At this selection strength space helps the linear good and still removes the producers of saturating goods over most of their range, so the curvature effect is not produced by the departure from neutrality; but the size of the effects under strong selection should not be read off the weak-selection formulas.

**Voronoi networks** give the same curves as the lattice for all four nonlinear goods, and help the linear good somewhat more.

##### Other update rules and selection strengths

I repeated the sweep for three goods under seven settings: pairwise comparison with the Fermi function at four intensities, proportional imitation (a cell is replaced by a fitter neighbour with probability proportional to the payoff difference, the rule of Archetti 2013 and 2014), and birth–death at two selection strengths (Fig. S7, Table S9).

**Fig. S7.**
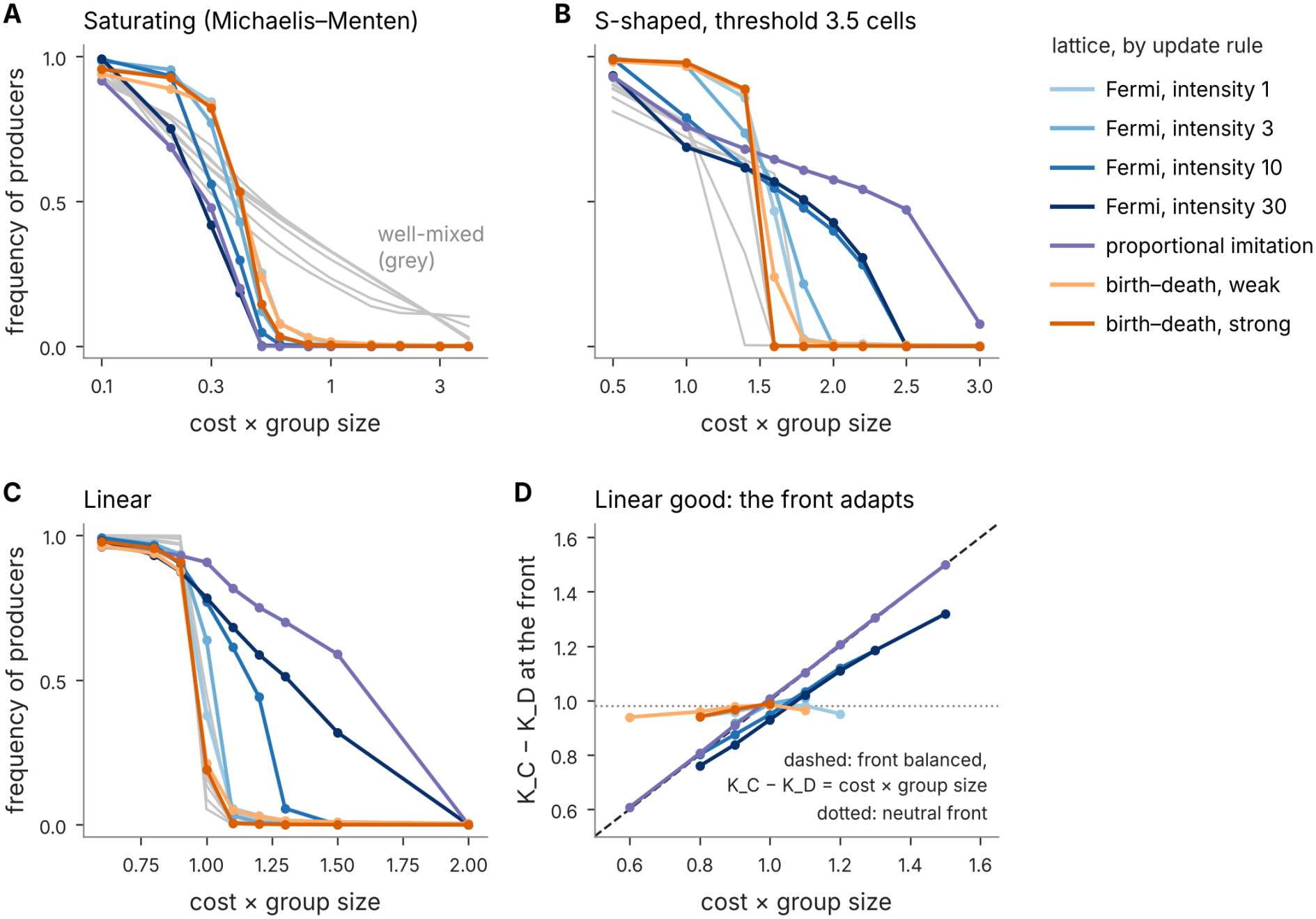
Other update rules and selection strengths. (A–C) Frequency of producers against cost on the triangular lattice (colours) and in well-mixed populations (grey), for seven settings. (D) Mean difference in the number of producers in range between the producer end and the non-producer end of front edges, for the linear good, in runs where both types are present. 900 cells, mutation 0.001, means of two runs.

**Table S9.** Highest cost on the grid (in units of 1/group size) at which producers stay above 10%, on the lattice and in the well-mixed population. A 10% criterion is used here because weak selection leaves low-frequency tails.

| **Update rule** | **Saturating: lattice / well-mixed** | **S-shaped, middle threshold: lattice / well-mixed** | **Linear: lattice / well-mixed** |
|---|---|---|---|
| Fermi, intensity 1 | 0.5 / 2.0 | 1.6 / 1.4 | 1.0 / 1.0 |
| Fermi, intensity 3 | 0.5 / 2.0 | 1.8 / 1.4 | 1.0 / 1.0 |
| Fermi, intensity 10 | 0.4 / 3.0 | 2.2 / 1.4 | 1.2 / 0.9 |
| Fermi, intensity 30 | 0.4 / 4.0 | 2.2 / 1.6 | 1.5 / 0.9 |
| Proportional imitation | 0.4 / 2.0 | 2.5 / 1.4 | 1.5 / 1.0 |
| Birth–death, fitness 1 + payoff | 0.5 / 2.0 | 1.6 / 1.0 | 1.0 / 1.0 |
| Birth–death, fitness 1 + 5 × payoff | 0.5 / 2.0 | 1.4 / 1.4 | 1.0 / 1.0 |

The saturating good behaves the same way under all seven settings: producers fall below 10% at a cost of 0.4 to 0.5 on the lattice, against 2 to 4 in the well-mixed population. The S-shaped good persists to a higher cost on the lattice under six settings and to the same cost under strong birth–death, where it is nonetheless more frequent (89% against 64% at a cost of 1.4). The linear good is neutral under the four weaker settings and helped by space under the three strong pairwise rules. At costs of 0.1 and 0.2 producers of the saturating good are more frequent on the lattice than in the well-mixed population under six settings; under proportional imitation they are less frequent at every cost. Section S7.9 explains both.

##### Why strong selection helps the linear good: the front adapts

Two explanations were possible. The first is the non-linearity of the Fermi function. Applying it to the composition of neutral fronts moves the critical cost of the linear good by only +5 to +7%, far less than observed (+20 to +50%). The second is that selection changes the fronts themselves. This is what happens (Fig. S7D). Under weak selection, and under birth–death, a producer at the front has on average 0.94 to 0.99 more producers in range than its non-producer neighbour, the neutral value. Under strong pairwise selection, front edges at which the producer is at a disadvantage are removed quickly, and the fronts that remain are those where the producer’s group is richer. Under proportional imitation the mean difference settles almost exactly at cost × group size (1.01, 1.10, 1.21, 1.31 and 1.50 at costs of 1.0, 1.1, 1.2, 1.3 and 1.5): the front arranges itself so that the two types have equal payoffs. On the triangular lattice the difference cannot exceed 3 (a straight front); on a finer grid producers are lost between costs of 1.8 and 2.0. This effect is of second order in selection strength, which is why it is absent from the weak-selection theory. A saturating good cannot use it: the payoff gained from a richer group is small once the benefit has levelled off. Section S7.9 shows that the balance is an exact identity, and what it implies for each kind of good.

#### S7.7 A good that decays with distance

So far every producer in range contributed equally. With a diffusion gradient a cell receives less from a distant producer. I used the gradient function of Archetti 2014, on the triangular lattice, in five shapes (Fig. S8A): a fixed range of 3 cells, and sigmoid, linear, convex and steep convex gradients reaching 4 cells. The benefit is a function of the amount received, as a fraction of its maximum. The front identity holds for any payoff, so the critical cost follows from the amounts received at the two ends of front edges in the neutral process; the well-mixed reference was computed exactly.

**Fig. S8.**
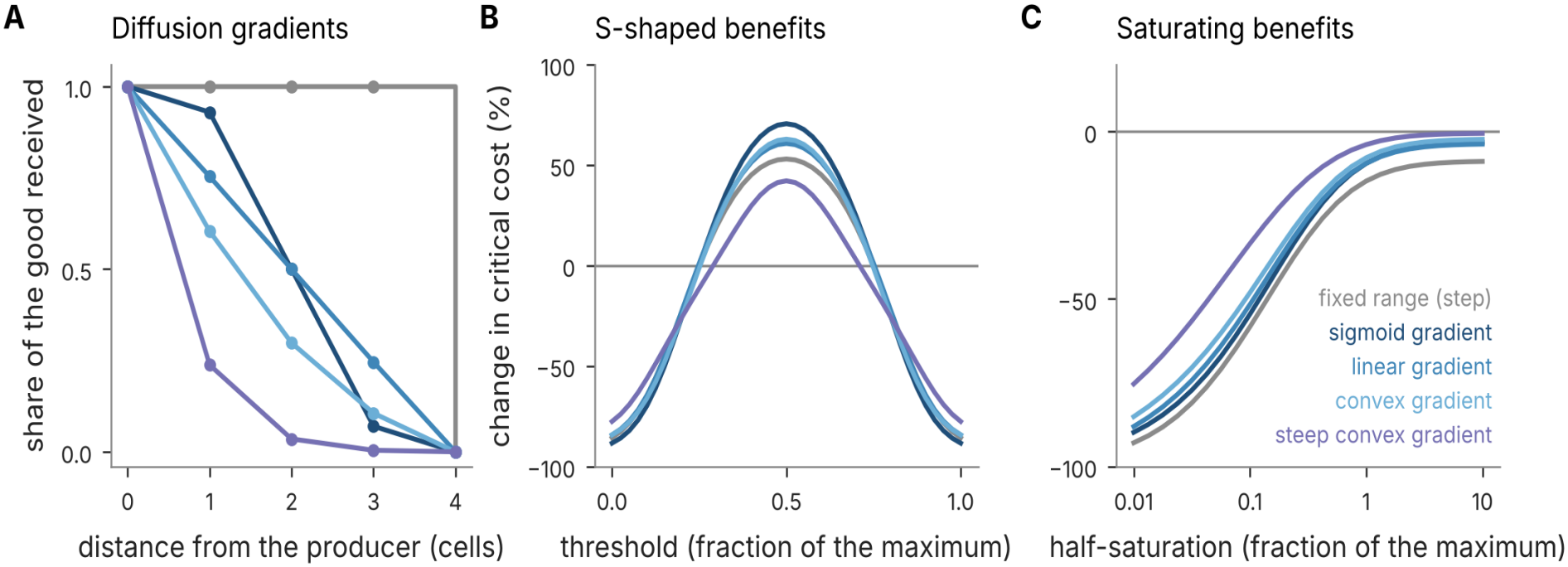
A good that decays with distance. (A) Share of a producer’s good received at each distance, for five gradients. (B, C) Change in critical cost caused by space for S-shaped (steepness 20) and Michaelis–Menten benefits, as in Fig. S2. Triangular lattice, 400 cells, weak selection.

The gradient makes little difference, as Archetti 2014 found for the dynamics. S-shaped goods are impaired below a threshold of about 0.25 and above about 0.75 under every gradient, and promoted in between, by +53% for the fixed range +61 to +71% for the sigmoid, linear and convex gradients, and +42% for the steep convex one. Saturating goods are impaired at every half-saturation under every gradient. A gradient weakens the impairment somewhat, and more so the steeper it is (at a half-saturation of 0.13: −51% for the fixed range, −42 to −48% for the three moderate gradients, −28% for the steep convex one). The reason is that a producer receives all of its own product while its neighbours receive only a share (0.93, 0.75, 0.60 and 0.24 at one cell’s distance for the four gradients), so part of the good is private and the first step no longer has zero weight. With a gradient a linear good stays close to neutral (critical cost 0.5 to 4% below the well-mixed value).

#### S7.8 How cells replace one another: empty sites and vacated sites

All the results above are for a population in which one cell replaces a living neighbour. I also simulated a population with empty sites: cells die at a constant rate, and a cell reproduces, in proportion to its fitness, into a neighbouring site only if that site is empty. In the well-mixed version the offspring goes to a random site if it is empty. With a death probability of 0.1 per event, between about half and 90% of the sites are occupied, depending on the good and the cost.

**Fig. S9.**
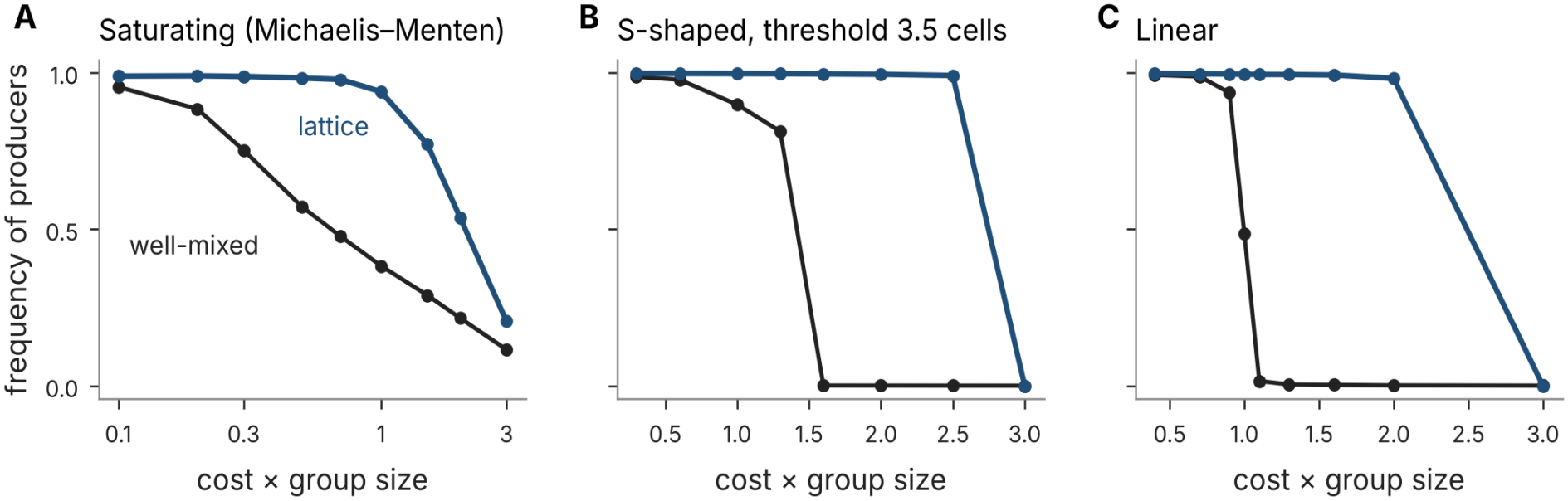
A population that can grow into empty sites. Frequency of producers against cost on the triangular lattice and in a well-mixed population. 900 sites; death probability 0.1 per event; fitness 1 + 2 × payoff; mutation 0.001; means of two runs.

Here space helps every good (Fig. S9). The linear good persists up to a cost of 2 on the lattice against 1 in the well-mixed population, the S-shaped good up to 2.5 against 1.3, and producers of the saturating good are more frequent on the lattice at every cost (94% against 38% at a cost of 1). This is expected. When a site becomes empty, the neighbours of that site compete to fill it, which is the second class of Section S7.4 (death–birth), where assortment outweighs local competition. In addition, producers raise the local density of cells.

##### Does this change when empty sites are rare? No

I lowered the death probability to 0.05 and to 0.02, so that 68 to 94% and 88 to 98% of the sites are occupied. I also simulated death–birth updating with every site occupied: a random cell dies and its neighbours compete for the site in proportion to their fitness. The curves are nearly the same (Fig. 3 of the main text, Table S10). With a death probability of 0.02 the linear good falls to 50% producers at a cost of 2.1 on the lattice, against 1.1 in the well-mixed population; under death–birth it does so at 2.0. The result does not return to that of Sections S7.1–S7.6 as the population fills up. A population with any empty sites belongs to the second class, because a cell can divide only where a site is free, and the cells next to a free site compete for it.

**Table S10.**
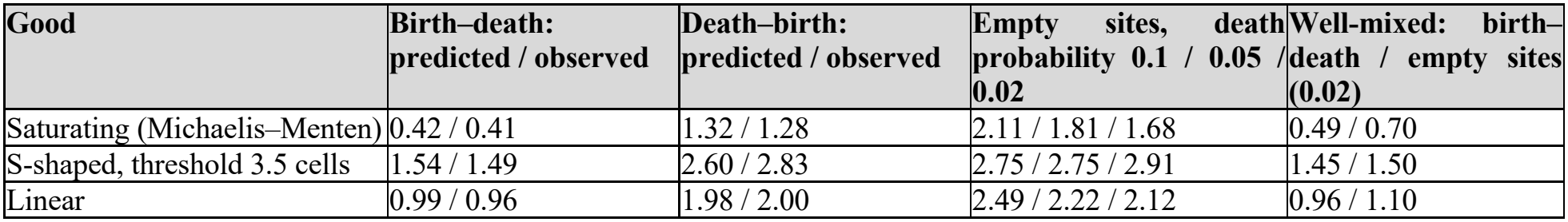
Cost (in units of 1/group size) at which producers fall to 50%, by linear interpolation on the cost grid. ‘Predicted’ is the weak-selection critical cost of the triangular lattice for that rule. Fitness 1 + 5 × payoff under birth–death and death–birth, 1 + 2 × payoff with empty sites.

| **Good** | **Birth–death: predicted / observed** | **Death–birth: predicted / observed** | **Empty sites, death probability 0.1 / 0.05 / 0.02** | **Well-mixed: birth–death / empty sites (0.02)** |
|---|---|---|---|---|
| Saturating (Michaelis–Menten) | 0.42 / 0.41 | 1.32 / 1.28 | 2.11 / 1.81 / 1.68 | 0.49 / 0.70 |
| S-shaped, threshold 3.5 cells | 1.54 / 1.49 | 2.60 / 2.83 | 2.75 / 2.75 / 2.91 | 1.45 / 1.50 |
| Linear | 0.99 / 0.96 | 1.98 / 2.00 | 2.49 / 2.22 / 2.12 | 0.96 / 1.10 |

##### The weak-selection critical costs predict these curves

Under birth–death the cost at which producers fall to 50% is 3 to 4% below the weak-selection critical cost for all three goods. Under death–birth it is within 4% for the saturating and linear goods and 9% above it for the S-shaped good. (For the well-mixed population the 50% point of a nonlinear good is not the weak-selection critical cost, which is 1 for every good here, because there the two types coexist over a wide range of costs.)

##### The curvature term is the same in both classes

In the decomposition of Section S6, death–birth changes the demographic term: the total weight is 1.98 against 0.99, which adds about one mean step to the critical cost of every good. The curvature term hardly changes: −0.57 under birth–death and −0.66 under death–birth for the saturating good, +0.56 and +0.62 for the S-shaped good, in units of the mean step. So where neighbours compete for vacated sites space helps every good, in the order that the theorem gives: the S-shaped good most (critical cost × 2.6), the linear good next (× 2.0), the saturating good least (× 1.3). Producers of the saturating good also still lose the top of their cost range. At costs of 3 and 4 they are rarer on the lattice than in the well-mixed population, under death–birth (1.0% and 0.2% against 9% and 2.5%) and with empty sites (3.6% and 0.5% against 9.4% and 2.5% at a death probability of 0.02). The reason is the same as before: on the triangular lattice the first step is under-weighted under death–birth as well (0.118 against 1/7).

##### Under death–birth the sign of the curvature term is a theorem

The death–birth weights are symmetric, and on the square and triangular lattices they are less spread out than uniform (Theorem D, Section S6.2). So the decomposition above is exact in its structure: the demographic term is [2(*N* − *n*)/(*N* − 2)] × the mean step for every good, and what is left has the sign given by the curvature of the steps.

##### This sets the boundary of the main result

Space impairs saturating goods outright where one cell replaces a living neighbour: a dividing cell displaces a neighbour, or one cell outcompetes an adjacent one. Where cells divide only into sites freed by cell death, space helps, and helps saturating goods least. Being at carrying capacity is not enough: with 2% of the sites empty the second case already applies. For an experiment, the mode of cell replacement in the monolayer has to be known. Comparing confluent with sub-confluent cultures would not separate the two cases if cells in the confluent culture divide only when a neighbour dies. My reading is that extrusion of living cells by crowding, and cell competition, correspond to the first case, and division that compensates for cell death to the second; the cell-biology literature is reviewed in Section S7.14.

#### S7.9 Strong selection: the front balances the cost

Section S7.6 found that under proportional imitation the front of a linear good arranges itself so that the two types have equal payoffs. This is an exact property of the update rule, and it extends the criterion of this paper beyond weak selection.

##### Front balance

Under proportional imitation a random cell *x* compares its payoff with that of a random neighbour *y*, and takes y’s type with probability (π*_y_* − π*_x_*)/*M* if π*_y_* > π*_x_*, where *M* is the largest possible difference. The number of producers changes only when *x* and *y* are the two ends of a front edge. For one such edge, the non-producer becomes a producer with a probability proportional to the positive part of π_C_ − π_D_, and the producer becomes a non-producer with a probability proportional to the positive part of π_D_ − π_C_. The difference between the two is π_C_ − π_D_ itself. Hence, on a regular graph, in every configuration and at any selection strength,

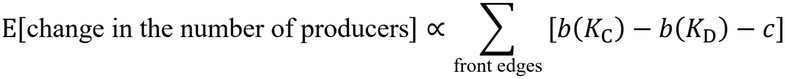

This is the sum that the weak-selection theory evaluates on neutral fronts (Section S4); here it is exact. The same holds for birth–death with fitness 1 + *δ* × payoff, where the rate at which a cell replaces a neighbour is linear in its payoff (the constant of proportionality then contains the total fitness, which varies little). For the Fermi rule the term for each edge is tanh[*δ*(π_C_ − π_D_)/2], which has the same sign. Three consequences follow.

- **Where the two types coexist, the criterion holds as an equality.** In a stationary state the expected change is zero, so the mean of *b*(K_C_) − *b*(K_D_) over front edges equals the cost: Σ *ω*\*(*m*)Δ*b*(*m*) = *c*, where *ω*\*(*m*) is defined as *ω*(*m*) in Section S4 but on the fronts that selection leaves. Under weak selection *ω*\* is the neutral *ω*, and the criterion says which type wins. Under strong selection the fronts change until the equality holds, and the two types coexist. For a linear good the equality reads: K_C_ − K_D_ = *c* × *n* on average, the relation found in Section S7.6.
- **The first and the last producer never count, at any selection strength.** At a front edge the non-producer has at least one producer in range (its neighbour), and the producer has at most *n* − 1 (its neighbour is not one). So *ω(1) = ω*(*n*) = 0 in every configuration, not only on neutral fronts.
- **A bound on the cost.** On a front edge, K_C_ − K_D_ cannot exceed the number *e* of cells that are in range of one end but not of the other (3 on the triangular lattice with range 1). If the cost exceeds the largest value of *b*(*K* + *j*) − *b*(*K*) with 1 ≤ *K*, *K* + *j* ≤ *n* − 1 and *j* ≤ *e*, the producer is at a disadvantage on every front edge of every configuration, and producers are lost from any starting point, under proportional imitation, the Fermi rule and birth–death alike. In a well-mixed population the corresponding bound is the largest single step, the first and the last included.

##### Simulations

I recorded all front edges during runs under proportional imitation and under the Fermi rule (Fig. 4 of the main text). Under proportional imitation the mean benefit gap at the front is within 1% of the cost in all 26 runs with 10 to 90% producers: for example 0.0286 against 0.0286 (saturating, cost 0.2), 0.2577 against 0.2571 (S-shaped, cost 1.8) and 0.2146 against 0.2143 (linear, cost 1.5) (Fig. 4D of the main text). Where producers are above 90% the gap exceeds the cost by 1 to 3%, as expected: non-producers then arise mainly by mutation and are removed by selection. Under the Fermi rule the mean of the tanh term is close to zero and the gap is within about 8% of the cost. The weights of the first and last steps are exactly zero in every run.

##### How the front changes

As the cost of a linear good rises, the front sharpens: the weights grow in the middle, and their total, the mean of K_C_ − K_D_, rises from the neutral value of 0.99 to 1.8 (Fig. 4E of the main text). Producers and non-producers form compact domains with straight boundaries (Fig. 4C of the main text). Producers are lost when the cost would need a total above about 1.9: between costs of 1.8 and 2.0 for the linear good, and between 3.0 and 3.2 for the S-shaped good, whose front then has a total of 1.8. A saturating good cannot gain in this way, because its interior steps are small. Its front moves instead to compositions with fewer producers as the cost rises, where the steps are larger (Fig. 4F of the main text); the two types become finely interspersed (Fig. 4A of the main text); and producers are lost between costs of 0.42 and 0.44, when the weight of the second step has reached 0.23, against 0.12 on a neutral front.

**Table S11.** Cost (in units of 1/group size) above which producers cannot persist under strong selection: the bound, and the interval of the cost grid in which producers were lost under proportional imitation (900 cells; lattice: two runs per cost on a fine grid).

| **Good** | **Well-mixed: bound** | **Well-mixed: producers lost** | **Lattice: bound** | **Lattice: producers lost** |
|---|---|---|---|---|
| Saturating (Michaelis–Menten) | 4.5 | above 4.0 (2.7% left at 4.0) | 2.0 | 0.42 to 0.44 |
| S-shaped, threshold 3.5 cells | 2.4 | 1.4 to 1.6 | 5.6 | 3.0 to 3.2 |
| Linear | 1.0 | 1.0 to 1.1 | 3.0 | 1.8 to 2.0 |

The bounds are loose, by a factor of 1.6 to 5 on the lattice, because a front cannot consist only of its most favourable edges. But they order the goods as the curvature theorem does, and for the same reason. In a well-mixed population a producer can persist as long as one step exceeds the cost, and for a saturating good that step is the first. In space the first step is excluded, and several interior steps can be combined. That is a loss for saturating goods, whose interior steps are small, and a gain for S-shaped and linear goods.

##### When does the front adapt?

The identity also holds under birth–death, yet there the front keeps its neutral composition (Section S7.6) and the thresholds are the weak-selection ones (Table S10). The difference is turnover. Under birth–death, and under the Fermi rule at low intensity, neutral replacements across the front are frequent and keep randomising it; selection only biases them. Under proportional imitation there is no neutral turnover: an edge changes only if the payoffs differ. The front adapts when selection on a single edge is strong compared with neutral turnover. For the Fermi rule this means that intensity × payoff difference is of order 1 or more. For the linear good one more producer in range is worth 1/7, which gives 0.14 and 0.43 at intensities 1 and 3, where the front is neutral, and 1.4 and 4.3 at intensities 10 and 30, where it adapts.

##### The low-cost reversal

At costs of 0.1 and 0.2, producers of the saturating good are more frequent on the lattice than in the well-mixed population under six of the seven settings of Section S7.6. At these costs the payoff differences at the front are a few hundredths, selection on each edge is weak compared with turnover, and the front is neutral. The weak-selection criterion then decides: the cost is below the spatial critical cost (0.42), producers are favoured on average over all the fronts that arise, and they approach fixation, held back only by mutation. The well-mixed population sits instead at an interior equilibrium (69 to 80% producers at a cost of 0.2), because non-producers gain when producers are common: the last step is smaller than the cost. Under proportional imitation the front adapts at any cost, the two types coexist on the lattice as well, and producers are less frequent there than in the well-mixed population at every cost (69% against 74% at a cost of 0.2). The reversal is a property of update rules with neutral turnover, not of space as such.

**What is still missing** is a theory that predicts *ω*\* from the benefit function and the update rule, and with it the cost at which producers are lost when the front adapts. The identity and the bound constrain the answer but do not give it. Section S7.12 reduces the question to the motion of a planar front.

#### S7.10 Population size and starting frequency

The sweeps of Section S7.6 used 900 cells and equal starting frequencies. I repeated the Fermi sweep (intensity 10) for three goods with 400 and with 2,500 cells, and with 10% and 90% producers at the start, with the same number of updates per cell and three runs each (Table S12).

**Table S12.**
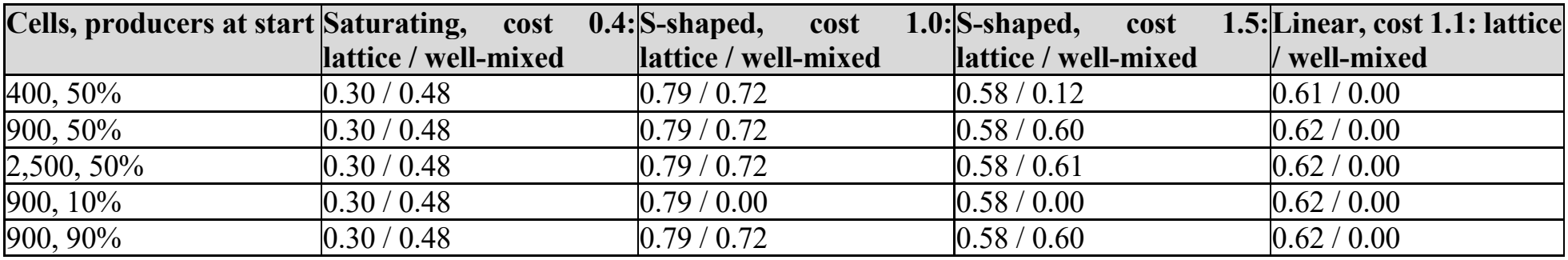
Frequency of producers for three population sizes and three starting frequencies; pairwise comparison with Fermi intensity 10, mutation 0.001, means of three runs. All 12 combinations of good and cost are in size_and_start_sweep.csv.

On the lattice the frequency of producers is the same for every size and every start. Over the 12 combinations of good and cost it differs from the reference (900 cells, equal start) by at most 0.03, with one exception: the S-shaped good near the top of its range (cost 2.0) from a start at 10%, where the three runs gave 18, 26 and 40% against 40%; these runs may not have reached their stationary state. Just above the weak-selection threshold of the linear good (cost 1.3) a few per cent of producers remain, more in larger populations (2%, 4% and 7% with 400, 900 and 2,500 cells).

The well-mixed population is more sensitive. From a start at 10% the S-shaped good is lost at every cost, although from 50% it settles at 72% (cost 1.0) and 60% (cost 1.5): the well-mixed dynamics are bistable, because a rare producer gains only the small first steps. On the lattice the same start reaches the same frequencies as a start at 50%. A likely reason is that producers that happen to start close together form fronts, and at a front the middle steps count whatever the overall frequency. With 400 cells the well-mixed population also loses the S-shaped good at a cost of 1.5 (12% on average over three runs, against 60%). Archetti 2013 described the corresponding effects on the lattice with a longer range: producers are lost when they start below a threshold (about 25% at range 3), and local fluctuations can let a cluster of producers invade.

#### S7.11 Beyond weak selection: what is exact

Exact results for games on graphs are almost all weak-selection results, and for a reason: computing the fixation probability under frequency-dependent selection on a graph is PSPACE-complete, so no simple general formula is to be expected (Ibsen-Jensen, Chatterjee & Nowak 2015). Exact results at any selection strength exist for special structures, the cycle above all (Altrock, Traulsen & Nowak 2017 for fixation times in pairwise games). This section collects what the present model allows beyond weak selection. None of it solves the general problem.

##### An exact formula for the fixation probability

Because the expected change in the number of producers is exactly linear in the front sum (Section S7.9), summing it over the whole trajectory gives the fixation probability of a single producer. Under birth–death with fitness 1 + *δ* × payoff on a regular graph of degree *k*,

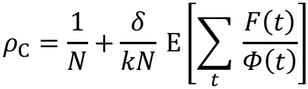

where *F*(*t*) is the sum of π_C_ − π_D_ over front edges at time *t*, Φ(*t*) is the total fitness, and the expectation is over the process with selection. Under proportional imitation the expected number of producers after any number *T* of updates is 1 + E[Σ over *t* < *T* of *F*(*t*)]/(NkM). Both were checked against exact solutions over all 4,096 configurations of the 12-cell triangular torus, at strong selection, to 12 digits. The formula is exact, but it moves the difficulty into the front statistics of the process with selection; weak-selection theory replaces them by the neutral ones.

##### The cycle: the weak-selection weights are exact at every selection strength

On a cycle a single mutant’s clone remains an interval, so the process is a chain on the size of the clone. Under pairwise comparison with the Fermi function, or birth–death with exponential fitness, the ratio of the probabilities of gaining and losing a cell is exp[*δ*(π_C_ − π_D_)] at the boundary, and the product over all sizes gives, for range *D* and groups of *n* = 2D + 1,

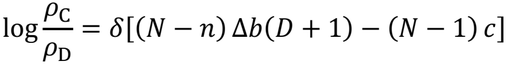

for every *δ*. Only the middle step Δ*b*(*D* + 1) appears: the weights of Section S6 for the cycle (all weight on the middle step, total (*N* − *n*)/(*N* − 1)) are exact at any selection strength. The same holds for the well-mixed population with these rules, with the mean step in place of the middle step. So on the cycle the comparison between space and a well-mixed population does not depend on selection strength at all. For every good with convex steps the middle step is at most the mean step, so the critical cost is lower on the cycle than in the well-mixed population at every selection strength; for concave steps it is higher. The closed form was checked against exact solutions over all configurations for ranges 1, 2 and 3 at *δ* = 0.5 and 6 (agreement to 10 digits). The product form for exponential fitness is a known device (Traulsen, Shoresh & Nowak 2008; van Veelen & Nowak 2012 use it for overlapping games on the cycle); the statement for one game per cell and any benefit function follows from it directly.

##### Twelve cells in two dimensions, exactly

On the 12-cell triangular torus I computed, from exact fixation probabilities, the cost at which ρ_C_ = ρ_D_ at several selection strengths, and the same for a well-mixed population of 12 cells with groups of 7 (Table S13).

**Table S13.** Cost (in units of 1/group size) at which a single producer and a single non-producer are equally likely to take over, from exact fixation probabilities on the 12-cell triangular torus (range 1) and in a well-mixed population of 12 cells with groups of 7. For the Fermi rule the well-mixed value, (*N* − *n*)/(*N* − 1) = 5/11, does not depend on intensity.

| **Rule and strength** | **Saturating: lattice / well-mixed (ratio)** | **S-shaped, threshold 3.5: lattice / well-mixed (ratio)** | **Linear: lattice / well-mixed (ratio)** |
|---|---|---|---|
| Fermi, intensity 0.01 | 0.203 / 0.455 (0.45) | 0.661 / 0.455 (1.45) | 0.4545 / 0.4545 (1.00) |
| Fermi, intensity 3 | 0.193 / 0.455 (0.43) | 0.649 / 0.455 (1.43) | 0.456 / 0.455 (1.00) |
| Fermi, intensity 10 | 0.171 / 0.455 (0.38) | 0.559 / 0.455 (1.23) | 0.462 / 0.455 (1.02) |
| Fermi, intensity 30 | 0.133 / 0.455 (0.29) | 0.353 / 0.455 (0.78) | 0.435 / 0.455 (0.96) |
| Birth–death, fitness 1 + 3 × payoff | 0.204 / 0.549 (0.37) | 0.570 / 0.407 (1.40) | 0.432 / 0.455 (0.95) |
| Birth–death, fitness 1 + 10 × payoff | 0.203 / 0.584 (0.35) | 0.416 / 0.328 (1.27) | 0.401 / 0.455 (0.88) |

The saturating good is impaired at every selection strength, and more so as selection gets stronger: its critical cost falls from 45% of the well-mixed value under weak selection to 29–38% under strong selection. The linear good is neutral under weak selection, exactly as the calibration requires, and stays within 2% up to intensity 10; under stronger selection and under birth–death with linear fitness it is impaired by 4 to 12%. The S-shaped good is promoted by 23 to 45% up to intensity 10 and under birth–death, but at intensity 30 it does worse than in the well-mixed population. The reason is the criterion: under very strong selection a single producer of an S-shaped good almost never survives its first steps, in any structure, and with 12 cells this barrier dominates the comparison. The simulations of Sections S7.6–S7.10 start from mixed populations of 400 to 2,500 cells and ask about persistence, and there the S-shaped good does better in space at every strength I tried. So the direction of the effect for saturating goods does not depend on selection strength; for S-shaped goods under very strong selection it depends on whether one asks about invasion by a single mutant or about persistence.

##### Sixteen, twenty and twenty-five cells

Is the pattern of Table S13 a property of 12 cells? I repeated the computation on tori of 4 × 4, 4 × 5 and 5 × 5 cells. The chain is invariant under the symmetries of the torus, so configurations can be merged into orbits (115,904 orbits for the 33.5 million configurations of 25 cells), and because every transition changes the number of producers by one, the linear system can be solved by a Krylov method with block Gauss–Seidel preconditioning (Table S14).

**Table S14.** Critical cost on the triangular torus divided by the critical cost in a well-mixed population of the same size (groups of 7), from exact fixation probabilities under the Fermi rule at four intensities. A ratio below 1 means that space impairs the good. Values in exact_strong_selection_by_size.csv.

| **Cells** | **Saturating: 0.01 / 3 / 10 / 30** | **S-shaped, threshold 3.5: 0.01 / 3 / 10 / 30** | **Linear: 0.01 / 3 / 10 / 30** |
|---|---|---|---|
| 12 | 0.45 / 0.43 / 0.38 / 0.29 | 1.45 / 1.43 / 1.23 / 0.78 | 1.00 / 1.00 / 1.02 / 0.96 |
| 16 | 0.44 / 0.42 / 0.37 / 0.29 | 1.47 / 1.45 / 1.23 / 0.78 | 1.00 / 1.01 / 1.03 / 0.98 |
| 20 | 0.44 / 0.42 / 0.36 / 0.28 | 1.48 / 1.47 / 1.22 / 0.77 | 1.00 / 1.01 / 1.03 / 0.99 |
| 25 | 0.44 / 0.41 / 0.36 / 0.28 | 1.50 / 1.48 / 1.22 / 0.78 | 1.00 / 1.01 / 1.04 / 1.00 |

The ratios hardly depend on the number of cells. For the saturating good at intensity 10 they are 0.38, 0.37, 0.36, 0.36 for 12, 16, 20, 25 cells; for the S-shaped good at intensity 30 they are 0.78, 0.78, 0.77, 0.78; the linear good stays within 4% of the well-mixed value throughout. So the reversal for the S-shaped good at intensity 30 is not an effect of having only 12 cells. It belongs to the criterion: a single producer of an S-shaped good almost never survives its first steps under very strong selection, in a population of any size.

##### Large populations at intensity 30

I also ran the simulations of Section S7.10 at Fermi intensity 30 (900 cells, mutation 0.001, two runs per cost). The S-shaped good persists on the lattice up to a cost of 2.2 (30% producers) and is lost at 2.6; in the well-mixed population it is lost between 1.4 and 1.8 from an equal start, and at every cost from a start at 10%. So in a large population with recurrent mutation the S-shaped good still has the wider cost range in space at this strength, while a single mutant in a small population does worse in space. The two criteria answer different questions. The saturating good is impaired at intensity 30 under both: on the lattice it falls to 18% at a cost of 0.4 and is lost at 0.6, where the well-mixed population still has 43% and 32% producers (fermi30_lattice_sweep.csv).

##### Rigorous bounds at finite selection strength: not yet

The linear-programming method of Theorem C does not need weak selection in principle, because the balance equations stay linear in the pattern measure for any update rule. In practice two things stop it on the triangular lattice. The pair functions are no longer known exactly, and they carried most of the information in Theorem C. And the rate at which a cell changes depends on the payoffs of two cells, so the balance equations for the pattern around a cell involve the cells up to three steps away: 37 cells, 2³⁶ patterns. With the 19-cell window only one balance equation survives, the one for the frequency of producers, which is the front identity again. On the cycle the method is not needed, because the process can be solved.

#### S7.12 A planar front in a strip

To see what a front does when it is free to adapt, I simulated the simplest geometry: a strip of the triangular lattice, 32 cells wide and periodic across, with producers on the left half and non-producers on the right, no mutation, and the update rules of Section S7.9. The strip is long enough that the two ends play no role, and the window follows the front. I used two orientations of the starting front, along a lattice row and across the rows.

##### The front becomes a mixed zone with two edges

Except at high cost the interface does not stay sharp. Producers move into the non-producers’ side and non-producers into the producers’ side, and a zone that contains both types widens at a constant rate. I tracked its two edges: the rightmost producer and the leftmost non-producer of each line of cells, averaged over the lines (Fig. S10). Three regimes appear, most clearly for the linear good under proportional imitation (Fig. S10B). Below a cost of about 1.05 the two edges move together into the non-producers’ side: a sharp front of producers advances and producers take over. Between 1.1 and 1.9 the producers’ edge advances and the non-producers’ edge moves the other way: the mixed zone grows in both directions, which is the coexistence seen in two dimensions. Above 2.0 the two edges move together into the producers’ side, and producers are lost.

**Fig. S10.**
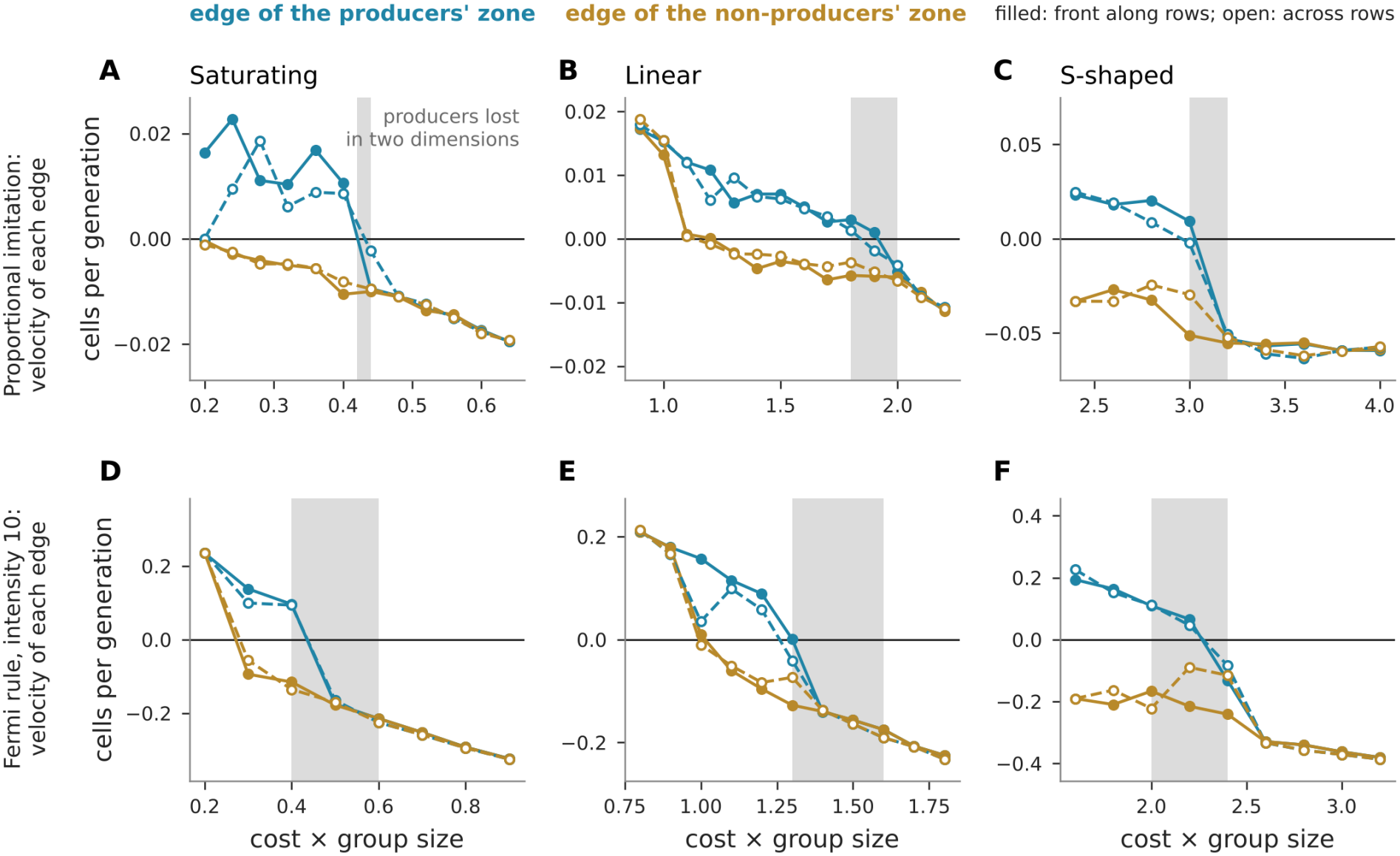
A planar front in a strip. Velocity of the two edges of the mixed zone against cost, for three goods (columns) and two update rules (rows). Positive values: the edge moves into the non-producers’ side. Blue: edge of the producers’ zone (the rightmost producer of each line); gold: edge of the non-producers’ zone (the leftmost non-producer). Where the two curves coincide the front is sharp; where they differ the mixed zone widens. Filled symbols: starting front along a lattice row; open symbols: across the rows. Grey band: the cost interval in which producers are lost in two-dimensional simulations (Tables S11 and S12). Strip 32 cells wide; one run per point.

##### The producers’ edge stops at the cost at which producers are lost in two dimensions

Table S15 compares the cost interval in which the velocity of the producers’ edge changes sign with the interval in which producers were lost in the two-dimensional simulations with mutation. They agree for the three goods and both rules, within one step of the cost grids; the orientation of the front shifts the threshold by at most one step.

**Table S15.** Cost (in units of 1/group size) at which the producers’ edge of a planar mixed zone stops advancing (interval between the last cost with a positive and the first with a negative velocity), and the interval in which producers are lost in two dimensions (Tables S11 and S12; the Fermi grid is coarser). Last column: the weak-selection critical cost of the lattice. Values in strip_front_velocities.csv.

| **Good** | **Proportional imitation: strip (along / across)** | **Proportional imitation: two dimensions** | **Fermi 10: strip (along / across)** | **Fermi 10: two dimensions** | **Weak-selection critical cost** |
|---|---|---|---|---|---|
| Saturating (Michaelis–Menten) | 0.40–0.44 / 0.40–0.44 | 0.42–0.44 | 0.4–0.5 / 0.4–0.5 | 0.4–0.6 | 0.42 |
| Linear | 1.9–2.0 / 1.8–1.9 | 1.8–2.0 | 1.3–1.4 / 1.2–1.3 | 1.3–1.6 | 0.99 |
| S-shaped, threshold 3.5 cells | 3.0–3.2 / 2.8–3.0 | 3.0–3.2 | 2.2–2.4 / 2.2–2.4 | 2.0–2.4 | 1.54 |

##### The linear good: the transitions sit at whole numbers

Two neighbouring cells on the triangular lattice share two neighbours, and each has three neighbours of its own. At a front edge, K_C_ − K_D_ is therefore the number of producers among the three private neighbours of the producer minus the same number for the non-producer, a whole number between −3 and 3. Under proportional imitation the producer can convert the non-producer only if K_C_ − K_D_ exceeds the cost (in units of 1/group size), and the reverse otherwise. Below a cost of 1 every edge with K_C_ − K_D_ ≥ 1 favours the producer. Above 2 only edges with K_C_ − K_D_ = 3 do, and these exist only where the front is locally flat; any producer that sticks out has a difference of at most 2 and is lost again. Above 3 no producer can ever convert a neighbour, which is the bound of Section S7.9. The measured transitions, at 1.0–1.1 for the non-producers’ edge and 1.9–2.0 for the producers’ edge, sit at the first two of these values. In a well-mixed population the linear good is lost above a cost of 1; in the strip, under proportional imitation, it takes over below 1, coexists with non-producers between 1 and 2, and is lost above 2.

##### Nonlinear goods

For a nonlinear good the set of possible moves changes at every value of *b*(*K* + *j*) − *b*(*K*), and the measured threshold does not coincide with a single one of them. Two observations, for which I have no derivation. For the saturating good the producers’ edge stops at the weak-selection critical cost (0.42) under both rules, although selection is strong; a possible reason is that the leading producers are few and scattered, so that the edge is close to a neutral front. For the linear and the S-shaped good, under proportional imitation, it stops at about twice the weak-selection critical cost (2.0 against 0.99; 3.0 against 1.54); for the linear good this is the rise of the total weight from 0.99 to about 1.9 on adapted fronts (Section S7.9). Under the Fermi rule at intensity 10 the factors are smaller (1.3 and 1.5).

##### What this gives

Not a formula for the threshold of a nonlinear good; that is still missing. It gives a reduction: the loss of producers in two dimensions is the reversal of one edge of a planar mixed zone, which is a one-dimensional problem. And it gives an experimental observable that does not need frequencies to be followed for many generations: seed the two types side by side and record in which direction each type spreads. The prediction for a saturating good over most of its cost range is that each type moves into the other’s side, under proportional imitation, with non-producers entering the producers’ side at every cost from 0.24 up. Limits: one run per point, one strip width, no mutation, and thresholds that depend on the update rule (Table S15).

#### S7.13 The first correction in selection strength: a reversal symmetry

How do the weak-selection results change first as selection gets stronger? An exact symmetry answers part of the question.

##### Reversal symmetry

Rename the two types: call non-producers ‘producers’ and count them. A cell with *K* producers among the *n* cells in range has *n* − *K* of the renamed type, and its payoff *b*(*K*) − *c*·s becomes the negative of the payoff, up to a constant, in a game with the same cost and with the steps of the benefit in reverse order. Any update rule that depends on the payoffs only through *δ* × (payoff differences), such as pairwise comparison with the Fermi function or birth–death with fitness exp(*δ* × payoff), therefore runs the mirror-image game at intensity −*δ*. Since the renaming exchanges the two fixation probabilities,

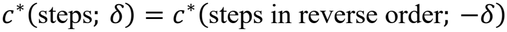

where *c*\* is the cost at which ρ_C_ = ρ_D_. This holds for any population structure in which all groups have the same size, at any intensity. On the 12- and 16-cell tori the two sides agree to all eight digits computed, at intensities 3 and 10.

##### Consequences

(i) At *δ* = 0 the critical cost is the same for a good and its mirror image: the weights are symmetric. This is the symmetry of Section S6.2, obtained here without the neutral process. (ii) The term of first order in *δ* changes sign under reversal. For a good with symmetric steps (linear; S-shaped with the threshold in the middle of the group) it vanishes, and the critical cost is an even function of *δ*: the weak-selection result is correct to first order. On 12 and 16 cells the first-order term of the linear and of the symmetric S-shaped good is below 10⁻⁶. (iii) In the well-mixed population the critical cost under the Fermi rule does not depend on *δ* at all (Section S7.11), so every correction is an effect of space.

##### The second-order matrix

To first order, *c*\*(*δ*) = Σ *ω*(*m*)Δ*b*(*m*) + *δ* · Σ *Q*(*m*, *m*′)Δ*b*(*m*)Δ*b*(*m*′), with a symmetric matrix Q that depends on the structure. I computed Q exactly for the 12- and 16-cell triangular tori, from critical costs at intensities ±0.25 for goods with one or two unit steps. By the reversal symmetry Q changes sign when both indices are reversed, which the computed matrices satisfy to seven digits, and its first and last rows are zero: the end steps do not enter at this order either. Split the steps into a symmetric part S and an antisymmetric part A; the first-order term is then 2·SᵀQA. On both tori every entry of Q·A is negative or zero when A is front-loaded, that is when each step is at least as large as its mirror image in the second half. Hence:

- for every increasing benefit whose earlier steps are at least as large as their mirror images, which includes every concave (saturating) benefit, the first correction lowers the critical cost on both tori;
- for the mirror-image goods (large steps last, such as synergy) it raises it;
- for the Michaelis–Menten good used here the correction is −1.59% of the critical cost per unit of intensity on 12 cells and −1.70% on 16 cells (second_order_correction.csv), in agreement with Table S13.

So the two orders sort goods by different properties of the steps: the weak-selection term by their curvature (the even part), the first correction by their skew (the odd part). A saturating good loses on both counts. A synergistic good with accelerating steps is impaired at weak selection (convex steps) and gains at first order. Limits: Q is known only for two small tori and grows slowly with size; it holds for rules of the Fermi type, not for proportional imitation or for birth–death with fitness linear in payoff; and it is a statement about the fixation criterion, not about persistence in large populations. The symmetry is elementary and may be known; I am not aware of a statement of it for public goods games.

#### S7.14 Which class applies to real cell populations?

The sign of the total effect for a saturating good depends on whether a cell replaces a living neighbour or neighbours compete for a vacated site (Section S7.8). I searched PubMed (4 December 2026) for how cells replace one another in epithelial monolayers.

- **Loss first, then division (vacated-site class).** In epithelia, cells divide in regions of low density, where they are stretched, and stretch itself triggers division through the channel Piezo1 (Gudipaty et al. 2017). In confluent MDCK monolayers division stops when cell area falls below a critical value, which suggests that at confluence division depends on space being made (Puliafito et al. 2012).
- **Division first, then loss (closer to the replace-a-neighbour class).** Overcrowding due to proliferation makes epithelia extrude live cells, which then die (Eisenhoffer et al. 2012). In the Drosophila notum, clones with an activated Ras oncogene compress the surrounding tissue and eliminate cells up to several cell diameters away (Levayer, Dupont & Moreno 2016), and wild-type MDCK cells compact and eliminate scribble-deficient neighbours (Wagstaff et al. 2016). In these cases the growth of one cell causes the loss of another nearby, though not always an adjacent one.
- **Models.** Renton & Page 2019 compare update rules for the additive Prisoner’s Dilemma in a Voronoi tessellation model of an epithelium. With division and death at unrelated places (‘decoupled’ updating) the critical benefit-to-cost ratio is 2.8, against 6.7 for death–birth on a hexagonal lattice and 7.3 for death–birth in the tessellation model; they attribute the difference to the decoupling and note that neither birth–death nor death–birth is realistic, since crowding induces extrusion and low density induces division. Kaveh, Komarova & Kohandel 2015 show that fixation probabilities under birth–death and death–birth differ on lattices, also in large populations, for mutants that differ from the wild type in birth or death rate.

##### What follows for this paper

Both modes of replacement are documented in the same kind of tissue, so neither class can be assumed for a given culture. It can be measured: by time-lapse imaging of a mixed culture, record whether cells next to a dividing cell are lost (first class) or whether cells divide next to a site where a cell was lost (second class), and how far apart the two events are. If division and loss are far apart, competition is no longer local, and the demographic term should be larger than under death–birth; the curvature term has not been computed for that case, which needs a model in which cells move. In sparse cultures that grow into free space the second class applies (Section S7.8).

### S8. Scope: which payoff model?

The results above use the ‘own-neighbourhood’ payoff: each cell plays one game, with the cells in its own range. This is the natural model for a diffusible growth factor that acts on the cell that takes it up. It is the model simulated by Archetti 2016 on Voronoi networks and analysed by Peña et al. 2016 (death–birth) and Renton & Page 2021 (cycle and epithelium models). Other theoretical papers use overlapping games: each cell takes part in the *k* + 1 games centred on itself and its neighbours and accumulates the payoffs (van Veelen & Nowak 2012; Wang, Perc & Szolnoki 2024; Wang & Su 2026).

The difference matters. With overlapping games on the cycle, van Veelen & Nowak 2012 showed that BD gives the well-mixed condition for every n-player game, linear or not: no effect of curvature. With one game per cell, BD is not blind to curvature, as Renton & Page 2021 found on the cycle and as I show in general. Peña et al. 2016 also note that the two ways of counting payoffs give different coefficients.

Under overlapping games and BD I recover van Veelen & Nowak’s result that BD on the cycle gives exactly uniform weights (0.322 each; mine, *N* = 60). On the triangular lattice the weights are still bell-shaped but much flatter: (0.103, 0.143, 0.162, 0.168, 0.162, 0.143, 0.103) at range 1, total 0.984 (Fig. S1c), and (0.030 … 0.058 … 0.030) at range 2, total 0.950. The first step is no longer zero, because a cell’s payoff now includes games in which the front cell is not a member. So the theorem’s ordering still holds on the lattice, but the effect is smaller, and on the cycle it disappears. I regard the own-neighbourhood model as the biologically motivated one for diffusible goods.

### S9. Relation to earlier work

I compared each result with the closest earlier work (Table S16). The main result, the curvature rule for public goods in space, was not found in any earlier paper. Several of its building blocks are known.

**Table S16.** Relation of each result to earlier work.

| **Result** | **Status** | **Closest earlier work** | **What these results add** |
|---|---|---|---|
| Criterion as a weighted sum of the steps (Section S3) | Known; new notation | *σ*-rule for multiplayer games: Wu, Traulsen & Gokhale 2013; Peña et al. 2016 ('gains from flipping', normalised coefficients) | Weights on the steps of *b* instead of on payoffs; mapping in Section S3 |
| BD and PC equivalent on regular graphs; update rules fall into two classes (Sections S4, S7.4) | Known | Allen & Nowak 2014, Sections 4.2 and 6 (pairwise games on vertex-transitive graphs; the argument is general); Débarre, Hauert & Doebeli 2014 (fecundity and survival effects under both rules); Wang & Su 2026 (linear public goods) | Checked exactly for nonlinear goods on 12-cell graphs |
| Weights from the two ends of a front edge (Section S4) | New as a formula for the step weights; the underlying condition is known (Allen & Nowak 2014) and the front argument is in Archetti 2014 | Allen & Nowak 2014 (under BD and PC a cooperator must out-earn its neighbours on average); Archetti 2014 (front argument, simulations); Borenstein et al. 2013 (only the boundary matters; linear good); cluster-boundary picture on the cycle in Peña et al. 2016; pair-approximation equation of Wang, Perc & Szolnoki 2024 | Exact formula for any nonlinear good, any regular graph, any range |
| Zero end weights (Section S5) | Known for the cycle, range 1; new in general | Renton & Page 2021: BD cycle coefficients (1, *Z* − 2, 0) | Any regular graph, any range; one-line argument |
| Symmetry of the weights | Automatic | True for any structure coefficients | Not a result of mine |
| Exact total (*N* − *n*)/(*N* − 1) (Section S6.2) | Known | Allen, Gore & Nowak 2013, supplement (linear diffusible good under birth–death); Allen & Nowak 2014, Theorem 16 (separate interaction and replacement graphs); Renton & Page 2021 (cycle); Wang & Su 2026 (regular graphs); Taylor, Day & Wild 2007; Grafen & Archetti 2008 | A direct proof for any regular graph; used as an ingredient of the lattice proofs |
| Curvature theorem; demographic and curvature terms (Sections S6, S6.1) | New for space and for public goods; the device is known | Peña, Wu & Traulsen 2016, supplement (Lemma 1, Proposition 2: structures whose coefficients cross twice favour games with convex or with concave gains from flipping; club-good example; no spatial BD or PC weights); Archetti 2013, 2014 (the pattern, by simulation); Peña & Nöldeke 2016 (convex order for group-size variability); Renton & Page 2021 (sigmoid goods under DB); Li et al. 2016 (a full-group threshold good can do worse in structured populations under DB, overlapping games) | The spatial weights; the condition on the steps of *b*, which classifies public goods (their condition on gains from flipping does not); the comparison of space with a well-mixed population |
| Proofs from three exact facts; linear-programming proof for the triangular lattice (Section S6.2) | New | None found for these weights; bounding local statistics by linear programming over exact balance equations is a known technique in other fields | Square, honeycomb, triangular lattices; rigorous two-sided bounds on the triangular weights |
| Death–birth weights: symmetric, zero or small end weights, less spread out than uniform (Theorem D) | New | Allen & Nowak 2014 (under death–birth a cooperator must out-earn the cells two steps away); Peña et al. 2016 (exact death–birth coefficients on the cycle, pair approximation) | Formula for the step weights; convex order proven on the square and triangular lattices |
| Cubic lattice (Theorem C′) | New | None found | Curvature theorem in three dimensions, tori of 7 cells a side or more |
| Planar front: mixed zone with two edges; thresholds (Section S7.12) | New to my knowledge; simulation | Archetti 2014 (fronts, simulations); Section S7.9 | The loss threshold in two dimensions as the reversal of one edge; whole-number transitions for the linear good |
| Reversal symmetry and the first correction in selection strength (Section S7.13) | Elementary; no earlier statement known to me | At weak selection the symmetry of the weights is automatic (row above); at finite intensity none found | Exact at any intensity for Fermi-type rules; sign rule for the first correction |
| Cycle: all weight on the middle step | Known for range 1; new for longer range | Renton & Page 2021 | Any range |
| Pair approximation in Bernstein form (Section S6.1) | New formula; method known | Peña et al. 2016 (DB; their supplement already integrates polynomials in Bernstein form); Wang, Perc & Szolnoki 2024 (PC, overlapping games); Peña, Lehmann & Nöldeke 2014 (Bernstein polynomials for well-mixed games) | BD and PC weights for the one-game model |
| DB: total weight 2(*N* − *n*)/(*N* − 2) | Known | Allen, Gore & Nowak 2013 (linear diffusible good under death–birth); Allen & Nowak 2014, Theorem 18; Peña et al. 2016 (cycle; mean of the coefficient distribution under pair approximation) | — |
| DB: first-producer goods impaired | Not general | Peña et al. 2016: not on the cycle (exact) or random regular graphs; yes in simulations on rings and lattices with 6 or more neighbours | My weights agree: impaired on the triangular lattice only (range 1) |
| Front balance at any selection strength; bound on the cost (Section S7.9) | New, elementary | Archetti 2014 (proportional imitation, simulations); none found for the identity | Exact identity for proportional imitation and birth–death; zero end weights in every configuration; bounds |
| Death–birth and empty sites: demographic bonus plus the same curvature term (Section S7.8) | Bonus known; curvature term new in this form | Ohtsuki et al. 2006; Peña et al. 2016 (volunteer's dilemma under death–birth); Renton & Page 2021 (sigmoid goods under death–birth) | Same decomposition for both classes; empty-site populations fall in the death–birth class even at 98% occupancy |

#### Taylor 1992; Taylor, Day & Wild 2007; Grafen & Archetti 2008

The cancellation of assortment and local competition that provides my calibration. Taylor, Day & Wild obtain an inclusive fitness effect of −*b* − *c*(*N* − 1) under birth–death on any homogeneous graph, so that a helping act is never favoured, and *b*/*c* > *k* approximately under death–birth.

#### van Veelen & Nowak 2012

Overlapping games on the cycle: BD gives the well-mixed condition for every game. See Section S8 for why my result differs.

#### Archetti 2013; Archetti 2014: the same model, by simulation

These papers introduced the model used here: one game per cell with the cells in the diffusion range, and update between neighbours. Archetti 2013 uses a square lattice of 900 cells with four neighbours, a logistic benefit of the number of producers in range, and two update rules (a cell takes the type of a fitter neighbour always, or with probability proportional to the payoff difference). It finds stable coexistence for most parameters; more producers, and a higher critical cost, when the inflection point is near the middle of the group, when the cost is low and when the range is short; no internal equilibrium when the benefit is nearly linear; loss of producers when they start below a threshold frequency; and invasion of producer clusters through local fluctuations. Its explanations use the gradient of selection of the well-mixed population. It compares the model with the overlapping-games model (which is more favourable to producers) but not with a well-mixed population. Archetti 2014 adds diffusion gradients, shows that their shape hardly matters, finds coexistence when the benefit is sigmoid, rarely when it is concave and never when it is linear, and gives the front argument: at a front about half of the cells in range are producers, so non-producers have the advantage if the benefit is concave or convex, and producers if it is sigmoid. The present work adds the comparison with well-mixed populations under a demography that is neutral for linear goods, the exact weights and the zero end weights, the theorem that classifies goods, the proofs, and the exact balance at the front under proportional imitation, the rule of these papers (Section S7.9). In Fig. 6 of Archetti 2013 (range 3, steepness 20) producers are lost at low thresholds (*h* up to about 0.3) and at *h* = 0.9, and do best at *h* of 0.6 to 0.8; this is the direction of my result for goods that saturate early, although the figure shows outcomes on the lattice only, not relative to a well-mixed population. These papers are the source of the front picture (2014) and of the qualitative pattern (both).

#### Allen & Nowak 2014

A survey with proofs for pairwise games on weighted vertex-transitive graphs. Under birth–death, pairwise comparison and death–birth with selection on death, a strategy is favoured under weak selection if and only if its carriers have a higher payoff than their neighbours on average; under death–birth and birth–death with selection on death, than their neighbours’ neighbours. With separate interaction and replacement graphs (their Section 6) the conditions for the donation game are −*c*(*N* − 1) + *b*(Np − 1) > 0 and −*c*(*N* − 2) + *b*(2Np − 2) > 0 in my case, where *p* is the weight of self-interaction. Three of my results are therefore known or follow at once: the equivalence of BD and PC, the two classes of update rules of Section S7.4, and both exact totals (Sections S6.2 and S7.4). My front identity is their first condition written as a sum over front edges. Débarre, Hauert & Doebeli 2014 unify update rules and effects on fecundity and survival for pairwise interactions in populations of fixed size: effects on fecundity under birth–death are equivalent to effects on survival under death–birth, and the outcome depends on the step of the life cycle on which the effect acts. That is the general form of my finding that goods acting on survival are covered by the same weights (Section S7.4).

#### Peña, Nöldeke & Lehmann 2015; Peña & Nöldeke 2016

In group-structured populations with continuous-strategy (*δ*-weak) selection, relatedness only rescales the cost of a public good; the shape of the benefit does not interact with structure. This does not contradict my result: my effect arises with discrete strategies under weak selection on payoffs, where joint statistics of more than two individuals matter (Ohtsuki 2014, who shows that an n-player game among relatives generally needs the genetic association of *n* individuals, and fewer only for games of low degree). Peña & Nöldeke 2016 use the convex order to show that variability in group size helps or hinders cooperation according to the convexity of the gain function; with the supplement of Peña, Wu & Traulsen 2016 this is the closest precedent for my method. For well-mixed populations, Peña, Lehmann & Nöldeke 2014 treat gain sequences with Bernstein polynomials, including unimodal ones.

#### McAvoy & Hauert 2016

They give *σ*-rules for multiplayer games and ask when a multiplayer game reduces to smaller games. It does not give the front formula, the zero end weights in general, or the curvature classification.

#### Peña, Wu & Traulsen 2016

They compare population structures by the usual (first-order) stochastic order of the normalised structure coefficients: a structure is better if it favours cooperation in every ‘cooperation game’ in which the other does. When the coefficients of two structures cross twice, they show that neither is better than the other, and turn to the volume of games favoured. They treat well-mixed populations, the cycle under death–birth, group splitting and aspiration dynamics; not birth–death or pairwise comparison on graphs. The supplement goes further than the main text. Its Lemma 1 and Proposition 2 use the increasing convex and increasing concave orders: when the coefficients cross twice with the pattern +, −, +, there are games with convex gains from flipping that only the first structure favours, and games with concave gains that only the second favours. The example is a club good with geometric synergy or discounting, and Proposition 9 notes that aspiration dynamics and the Moran process form such a pair. This is the device of my curvature theorem. What is new here is stated in Section S6: the spatial weights under BD and PC, which make space and the well-mixed population such a pair with equal totals; and the condition on the steps of the benefit, which is what classifies public goods, since the gains from flipping of a public good are neither convex nor concave. My theorem is an application and sharpening of their Proposition 2, not a new method.

#### Peña et al. 2016

Same payoff model as here, with range 1 (one game with the *k* neighbours), death–birth only: exact coefficients on the cycle, pair approximation for random regular graphs, simulations on rings and lattices. Their exact cycle formula gives a check of my weights that is independent of my code: it predicts *ω*(1) = (*N* − 3)/(2(*N* − 2)) = 0.4949 and a total of 2(*N* − 3)/(*N* − 2) = 1.980 for *N* = 100; my Monte Carlo values are 0.495 and 1.979 (Table S1). It also shows that death–birth does not always under-weight the first step: on the cycle and on random regular graphs the first step is over-weighted. Their simulations show the volunteer’s dilemma doing worse than in a well-mixed population on rings and lattices with six or more neighbours, which agrees with my weights for the triangular lattice.

#### Renton & Page 2019

The additive Prisoner’s Dilemma only; relevant here because it shows that the choice among update rules matters more than cell motility, and that a rule with division and death at unrelated places favours cooperation more than death–birth does. Their later paper (Renton & Page 2021) treats public goods and is discussed in the next paragraph.

#### Renton & Page 2021

One game per cell, on the cycle (birth–death, death–birth, shift updating), on a hexagonal lattice with death–birth, and in a Voronoi model of an epithelium with global updating. For BD on the cycle they obtain the coefficients (1, *Z* − 2, 0), so that the condition for a general benefit depends only on its middle step; this is my cycle result for range 1, and my total (*N* − 3)/(*N* − 1). For sigmoid benefits on the hexagonal lattice and in the Voronoi model, the critical benefit-to-cost ratio is symmetric in the inflection point and lowest when it is in the middle, while the well-mixed value does not depend on shape. This is the closest qualitative precedent for Fig. S2e, in a setting (death–birth, global updating) where structure helps all goods. It also suggests that the pattern survives on Voronoi networks.

#### Masroni et al. 2023

Concave goods collapse in breast-tumour models under clonal updating and are rescued by epigenetic best response. My result gives the general reason for the collapse under the clonal rule.

#### Wang, Perc & Szolnoki 2024; Allen et al. 2024; Wang & Su 2026

General machinery. Wang, Perc & Szolnoki treat any multiplayer game on regular graphs with overlapping games, pair approximation, pairwise comparison and death–birth; their nonlinear examples are punishment games, not saturating or threshold goods. Allen et al. treat nonlinear collective action on arbitrary networks under death–birth through ‘collective relatedness’. Wang & Su treat linear public goods on any network and obtain *r* > *G*(*N* − 1)/(*N* − *G*) for BD and PC on regular graphs. None gives the front formula, the zero end weights in general, or the curvature classification.

#### Archetti 2026a (assortment in groups without local competition)

Same criterion and step weights; there the weights came from the assortment distribution and could be anything. Here space produces a specific shape (bell-shaped, zero at the ends) with a fixed total, which turns ‘assortment can impair cooperation’ into a classification by the curvature of the steps.

#### Other shape-dependent results

Hauert & Doebeli 2004 and Hauert 2006: space inhibits cooperation in the pairwise snowdrift game under strong selection, by simulation. Hauert et al. 2006 introduced the geometric synergy and discounting family for well-mixed groups; my theorem predicts that both are impaired under BD and PC. Li, Wu & Wang 2014: death–birth, pair approximation, overlapping games; discounting raises the critical benefit-to-cost ratio as cells have more neighbours, and with weak synergy an intermediate number of neighbours is worst. Li et al. 2016: overlapping games, death–birth, pair approximation on regular graphs. For a linear public good structure helps, less so with more neighbours. For a threshold good that needs every member of the group to contribute, structure can be worse for cooperators than a well-mixed population, and the authors conclude that structured populations are not always beneficial for nonlinear group interactions. This is a precedent for the direction of my result in one extreme case, a good whose whole value is in the last step; in my weights that step is under-weighted under death–birth on the triangular lattice, as the first step is. Coder Gylling & Brännström 2018: continuous investment, quadratic benefits and costs, assortment through relatedness without local competition; higher relatedness promotes cooperation and reduces the scope for evolutionary branching, whatever the curvature. It concerns assortment without spatial structure. I found no paper stating that space impairs saturating goods and promotes sigmoid goods with intermediate thresholds under a demography that is neutral for linear goods, and none that contradicts it.

#### Other models of diffusible goods

Allen, Gore & Nowak 2013: a linear diffusible good on graphs under weak selection. Under death–birth the condition is *b*(*N*(*φ*₀ + *φ*₁) − 2) > *c*(*N* − 2), or *b*/*c* > 1/(*φ*₀ + *φ*₁) in a large population, in terms of the shares of the good kept by the producer and received by a neighbour. Under birth–death (supplement) it is *b*(Nφ₀ − 1) > *c*(*N* − 1), or bφ₀ > *c*: a producer is favoured only through the share of its own product that it keeps. For a good shared equally within a fixed range these are my two exact totals. Nonlinear benefits are not treated. Borenstein et al. 2013: square lattice, every site occupied, a good that decays exponentially with distance, growth linear in the local concentration; only cells at a boundary divide, replacing a random neighbour at a rate proportional to their growth rate, a rule of the birth–death kind. There is no coexistence; the dynamics are neutral or biased drift and are reported as almost the same as in an equivalent well-mixed model. This agrees with my calibration: under birth–death, space is neutral for a linear good. The authors state that the interior of a group of cells plays no role in such models, which is the front picture again, and report that a saturating uptake does not give coexistence either. Their File S1 derives the benefit at which a single producer is as likely to divide as to be replaced: the benefit multiplier times the difference between the concentration at the producer and at its neighbour must equal the cost. This is the front condition for a linear good on one edge, and it shows the same thing as Section S7.7: with a gradient the producer keeps a private share, which is the only reason a linear good can be favoured under this rule. Scheuring 2014: a one-dimensional lattice with a decaying good, a linear or saturating effect on replication, and competition between the two neighbours of a dead cell in proportion to their replication rates, in two variants that differ in whether the dead cell’s product is still counted. Both variants are of the death–birth kind. With a linear effect a block of producers and a block of non-producers do not coexist under either variant; with a saturating effect coexistence is typical when the dead cell’s product is not counted and impossible when it is (so the abstract and the analysis; one sentence of the introduction has the two labels exchanged). There is no well-mixed comparison. This is consistent with Section S7.8, where saturating producers and non-producers coexist over a wide range of costs under death–birth. None of the three compares critical costs in space and in a well-mixed population for nonlinear goods.

### S10. Limitations

The limitations of the results, in one place.

- **Payoff model.** The results are for goods that act on the cell that takes them up: one game per cell, with the cells in its range. With overlapping games the effect is weaker on lattices and absent on the cycle (Section S8). A diffusion gradient in place of a fixed range changes little (Section S7.7).
- **Demography: the result needs direct replacement of a neighbour.** The calibration that makes space neutral for linear goods holds, under weak selection, for birth–death, death by fitness with random replacement, and clonal pairwise comparison (Section S7.4). Where the neighbours of one cell compete among themselves (death–birth, survival among the neighbours of a parent, or division into empty sites, even when only 2% of the sites are empty; Section S7.8), space helps every good I tried at low and intermediate cost, saturating goods least. Being at carrying capacity does not decide which case applies; the mode of cell replacement does. Which mode a given tissue or culture has is an empirical question, and the assignment of biological mechanisms to the two cases is discussed in Section S7.14. The general dispersal model of Grafen & Archetti 2008 is not covered.
- **‘Convex steps’ is not the same as ‘saturating’.** The class is defined by the third difference of the benefit. All the standard saturating families have convex steps, but a concave benefit can have linear steps (a quadratic, for which space is neutral) or concave steps. Steep S-shaped goods have steps that are neither convex nor concave, and are classified from the weights, not by the theorem. The theorem should be quoted with its condition.
- **Weak selection and strong selection.** The theory compares fixation probabilities under weak selection. Under stronger selection (Section S7.6) its critical cost still predicts where producers of saturating goods disappear in space, under all seven rule and strength settings I tried. Three things differ: under update rules with neutral turnover, producers are more frequent in space than in well-mixed populations at very low cost; S-shaped goods with a middle threshold persist beyond the predicted cost; and under strong pairwise rules the linear good is helped by space, because the front adapts. Population size (400 to 2,500 cells) and starting frequency (10 to 90%) do not change the lattice results (Section S7.10), but each point rests on two or three runs. For strong selection the theory gives an identity, an exact but implicit formula for the fixation probability, an exact result on the cycle and bounds (Sections S7.9, S7.11), not thresholds on lattices: where the front adapts, the cost at which producers are lost is known only from simulation, and the bounds exceed it by a factor of 1.6 to 5.
- **Irregular graphs.** The front identity holds on any graph, and on Voronoi networks the numerical results match the lattice (Section S7.5). But the total weight is then only close to 1, the lattice proofs do not apply, and the benefit was defined on the number of producers in range, not on their fraction.
- **What is proven.** The full theorem is proven for groups of up to 5 cells (square and honeycomb lattices, cycles), for the triangular lattice and for the simple cubic lattice with nearest-neighbour goods; the last two proofs are computer-assisted, with dual feasibility checked in exact arithmetic, for triangular tori of 5 to 4,000 cells a side (Theorem C) and cubic tori of 7 to 160 cells a side (Theorem C′, with a margin of only 0.01 on one inequality). Under death–birth the convex order is proven for the square lattice from 6 cells a side and the triangular lattice from 10 (Theorem D); smaller tori, the cubic lattice and all longer ranges are not covered. For Bernstein goods and geometric steps it is proven for every graph with groups of up to 7. For larger neighbourhoods and for irregular graphs it rests on numerical weights. The result for random regular graphs of any degree uses the pair approximation, which is off by about 7% at the peak for six neighbours.
- **Numerical weights.** Lattice weights come from Monte Carlo sampling of the neutral process at *N* = 400 (some at *N* = 900), with errors of about 0.001–0.005. Exact values exist only for graphs of up to 16 cells and for the cycle.
- **Finite populations.** The total weight is (*N* − *n*)/(*N* − 1), not 1. When the group is not small compared with the population the linear term is not negligible: for range 3 at *N* = 400 it lowers the critical cost of a linear good by 9%.
- **Size of the effect.** It shrinks as cells have more neighbours (Fig. S4B). It is largest for nearest-neighbour goods in tissues where a cell has few neighbours.
- **Death–birth.** Goods whose value lies in the first producer are impaired under death–birth on the triangular lattice and, in my computations, for longer ranges, but not on the cycle, the square lattice or random regular graphs (Section S9).
- **Relation to earlier work.** The mathematical device of the curvature theorem is not new (supplement of Peña, Wu & Traulsen 2016), and several ingredients are special cases of Allen & Nowak 2014. What I did not find anywhere is the application: the spatial weights for a diffusible good, and the resulting classification of public goods by the shape of the benefit.
- **Model simplifications.** Two fixed strategies, a fixed cost per producer, no regulation of production. Plastic (epigenetic) producers behave differently (Masroni et al. 2023).
- **No data.** The predictions have not been tested. A test needs the shape of the benefit and the number of cells the good reaches, because the threshold matters relative to that number.

### S11. Summary of the conclusions

In one sentence: what space does to a public good is a demographic term that depends on how cells replace one another and is the same for every good, plus a curvature term that depends on the shape of the good and is negative for saturating goods under every update rule I could analyse. Fig. S11 gives the consequences case by case.

**Fig. S11.**
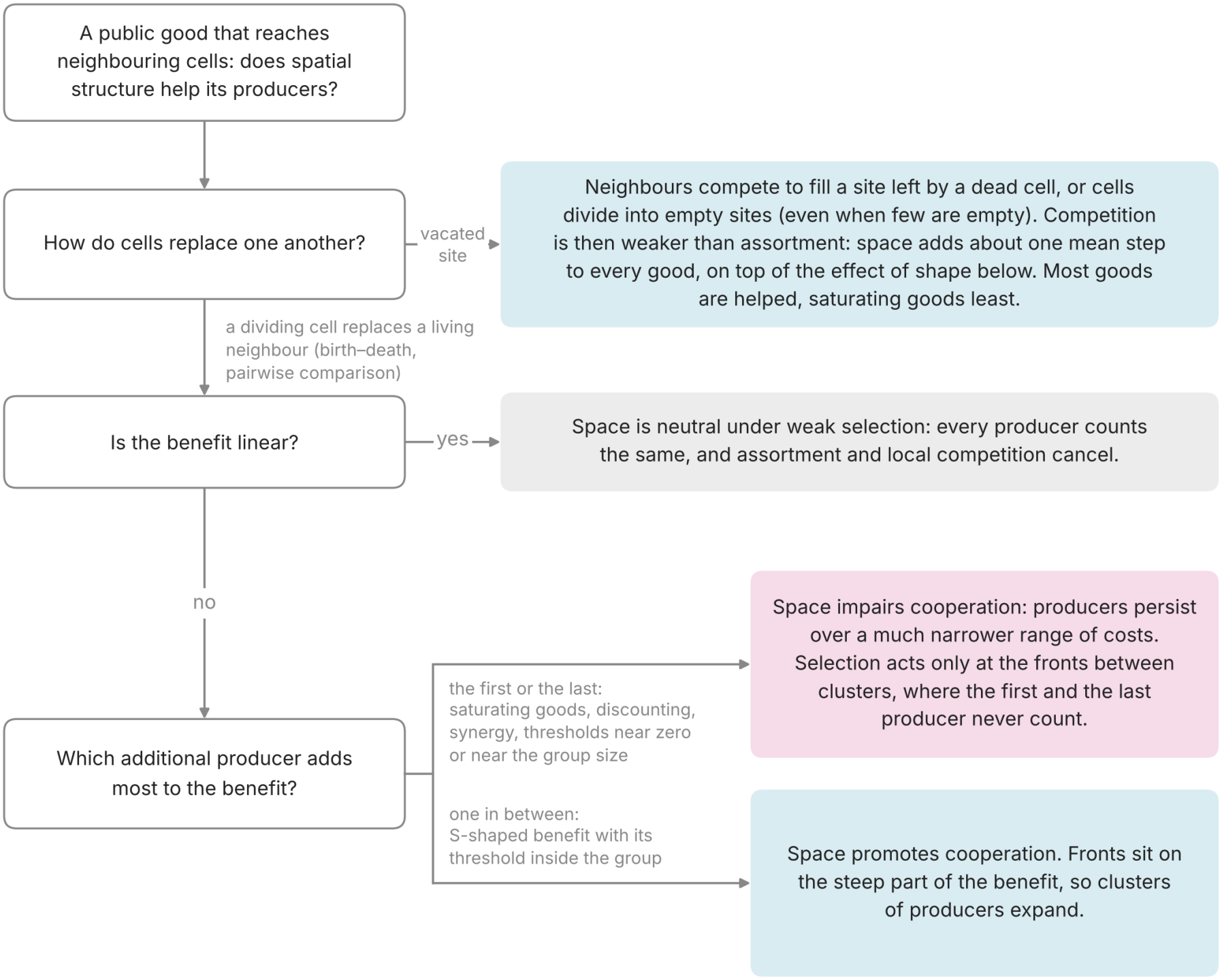
Summary of the conclusions for a public good that reaches neighbouring cells. Blue: space helps producers; pink: space impairs them; grey: neutral.

### S12. Computational methods

- Weights: for each structure, 2×10⁴–10⁵ neutral excursions from a single mutant on a random site, run until fixation or loss. At each neutral event (a random cell is replaced by a copy of a random neighbour), the first-order selection term for each step payoff 1[*K* ≥ *m*] and for the cost was accumulated for the configuration and for its complement, sampled with probability *q* and weighted 1/*q*. *ω*(*m*) is the ratio of the step term to the cost term. Code: wslib.py.
- Critical costs: *c*\* = Σ *ω*(*m*)Δ*b*(*m*); effects are relative to the well-mixed 1/*n* weights with the same *n*.
- Simulations: numba implementations of BD, PC and well-mixed counterparts (random groups of *n*), mutation *u*, time-averaged producer frequency after burn-in. Code: simlib.py.
- Five update rules (Section S7.4): transition matrices over all 2^12^ configurations, fixation probabilities by sparse direct solution, central differences in selection strength (±0.002). Weights are the derivative for each step payoff divided by that for the cost.
- Theorem C (Section S6.2): lpproof.py builds the constraint matrices for the 19-cell window in orbit variables (22,667 orbits of patterns under the 12 symmetries; 22 pair equations, 63 translation equations, 63 flow-balance equations), solves the linear programs with HiGHS and checks dual feasibility pattern by pattern. Pair functions from the Fourier sum for the *L* × *L* torus. The multipliers are in lp_certificates.npz; bounds for every size in triangular_lattice_certificate_all_sizes.csv, triangular_lattice_lp_bounds.csv and triangular_lattice_lp_weight_bounds.csv.
- Exact computations at any selection strength (Section S7.11): strongexact.py; transition matrices over all 2^12^ (or 2^13^) configurations, absorption probabilities and accumulated front sums by sparse direct solution; critical costs by bisection to 3 × 10⁻⁵. Results in exact_strong_selection_12cells.csv.
- Voronoi networks (Section S7.5): Delaunay neighbours of points in a periodic square (3×3 tiling), optional Lloyd relaxation. Weights from 6,000 neutral excursions per network, boundary edges weighted 1 (pairwise comparison) or 1/(d_C_·d_D_) (birth–death); a new mutant appears on a random cell (pairwise comparison) or on a random neighbour of a random cell (birth–death). Code: voronoilib.py.
- Cost sweeps (Section S7.6): sweep.py; results in cost_sweep_strong_selection.csv.
- Update rules and selection strengths (Section S7.6): sweep2.py and simlib2.py; results in rule_sweep.csv. Under proportional imitation, which has no neutral turnover, cells also mutate spontaneously at a rate of 2×10⁻⁵ per update.
- Diffusion gradients (Section S7.7): gradlib.py; neutral excursions with the amount received at each end of every front edge recorded on a grid of 4,001 values; results in gradient_effects.csv.
- Empty sites and vacated sites (Section S7.8): simlib2.py (elastic_lattice, elastic_wellmixed) and simlib3.py (db_lattice), run from sweep2.py and sweep3.py; results in elastic_sweep.csv, gapfilling_sweep.csv (which records every parameter) and vacated_site_summary.csv. Death probability 0.05: 6×10⁷ events; 0.02: 10⁸ events; the first quarter discarded.
- Front statistics (Section S7.9): simlib3.py (pc_probe). 2×10⁷ update events, the first 6×10⁶ discarded; every 5 updates per cell all producer/non-producer edges are recorded with the numbers of producers in range of their two ends. Results in front_statistics.csv and front_statistics_upper_limit.csv.
- Population size and starting frequency (Section S7.10): sweep3.py; 16,667 updates per cell, the first 4,444 discarded; results in size_and_start_sweep.csv.
- Theorems C′ and D (Section S6.2): lpgen.py (any lattice whose group is the closed neighbourhood; orbits by byte lookup tables; sparse constraint matrices) and lpdb.py (death–birth objective from two-step path counts; rounding of multipliers to 10⁻⁶ and exact integer check of dual feasibility). Results in cubic_lattice_certificate_exact_arithmetic.csv, triangular_lattice_certificate_exact_arithmetic.csv, death_birth_certificate_all_sizes.csv, death_birth_lp_bounds.csv and death_birth_certificate_cubic.csv.
- Larger exact systems and the second-order matrix (Sections S7.11, S7.13): strongexact2.py; orbits of configurations under the automorphisms of the torus (translations and the point-group maps compatible with it); jump chain solved directly up to 3,000 orbits and by GMRES with symmetric block Gauss–Seidel preconditioning above (residual below 10⁻⁸; checked against the direct solution on 16 cells and against the 12-cell results without symmetry reduction). Critical costs by bisection to 10⁻⁵ (Table S14) or 10⁻¹¹ (second-order matrix, central differences at intensities ±0.25).
- Strip (Section S7.12): striplib.py (front_trace). Strip of 32 × 240 cells, window recentred on the mixed zone, 20,000 updates per cell or until the zone fills the window; edge positions every 20 updates per cell; velocities from a linear fit over the second half of the record, converted to cell diameters (rows are √3/2 apart for a front along a row and ½ apart across the rows).
- Intensity 30 in a large population (Section S7.11): simlib2.py, 900 cells, 12,000 updates per cell, the first 4,000 discarded; fermi30_lattice_sweep.csv.
- All result tables (CSV) are in Dataset S1, folder results/.

