## Supplementary material for "When spatial structure impairs the production of public goods": SI: gradlib.py

```
"""Public goods whose effect decays with distance (diffusion gradient), on a triangular lattice.
Gradient as in Archetti (2014, PLoS ONE 9:e108526):  G(i) = 1 - [g(i) - g(0)] / [g(D) - g(0)],
g(i) = 1 / (1 + exp(-z (i - d) / D)),  i = distance in cells.  A cell receives  K = sum over cells within D of
G(distance) * (1 if producer), and its benefit is B(K / W) with W = sum of all the weights (the largest possible K).
Weak selection: by the front identity the critical cost is E[B(K_C/W) - B(K_D/W)] over boundary edges of the
neutral process."""
import numpy as np
import numba as nb
from scipy.stats import binom

OFF1 = [(1, 0), (-1, 0), (0, 1), (0, -1), (1, 1), (-1, -1)]


def gradient(D, z, d):
    i = np.arange(D + 1)
    g = 1 / (1 + np.exp(-z * (i - d) / D))
    return 1 - (g - g[0]) / (g[D] - g[0])


def tri_groups(L, D):
    """Neighbours, group members and the hex distance of each member, triangular lattice with periodic boundaries."""
    disk = [(dy, dx) for dy in range(-D, D + 1) for dx in range(-D, D + 1) if (abs(dy) + abs(dx) + abs(dy - dx)) // 2 <= D]
    dist = np.array([(abs(dy) + abs(dx) + abs(dy - dx)) // 2 for dy, dx in disk])
    idx = lambda y, x: (y % L) * L + (x % L)
    nbr = np.array([[idx(y + dy, x + dx) for dy, dx in OFF1] for y in range(L) for x in range(L)], np.int64)
    grp = np.array([[idx(y + dy, x + dx) for dy, dx in disk] for y in range(L) for x in range(L)], np.int64)
    return nbr, grp, dist


@nb.njit(cache=True)
def front_hist(nbr, grp, gw, n_exc, q, seed, nbins):
    """Neutral excursions from one mutant. Histograms of K/W at the producer end (HC) and the non-producer end (HD)
    of boundary edges, for each configuration and its type-swapped copy."""
    np.random.seed(seed)
    N, k = nbr.shape
    n = grp.shape[1]
    Wtot = gw.sum()
    HC = np.zeros(nbins)
    HD = np.zeros(nbins)
    s = np.zeros(N, np.int8)
    K = np.zeros(N)
    for e in range(n_exc):
        s[:] = 0
        s[np.random.randint(N)] = 1
        M = 1
        while 0 < M < N:
            if np.random.random() < q:
                for x in range(N):
                    t = 0.0
                    for a in range(n):
                        if s[grp[x, a]] == 1:
                            t += gw[a]
                    K[x] = t
                for x in range(N):
                    if s[x] == 1:
                        for a in range(k):
                            y = nbr[x, a]
                            if s[y] == 0:
                                HC[int(K[x] / Wtot * (nbins - 1) + 0.5)] += 1.0
                                HD[int(K[y] / Wtot * (nbins - 1) + 0.5)] += 1.0
                                HC[int((Wtot - K[y]) / Wtot * (nbins - 1) + 0.5)] += 1.0
                                HD[int((Wtot - K[x]) / Wtot * (nbins - 1) + 0.5)] += 1.0
            i = np.random.randint(N)
            j = nbr[i, np.random.randint(k)]
            if s[i] != s[j]:
                M += 1 if s[j] == 1 else -1
                s[i] = s[j]
    return HC, HD


def critical_cost_space(HC, HD, B):
    x = np.linspace(0, 1, len(HC))
    return (HC @ B(x) - HD @ B(x)) / HC.sum()


def critical_cost_wellmixed(G, ring_sizes, B, nx=160):
    """Well-mixed reference: the other cells in range are producers independently with probability x, x uniform.
    Exact: enumerate the number of producers in each distance ring."""
    W = G[0] + sum(G[r] * m for r, m in ring_sizes.items())
    xs, wx = np.polynomial.legendre.leggauss(nx)
    xs = (xs + 1) / 2
    wx = wx / 2
    rings = sorted(ring_sizes)
    counts = np.array(np.meshgrid(*[np.arange(ring_sizes[r] + 1) for r in rings], indexing="ij")).reshape(len(rings), -1)
    Koth = sum(G[r] * counts[a] for a, r in enumerate(rings))
    gain = B((G[0] + Koth) / W) - B(Koth / W)
    tot = 0.0
    for x, w in zip(xs, wx):
        p = np.ones(counts.shape[1])
        for a, r in enumerate(rings):
            p = p * binom.pmf(counts[a], ring_sizes[r], x)
        tot += w * (p @ gain)
    return tot
```
