## Supplementary material for "When spatial structure impairs the production of public goods": SI: lpdb.py

```
"""Death-birth weights by linear programming, on the same pattern measure as lpgen.py.
Under death-birth the neighbours of a vacated site compete, so a producer is compared with the cells two random-walk
steps away:  w_DB(m) = P2(K_C >= m) - P2(K_C <= n - m), where P2 is the law of K_C over producer/non-producer pairs
weighted by the two-step walk (number of common neighbours).  The pair is inside the two-ring window around the producer."""
import numpy as np
from scipy.optimize import linprog
from scipy.sparse import vstack
import lpgen as lg

SQUARE = dict(NB=[(1, 0), (-1, 0), (0, 1), (0, -1)], gens=[((0, -1), (1, 0)), ((0, 1), (1, 0))])


def two_step(lat):
    """Orbit-summed tables qK2[K] = sum over patterns with K_C = K of (number of two-step paths from the centre to cells
    of the other type), in the orbit order of lpgen.structure(lat); also the two-step path counts of the window cells."""
    NB = [tuple(v) for v in lat["NB"]]; k = len(NB); sites = lg.window(lat); m = len(sites)
    idx = {s: i for i, s in enumerate(sites)}
    G = lg.group(lat["gens"])
    perms = [np.array([idx[tuple(int(x) for x in g @ np.array(s))] for s in sites]) for g in G]
    masks = np.arange(2 ** m, dtype=np.int64); nbytes = (m + 7) // 8; canon = masks.copy()
    for p in perms:
        img = np.zeros(2 ** m, dtype=np.int64)
        for bidx in range(nbytes):
            t = np.zeros(256, dtype=np.int64)
            for v in range(256):
                x = 0
                for bit in range(8):
                    i = 8 * bidx + bit
                    if i < m and (v >> bit) & 1: x |= 1 << int(p[i])
                t[v] = x
            img |= t[(masks >> (8 * bidx)) & 255]
        np.minimum(canon, img, out=canon)
    del img
    orb, inv = np.unique(canon, return_inverse=True); del canon
    no = len(orb); keep = orb != 2 ** m - 1
    origin = tuple([0] * len(NB[0])); cnt = {s: 0 for s in sites}
    for v in NB:
        for u in NB:
            s = tuple(a + b for a, b in zip(v, u))
            if s != origin: cnt[s] += 1
    w2 = np.zeros(2 ** m, dtype=np.float64)
    for i, s in enumerate(sites):
        if cnt[s]: w2 += cnt[s] * (1 - ((masks >> i) & 1))
    pop = np.array([bin(x).count("1") for x in range(2 ** k)]); Kfull = 1 + pop[masks & (2 ** k - 1)]
    qK2 = np.array([np.bincount(inv, weights=w2 * (Kfull == K), minlength=no)[keep] for K in range(k + 2)])
    return dict(qK2=qK2, cnt=[cnt[s] for s in sites], sites=sites, n=k + 1)


def weight_coeffs(n, m):
    c = {}
    for K in range(1, n + 1):
        v = (1 if K >= m else 0) - (1 if K <= n - m else 0)
        if v: c[K] = v
    return c


def d2_coeffs(n, mm):
    c = {}
    for l in range(1, mm + 1):
        for K, v in weight_coeffs(n, l).items(): c[K] = c.get(K, 0) + (mm - l + 1) * v
    return {K: v for K, v in c.items() if v}


def total_coeffs(n):
    return {K: 2 * K - n for K in range(1, n + 1) if 2 * K != n}


def front2(T2, a):
    return sum(c * a(*s) for c, s in zip(T2["cnt"], T2["sites"]) if c)


def objective(T2, c):
    return sum(v * T2["qK2"][K] for K, v in c.items())


def maximise(S, T2, a, c, N, use=("pair", "tr", "dyn")):
    """Largest value of sum_K c[K] P2(K_C = K): (LP value, certified dual bound, multipliers, dual violation per pattern)."""
    blocks, b, a1 = lg._system(S, a, N, use)
    A = vstack(blocks).tocsc(); o = objective(T2, c); f2 = front2(T2, a)
    res = linprog(-o, A_eq=A, b_eq=b, bounds=(0, None), method="highs")
    if res.status != 0: return np.nan, np.nan, None, np.nan
    lam = -res.eqlin.marginals
    viol = max(0.0, -((A.T @ lam - o) / S["size"]).min())
    return -res.fun / f2, (b @ lam + viol * S["n_adjacent"] * a1) / f2, lam, viol


def bound_from_certificate(S, T2, a, lam, N, viol=0.0):
    blocks, b, a1 = lg._system(S, a, N)
    return (b @ lam + viol * S["n_adjacent"] * a1) / front2(T2, a)


def rationalise(blocks, o, size, lam, D=10 ** 6):
    """Round the multipliers to multiples of 1/D and compute, in exact integer arithmetic, the largest violation of dual
    feasibility per pattern.  Returns (integer multipliers, violation as a Fraction).  The constraint matrices and the
    objective are integer-valued, so this part of the certificate involves no rounding error."""
    from fractions import Fraction
    A = vstack(blocks).tocsc()
    assert abs(A.data - np.rint(A.data)).max() == 0 and abs(o - np.rint(o)).max() == 0
    Ai = A.astype(np.int64); Ai.data = np.rint(A.data).astype(np.int64)
    Lam = np.rint(np.asarray(lam) * D).astype(np.int64)
    assert abs(Ai).sum(axis=0).max() * np.abs(Lam).max() < 2 ** 62
    slack = np.asarray(Ai.T @ Lam).ravel() - D * np.rint(o).astype(np.int64)
    size = np.asarray(size).astype(np.int64)
    j = int(np.argmin(slack / size))
    worst = Fraction(int(slack[j]), int(size[j])) / D
    assert np.all(slack * int(size[j]) >= int(slack[j]) * size)        # exact comparison of the fractions
    return Lam, max(Fraction(0), -worst)
```
