## Supplementary material for "When spatial structure impairs the production of public goods": SI: lpgen.py

```
"""Linear-programming bounds on step weights (birth-death / pairwise comparison, range 1) for any lattice whose
group is the closed neighbourhood: triangular (k = 6), simple cubic (k = 6), king's-move square lattice (k = 8).
Generalises lpproof.py; see there for the statement of the constraints (pair, tr, dyn, symmetry).
Patterns are stored as bit masks over the cells within two steps of the centre: bit i set = cell i has the centre's type."""
import itertools
import numpy as np
from scipy.optimize import linprog
from scipy.sparse import csr_matrix, vstack

TRI = dict(NB=[(1, 0), (1, 1), (0, 1), (-1, 0), (-1, -1), (0, -1)], gens=[((1, -1), (1, 0)), ((0, 1), (1, 0))])
CUBIC = dict(NB=[(1, 0, 0), (-1, 0, 0), (0, 1, 0), (0, -1, 0), (0, 0, 1), (0, 0, -1)],
             gens=[((0, 1, 0), (0, 0, 1), (1, 0, 0)), ((0, 1, 0), (1, 0, 0), (0, 0, 1)), ((-1, 0, 0), (0, 1, 0), (0, 0, 1))])
KING = dict(NB=[(1, 0), (1, 1), (0, 1), (-1, 1), (-1, 0), (-1, -1), (0, -1), (1, -1)], gens=[((0, -1), (1, 0)), ((0, 1), (1, 0))])


def group(gens):
    gens = [np.array(g) for g in gens]
    G = {tuple(map(tuple, np.eye(len(gens[0]), dtype=int)))}
    frontier = list(G)
    while frontier:
        new = []
        for g in frontier:
            for h in gens:
                x = tuple(map(tuple, np.array(g) @ h))
                if x not in G:
                    G.add(x); new.append(x)
        frontier = new
    return [np.array(g) for g in G]


def kernel(L, lat):
    """a_N(d) = G_N(0) - G_N(d) for the simple random walk on the torus with side L."""
    NB = lat["NB"]; dim = len(NB[0])
    k = 2 * np.pi * np.arange(L) / L
    grids = np.meshgrid(*([k] * dim), indexing="ij")
    phi = sum(np.cos(sum(v[i] * grids[i] for i in range(dim))) for v in NB) / len(NB)
    w = np.zeros_like(phi); nz = np.abs(1 - phi) > 1e-13; w[nz] = 1 / (1 - phi[nz])
    G = np.fft.ifftn(w).real
    return lambda *d: G[tuple([0] * dim)] - G[tuple(x % L for x in d)]


def window(lat):
    NB = [tuple(v) for v in lat["NB"]]
    two = []
    for v in NB:
        for u in NB:
            s = tuple(a + b for a, b in zip(v, u))
            if any(s) and s not in NB and s not in two:
                two.append(s)
    return NB + sorted(two)


def structure(lat):
    """Everything that does not depend on the population size: orbits, constraint matrices, pair orbits."""
    NB = [tuple(v) for v in lat["NB"]]; k = len(NB); sites = window(lat); m = len(sites)
    idx = {s: i for i, s in enumerate(sites)}
    origin = tuple([0] * len(NB[0]))
    G = group(lat["gens"])
    perms = [np.array([idx[tuple(int(x) for x in g @ np.array(s))] for s in sites]) for g in G]
    masks = np.arange(2 ** m, dtype=np.int64)
    nbytes = (m + 7) // 8
    canon = masks.copy()
    for p in perms:                                        # permute bits with byte lookup tables
        img = np.zeros(2 ** m, dtype=np.int64)
        for bidx in range(nbytes):
            t = np.zeros(256, dtype=np.int64)
            for v in range(256):
                x = 0
                for bit in range(8):
                    i = 8 * bidx + bit
                    if i < m and (v >> bit) & 1: x |= 1 << int(p[i])
                t[v] = x
            img |= t[(masks >> (8 * bidx)) & 255]
        np.minimum(canon, img, out=canon)
    del img
    orb, inv = np.unique(canon, return_inverse=True); del canon
    no = len(orb)
    size = np.bincount(inv, minlength=no)
    bit = lambda i: ((masks >> i) & 1).astype(np.int8)
    # pair equations, one per orbit of pairs under the symmetry group (centre = index -1)
    allidx = [-1] + list(range(m)); allsites = [origin] + sites
    pfull = [dict([(-1, -1)] + [(i, int(p[i])) for i in range(m)]) for p in perms]
    classes = {}
    for a_, b_ in itertools.combinations(range(m + 1), 2):
        i, j = allidx[a_], allidx[b_]
        c = min(tuple(sorted((pf[i], pf[j]))) for pf in pfull)
        d = tuple(x - y for x, y in zip(allsites[a_], allsites[b_]))
        classes.setdefault(c, []).append((i, j, d))
    keys = sorted(classes)
    A_pair = np.zeros((len(keys), no))
    for r, c in enumerate(keys):
        cnt = np.zeros(2 ** m, dtype=np.float32)
        for i, j, d in classes[c]:
            cnt += (1 - bit(j)) if i == -1 else (bit(i) ^ bit(j))
        A_pair[r] = np.bincount(inv, weights=cnt, minlength=no)
    # translation invariance of the pattern of the closed neighbourhood
    code0 = masks & (2 ** k - 1)
    b = NB[0]; bb = bit(idx[b]); codeb = np.zeros(2 ** m, dtype=np.int64)
    for q, v in enumerate(NB):
        s = tuple(x + y for x, y in zip(b, v))
        same = bb if s == origin else (1 - (bit(idx[s]) ^ bb))
        codeb |= same.astype(np.int64) << q
    ncode = 2 ** k
    tr = np.bincount(code0 * no + inv, minlength=ncode * no).astype(np.float64) - np.bincount(codeb * no + inv, minlength=ncode * no)
    A_tr = csr_matrix(tr.reshape(ncode, no)[:ncode - 1]); del tr, codeb
    # flow balance for the patterns of the closed neighbourhood
    acc = np.zeros(ncode * no)
    fullmask = 2 ** m - 1
    for y in [origin] + NB:
        for v in NB:
            z = tuple(x + w for x, w in zip(y, v))
            by = np.ones(2 ** m, np.int8) if y == origin else bit(idx[y])
            bz = np.ones(2 ** m, np.int8) if z == origin else bit(idx[z])
            ch = by != bz
            new = (~masks[ch]) & fullmask if y == origin else masks[ch] ^ (1 << idx[y])
            acc += np.bincount((new & (ncode - 1)) * no + inv[ch], minlength=ncode * no)
            acc -= np.bincount(code0[ch] * no + inv[ch], minlength=ncode * no)
    A_dyn = csr_matrix(acc.reshape(ncode, no)[:ncode - 1]); del acc
    keep = orb != fullmask
    pop = np.array([bin(x).count("1") for x in range(ncode)])
    Kfull = 1 + pop[code0]
    qK = np.array([np.bincount(inv, weights=(Kfull == K).astype(np.float64), minlength=no) for K in range(k + 2)])   # orbit-summed indicator of K
    single = np.array([1.0 if pop[P] in (0, k - 1) else 0.0 for P in range(ncode - 1)])
    n_adjacent = sum(1 for cl in classes.values() for _, _, d in cl if d in NB or tuple(-x for x in d) in NB)
    return dict(NB0=NB[0], n_adjacent=n_adjacent, k=k, n=k + 1, m=m, no=int(keep.sum()), keys=keys, classes=classes, A_pair=csr_matrix(A_pair[:, keep]), A_tr=A_tr[:, keep].tocsr(),
                A_dyn=A_dyn[:, keep].tocsr(), qK=qK[:, keep], size=size[keep], single=single, nsym=len(G), npatterns=2 ** m - 1)


def objective(S, c):
    """c: dict K -> coefficient of P(K_C = K); orbit-summed, not yet divided by the front measure k*a(1)."""
    n = S["n"]
    return sum((n - K) * v * S["qK"][K] for K, v in c.items())


def weight_coeffs(n, m):
    """w(m) = P(K_C >= m) - P(K_C <= n - m) as coefficients of P(K_C = K)."""
    c = {}
    for K in range(1, n):
        v = (1 if K >= m else 0) - (1 if K <= n - m else 0)
        if v: c[K] = v
    return c


def d2_coeffs(n, mm):
    """Coefficients (of P(K_C = K)) of sum_{l<=mm} (mm - l + 1) w(l); the convex-order condition is that this is at most mm(mm+1)S/(2n)."""
    c = {}
    for l in range(1, mm + 1):
        for K, v in weight_coeffs(n, l).items():
            c[K] = c.get(K, 0) + (mm - l + 1) * v
    return {K: v for K, v in c.items() if v}


def _system(S, a, N, use=("pair", "tr", "dyn")):
    k = S["k"]
    b_pair = np.array([sum(a(*d) for _, _, d in S["classes"][cl]) for cl in S["keys"]])
    blocks, bs = [S["A_pair"]], [b_pair]
    if "tr" in use: blocks.append(S["A_tr"]); bs.append(np.zeros(S["A_tr"].shape[0]))
    if "dyn" in use: blocks.append(S["A_dyn"]); bs.append((-k / N if N is not None else 0.0) * S["single"])
    a1 = a(*S["NB0"])
    return blocks, np.concatenate(bs), a1


def maximise(S, a, c, N=None, use=("pair", "tr", "dyn")):
    """Largest value of sum_K c[K] P(K_C = K) over all non-negative measures satisfying the constraints.
    Returns (LP value, certified dual bound, multipliers, largest violation of dual feasibility per pattern).
    The certified bound adds violation x (total measure of non-uniform patterns), which is at most
    (number of adjacent pairs in the window) x a(1), since every non-uniform pattern separates an adjacent pair."""
    blocks, b, a1 = _system(S, a, N, use)
    A = vstack(blocks).tocsc(); o = objective(S, c); front = S["k"] * a1
    res = linprog(-o, A_eq=A, b_eq=b, bounds=(0, None), method="highs")
    if res.status != 0:
        return np.nan, np.nan, None, np.nan
    lam = -res.eqlin.marginals
    viol = max(0.0, -((A.T @ lam - o) / S["size"]).min())
    return -res.fun / front, (b @ lam + viol * S["n_adjacent"] * a1) / front, lam, viol


def bound_from_certificate(S, a, lam, N, viol=0.0):
    """Dual bound for population size N from fixed multipliers (dual feasibility does not depend on N)."""
    blocks, b, a1 = _system(S, a, N)
    return (b @ lam + viol * S["n_adjacent"] * a1) / (S["k"] * a1)
```
