## Supplementary material for "When spatial structure impairs the production of public goods": SI: lpproof.py

```
"""Linear-programming bounds on the step weights of the triangular lattice (range 1, groups of 7) under birth-death
and pairwise comparison.

Unknown: the time-integrated measure, in the neutral process started from one mutant and symmetrised over the two
types, of every two-type pattern seen in the two-ring window (19 cells) around a cell.  Exact constraints:
  pair   - the measure of patterns that separate two cells equals the pair function a_N(d) = G_N(0) - G_N(d);
  tr     - the pattern seen around a neighbour has the same measure as the pattern seen around the centre;
  dyn    - flow balance: for every non-uniform pattern of the inner hexagon, updates of its 7 cells carry as much
           measure into the pattern as out of it, except for the source 6/N on patterns with one cell alone;
  sym    - invariance under the 12 symmetries of the lattice that fix the centre (used to merge patterns into orbits).
Weights: P(K_C = k) is proportional to (7 - k) x measure(centre's type is shared by k cells of its closed
neighbourhood), and w(m) = P(K_C >= m) - P(K_C <= 7 - m).
"""
import itertools
import numpy as np
from scipy.optimize import linprog

NB = [(1, 0), (1, 1), (0, 1), (-1, 0), (-1, -1), (0, -1)]
RING2 = [(2, 1), (1, 2), (-1, 1), (-2, -1), (-1, -2), (1, -1), (2, 0), (2, 2), (0, 2), (-2, 0), (-2, -2), (0, -2)]
rot = lambda q, r: (q - r, q)
ref = lambda q, r: (r, q)


def kernel(L):
    """a_N(d) = G_N(0) - G_N(d) for the simple random walk on the L x L triangular torus (N = L*L)."""
    k = 2 * np.pi * np.arange(L) / L
    k1, k2 = np.meshgrid(k, k, indexing="ij")
    phi = (np.cos(k1) + np.cos(k2) + np.cos(k1 + k2)) / 3
    w = np.zeros_like(phi)
    nz = np.abs(1 - phi) > 1e-13
    w[nz] = 1 / (1 - phi[nz])
    G = np.fft.ifft2(w).real
    return lambda q, r: G[0, 0] - G[q % L, r % L]


def build(a, N=None):
    """Constraint matrices in orbit variables (one variable per orbit: the measure of each pattern of the orbit).
    N = None gives the infinite-lattice limit (no source term)."""
    sites = NB + RING2
    m = len(sites)
    idx = {s: i + 1 for i, s in enumerate(sites)}
    idx[(0, 0)] = 0
    perms = []
    for refl in (False, True):
        for t in range(6):
            p = [0]
            for s in sites:
                q, r = (ref(*s) if refl else s)
                for _ in range(t):
                    q, r = rot(q, r)
                p.append(idx[(q, r)])
            perms.append(np.array(p))
    masks = np.arange(2 ** m, dtype=np.int64)          # bit i-1 set: cell i has the centre's type
    full = np.concatenate([np.ones((len(masks), 1), np.int8), ((masks[:, None] >> np.arange(m)) & 1).astype(np.int8)], axis=1)
    canon = masks.copy()
    for p in perms:
        img = np.zeros_like(masks)
        for i in range(1, m + 1):
            img |= full[:, i].astype(np.int64) << (p[i] - 1)
        canon = np.minimum(canon, img)
    orb, inv = np.unique(canon, return_inverse=True)
    no = len(orb)
    allsites = [(0, 0)] + sites
    rows, rhs = {}, {}
    for i, j in itertools.combinations(range(m + 1), 2):
        c = min(tuple(sorted((int(p[i]), int(p[j])))) for p in perms)
        d = (allsites[i][0] - allsites[j][0], allsites[i][1] - allsites[j][1])
        rows[c] = rows.get(c, 0) + (full[:, i] != full[:, j]).astype(np.float64)
        rhs[c] = rhs.get(c, 0) + a(*d)
    keys = sorted(rows)
    A_pair = np.array([np.bincount(inv, weights=rows[c], minlength=no) for c in keys])
    b_pair = np.array([rhs[c] for c in keys])

    def hexcode(F, c):
        code = np.zeros(len(F), np.int64)
        for k, (dq, dr) in enumerate(NB):
            code |= (F[:, idx[(c[0] + dq, c[1] + dr)]] == F[:, idx[c]]).astype(np.int64) << k
        return code

    code0, codeb = hexcode(full, (0, 0)), hexcode(full, (1, 0))
    A_tr = np.array([np.bincount(inv, weights=(code0 == P).astype(float) - (codeb == P).astype(float), minlength=no) for P in range(63)])
    acc = np.zeros(64 * no)
    for y in [(0, 0)] + NB:
        for dq, dr in NB:
            z = (y[0] + dq, y[1] + dr)
            ch = full[:, idx[y]] != full[:, idx[z]]
            F2 = full[ch].copy()
            F2[:, idx[y]] = F2[:, idx[z]]
            np.add.at(acc, hexcode(F2, (0, 0)) * no + inv[ch], 1.0)
            np.add.at(acc, code0[ch] * no + inv[ch], -1.0)
    A_dyn = acc.reshape(64, no)[:63]
    b_dyn = np.array([(-6.0 / N if (N is not None and bin(P).count("1") in (0, 5)) else 0.0) for P in range(63)])
    keep = orb != (2 ** m - 1)
    Kc = 1 + full[:, 1:7].sum(1)
    size = np.bincount(inv, minlength=no)[keep]
    return dict(A_pair=A_pair[:, keep], b_pair=b_pair, A_tr=A_tr[:, keep], A_dyn=A_dyn[:, keep], b_dyn=b_dyn,
                inv=inv, no=no, keep=keep, Kc=Kc, size=size, front=6 * a(1, 0), keys=keys)


def objective(B, c):
    """c: dict K -> coefficient of P(K_C = K); returns the orbit-summed objective (not yet divided by the front measure)."""
    w = np.array([(7 - k) * c.get(int(k), 0.0) for k in range(8)])[B["Kc"]]
    return np.bincount(B["inv"], weights=w, minlength=B["no"])[B["keep"]]


def maximise(B, c, use=("pair", "tr", "dyn")):
    """Largest value of sum_K c[K] P(K_C = K) over all measures that satisfy the chosen constraints.
    Returns (value, certified value, scipy result): the certified value is the dual bound, corrected for any
    violation of dual feasibility by the total measure of non-uniform patterns (at most 42 a_N(1))."""
    A, b = [B["A_pair"]], [B["b_pair"]]
    if "tr" in use:
        A.append(B["A_tr"]); b.append(np.zeros(len(B["A_tr"])))
    if "dyn" in use:
        A.append(B["A_dyn"]); b.append(B["b_dyn"])
    A = np.vstack(A); b = np.concatenate(b)
    o = objective(B, c)
    res = linprog(-o, A_eq=A, b_eq=b, bounds=(0, None), method="highs")
    if res.status != 0:
        return np.nan, np.nan, res
    lam = -res.eqlin.marginals                          # dual: A^T lam >= o, bound = b . lam
    slack = (A.T @ lam - o) / B["size"]                 # per pattern
    viol = max(0.0, -slack.min())
    cert = (b @ lam + viol * 42 * B["front"] / 6) / B["front"]
    return -res.fun / B["front"], cert, res


CONDITIONS = {"w2": {6: 1, 1: -1}, "2w2+w3": {6: 3, 5: 1, 2: -1, 1: -3},
              "w3": {6: 1, 5: 1, 2: -1, 1: -1}, "w4": {6: 1, 5: 1, 4: 1, 3: -1, 2: -1, 1: -1}}
neg = lambda c: {k: -v for k, v in c.items()}
```
