## Supplementary material for "When spatial structure impairs the production of public goods": SI: simlib2.py

```
"""Further finite-selection simulators.
pc2_lattice / pc2_wellmixed : pairwise comparison with a choice of rule (0: Fermi with intensity delta;
    1: proportional imitation, replace with probability max(0, pi_y - pi_x) / M, as in Archetti 2013, 2014),
    any starting frequency, and front diagnostics on the lattice (mean K_C - K_D over boundary edges).
bd2_lattice : Moran birth-death with the same diagnostics.
elastic_lattice / elastic_wellmixed : populations that can grow: sites can be empty, cells die at a constant rate
    and reproduce in proportion to fitness into an empty site (a neighbouring one on the lattice)."""
import numpy as np
import numba as nb


@nb.njit(cache=True)
def _front_stats(s, K, nbr):
    N, k = nbr.shape
    tot = 0.0
    cnt = 0.0
    for x in range(N):
        if s[x] == 1:
            for a in range(k):
                y = nbr[x, a]
                if s[y] == 0:
                    tot += K[x] - K[y]
                    cnt += 1.0
    return tot, cnt


@nb.njit(cache=True)
def pc2_lattice(nbr, members, barr, c, delta, u, n_events, burn, seed, rule, x0):
    np.random.seed(seed)
    N, k = nbr.shape
    n = members.shape[1]
    s = np.zeros(N, np.int8)
    for i in range(N):
        s[i] = 1 if np.random.random() < x0 else 0
    K = np.zeros(N, np.int64)
    M = 0
    for i in range(N):
        t = 0
        for a in range(n):
            t += s[members[i, a]]
        K[i] = t
        M += s[i]
    Mmax = barr.max() - barr.min() + c
    xsum = 0.0
    cnt = 0
    dk = 0.0
    edges = 0.0
    samples = 0
    for t in range(n_events):
        x = np.random.randint(N)
        y = nbr[x, np.random.randint(k)]
        px = barr[K[x]] - c * s[x]
        py = barr[K[y]] - c * s[y]
        if rule == 0:
            p = 1.0 / (1.0 + np.exp(-delta * (py - px)))
        else:
            p = (py - px) / Mmax if py > px else 0.0
        if np.random.random() < p:
            new = s[y]
            if np.random.random() < u:
                new = 1 if np.random.random() < 0.5 else 0
            if new != s[x]:
                d = 1 if new == 1 else -1
                s[x] = new
                M += d
                for a in range(n):
                    K[members[x, a]] += d
        elif rule == 1 and np.random.random() < u * 0.02:      # proportional imitation has no neutral turnover: rare spontaneous mutation
            new = 1 - s[x]
            d = 1 if new == 1 else -1
            s[x] = new
            M += d
            for a in range(n):
                K[members[x, a]] += d
        if t >= burn:
            xsum += M
            cnt += 1
            if t % (5 * N) == 0:
                a_, b_ = _front_stats(s, K, nbr)
                dk += a_
                edges += b_
                samples += 1
    return xsum / cnt / N, (dk / edges if edges > 0 else np.nan), edges / max(samples, 1) / (N * k)


@nb.njit(cache=True)
def pc2_wellmixed(N, n, barr, c, delta, u, n_events, burn, seed, rule, x0):
    np.random.seed(seed)
    s = np.zeros(N, np.int8)
    M = 0
    for i in range(N):
        if np.random.random() < x0:
            s[i] = 1
            M += 1
    Mmax = barr.max() - barr.min() + c
    xsum = 0.0
    cnt = 0
    for t in range(n_events):
        x = np.random.randint(N)
        y = np.random.randint(N - 1)
        if y >= x:
            y += 1
        kx = 0
        for a in range(n - 1):
            if np.random.random() < (M - s[x]) / (N - 1):
                kx += 1
        ky = 0
        for a in range(n - 1):
            if np.random.random() < (M - s[y]) / (N - 1):
                ky += 1
        px = barr[s[x] + kx] - c * s[x]
        py = barr[s[y] + ky] - c * s[y]
        if rule == 0:
            p = 1.0 / (1.0 + np.exp(-delta * (py - px)))
        else:
            p = (py - px) / Mmax if py > px else 0.0
        if np.random.random() < p:
            new = s[y]
            if np.random.random() < u:
                new = 1 if np.random.random() < 0.5 else 0
            if new != s[x]:
                s[x] = new
                M += 1 if new == 1 else -1
        elif rule == 1 and np.random.random() < u * 0.02:
            new = 1 - s[x]
            s[x] = new
            M += 1 if new == 1 else -1
        if t >= burn:
            xsum += M
            cnt += 1
    return xsum / cnt / N


@nb.njit(cache=True)
def bd2_lattice(nbr, members, barr, c, delta, u, n_events, burn, seed, x0):
    np.random.seed(seed)
    N, k = nbr.shape
    n = members.shape[1]
    s = np.zeros(N, np.int8)
    for i in range(N):
        s[i] = 1 if np.random.random() < x0 else 0
    K = np.zeros(N, np.int64)
    M = 0
    for i in range(N):
        t = 0
        for a in range(n):
            t += s[members[i, a]]
        K[i] = t
        M += s[i]
    Fmax = 1.0 + delta * (barr.max() + 1.0)
    xsum = 0.0
    cnt = 0
    dk = 0.0
    edges = 0.0
    for t in range(n_events):
        while True:
            j = np.random.randint(N)
            if np.random.random() * Fmax <= 1.0 + delta * (barr[K[j]] - c * s[j]):
                break
        i = nbr[j, np.random.randint(k)]
        new = s[j]
        if np.random.random() < u:
            new = 1 if np.random.random() < 0.5 else 0
        if new != s[i]:
            d = 1 if new == 1 else -1
            s[i] = new
            M += d
            for a in range(n):
                K[members[i, a]] += d
        if t >= burn:
            xsum += M
            cnt += 1
            if t % (5 * N) == 0:
                a_, b_ = _front_stats(s, K, nbr)
                dk += a_
                edges += b_
    return xsum / cnt / N, (dk / edges if edges > 0 else np.nan)


@nb.njit(cache=True)
def elastic_lattice(nbr, barr, c, delta, u, pd, n_events, burn, seed):
    """Sites are empty (0), producer (1) or non-producer (2). Each event: with probability pd a random site is
    emptied; otherwise a random site, if occupied, reproduces with probability fitness/Fmax into a random
    neighbouring site, if that site is empty. Fitness 1 + delta*(barr[K] - c*producer), K = producers among the cell
    and its neighbours. Returns the frequency of producers among cells and the density."""
    np.random.seed(seed)
    N, k = nbr.shape
    s = np.zeros(N, np.int8)
    for i in range(N):
        r = np.random.random()
        s[i] = 1 if r < 0.3 else (2 if r < 0.6 else 0)
    K = np.zeros(N, np.int64)
    for i in range(N):
        t = 1 if s[i] == 1 else 0
        for a in range(k):
            if s[nbr[i, a]] == 1:
                t += 1
        K[i] = t
    P = 0
    Q = 0
    for i in range(N):
        if s[i] == 1:
            P += 1
        elif s[i] == 2:
            Q += 1
    Fmax = 1.0 + delta * barr.max()
    fsum = 0.0
    dsum = 0.0
    cnt = 0
    for t in range(n_events):
        if np.random.random() < pd:
            i = np.random.randint(N)
            if s[i] == 1:
                P -= 1
                K[i] -= 1
                for a in range(k):
                    K[nbr[i, a]] -= 1
            elif s[i] == 2:
                Q -= 1
            s[i] = 0
        else:
            j = np.random.randint(N)
            if s[j] != 0:
                F = 1.0 + delta * (barr[K[j]] - (c if s[j] == 1 else 0.0))
                if np.random.random() * Fmax < F:
                    i = nbr[j, np.random.randint(k)]
                    if s[i] == 0:
                        new = s[j]
                        if np.random.random() < u:
                            new = 1 if np.random.random() < 0.5 else 2
                        s[i] = new
                        if new == 1:
                            P += 1
                            K[i] += 1
                            for a in range(k):
                                K[nbr[i, a]] += 1
                        else:
                            Q += 1
        if t >= burn and t % N == 0:
            if P + Q > 0:
                fsum += P / (P + Q)
                cnt += 1
            dsum += (P + Q) / N
    m = max((n_events - burn) // N, 1)
    return (fsum / cnt if cnt > 0 else 0.0), dsum / m


@nb.njit(cache=True)
def elastic_wellmixed(N, n, barr, c, delta, u, pd, n_events, burn, seed):
    """Same life cycle without space: the offspring goes to a random site of the whole population (if empty), and
    a cell's group is itself plus n-1 sites drawn at random."""
    np.random.seed(seed)
    s = np.zeros(N, np.int8)
    P = 0
    Q = 0
    for i in range(N):
        r = np.random.random()
        if r < 0.3:
            s[i] = 1
            P += 1
        elif r < 0.6:
            s[i] = 2
            Q += 1
    Fmax = 1.0 + delta * barr.max()
    fsum = 0.0
    dsum = 0.0
    cnt = 0
    for t in range(n_events):
        if np.random.random() < pd:
            i = np.random.randint(N)
            if s[i] == 1:
                P -= 1
            elif s[i] == 2:
                Q -= 1
            s[i] = 0
        else:
            j = np.random.randint(N)
            if s[j] != 0:
                own = 1 if s[j] == 1 else 0
                kk = own
                for a in range(n - 1):
                    if np.random.random() < (P - own) / (N - 1):
                        kk += 1
                F = 1.0 + delta * (barr[kk] - (c if own == 1 else 0.0))
                if np.random.random() * Fmax < F:
                    i = np.random.randint(N)
                    if s[i] == 0:
                        new = s[j]
                        if np.random.random() < u:
                            new = 1 if np.random.random() < 0.5 else 2
                        s[i] = new
                        if new == 1:
                            P += 1
                        else:
                            Q += 1
        if t >= burn and t % N == 0:
            if P + Q > 0:
                fsum += P / (P + Q)
                cnt += 1
            dsum += (P + Q) / N
    m = max((n_events - burn) // N, 1)
    return (fsum / cnt if cnt > 0 else 0.0), dsum / m
```
