## Supplementary material for "When spatial structure impairs the production of public goods": SI: simlib3.py

```
"""Simulators added for the last round of checks.
db_lattice      : death-birth with finite selection (random death, neighbours compete by fitness 1 + delta*payoff).
pc_probe        : pairwise comparison (Fermi or proportional imitation) that also returns the final configuration,
                  the time-averaged joint distribution J[K_C, K_D] over front edges, and the distribution of K among
                  producers and among non-producers."""
import numpy as np
import numba as nb


@nb.njit(cache=True)
def db_lattice(nbr, members, barr, c, delta, u, n_events, burn, seed):
    np.random.seed(seed)
    N, k = nbr.shape
    n = members.shape[1]
    s = np.zeros(N, np.int8)
    for i in range(N):
        s[i] = 1 if np.random.random() < 0.5 else 0
    K = np.zeros(N, np.int64)
    M = 0
    for i in range(N):
        t = 0
        for a in range(n):
            t += s[members[i, a]]
        K[i] = t
        M += s[i]
    Fmax = 1.0 + delta * barr.max()
    xsum = 0.0
    cnt = 0
    for t in range(n_events):
        i = np.random.randint(N)
        while True:
            j = nbr[i, np.random.randint(k)]
            if np.random.random() * Fmax <= 1.0 + delta * (barr[K[j]] - c * s[j]):
                break
        new = s[j]
        if np.random.random() < u:
            new = 1 if np.random.random() < 0.5 else 0
        if new != s[i]:
            d = 1 if new == 1 else -1
            s[i] = new
            M += d
            for a in range(n):
                K[members[i, a]] += d
        if t >= burn:
            xsum += M
            cnt += 1
    return xsum / cnt / N


@nb.njit(cache=True)
def pc_probe(nbr, members, barr, c, delta, u, n_events, burn, seed, rule, x0):
    np.random.seed(seed)
    N, k = nbr.shape
    n = members.shape[1]
    s = np.zeros(N, np.int8)
    for i in range(N):
        s[i] = 1 if np.random.random() < x0 else 0
    K = np.zeros(N, np.int64)
    M = 0
    for i in range(N):
        t = 0
        for a in range(n):
            t += s[members[i, a]]
        K[i] = t
        M += s[i]
    Mmax = barr.max() - barr.min() + c
    J = np.zeros((n + 1, n + 1))
    HKc = np.zeros(n + 1)
    HKd = np.zeros(n + 1)
    xsum = 0.0
    cnt = 0
    for t in range(n_events):
        x = np.random.randint(N)
        y = nbr[x, np.random.randint(k)]
        px = barr[K[x]] - c * s[x]
        py = barr[K[y]] - c * s[y]
        if rule == 0:
            p = 1.0 / (1.0 + np.exp(-delta * (py - px)))
        else:
            p = (py - px) / Mmax if py > px else 0.0
        if np.random.random() < p:
            new = s[y]
            if np.random.random() < u:
                new = 1 if np.random.random() < 0.5 else 0
            if new != s[x]:
                d = 1 if new == 1 else -1
                s[x] = new
                M += d
                for a in range(n):
                    K[members[x, a]] += d
        elif rule == 1 and np.random.random() < u * 0.02:
            new = 1 - s[x]
            d = 1 if new == 1 else -1
            s[x] = new
            M += d
            for a in range(n):
                K[members[x, a]] += d
        if t >= burn:
            xsum += M
            cnt += 1
            if t % (5 * N) == 0:
                for q in range(N):
                    if s[q] == 1:
                        HKc[K[q]] += 1.0
                        for a in range(k):
                            r = nbr[q, a]
                            if s[r] == 0:
                                J[K[q], K[r]] += 1.0
                    else:
                        HKd[K[q]] += 1.0
    return xsum / cnt / N, s, J, HKc, HKd
```
