## Supplementary material for "When spatial structure impairs the production of public goods": SI: simlib.py

```
"""Finite-selection simulators: Moran birth-death (BD) and pairwise comparison (PC, Fermi)
on a regular lattice with interaction groups of any range, and well-mixed controls with
random groups of the same size. Fitness 1 + delta*payoff (BD); Fermi function with
intensity delta on the payoff difference (PC). Mutation u at each replacement."""
import numpy as np
import numba as nb


@nb.njit(cache=True)
def bd_lattice(nbr, members, barr, c, delta, u, n_events, burn, seed):
    np.random.seed(seed)
    N, k = nbr.shape
    n = members.shape[1]
    s = np.zeros(N, np.int8)
    for i in range(N):
        s[i] = 1 if np.random.random() < 0.5 else 0
    K = np.zeros(N, np.int64)
    for i in range(N):
        t = 0
        for a in range(n):
            t += s[members[i, a]]
        K[i] = t
    M = 0
    for i in range(N):
        M += s[i]
    Fmax = 1.0 + delta * (barr.max() + 1.0)
    xsum = 0.0
    cnt = 0
    for t in range(n_events):
        while True:
            j = np.random.randint(N)
            if np.random.random() * Fmax <= 1.0 + delta * (barr[K[j]] - c * s[j]):
                break
        i = nbr[j, np.random.randint(k)]
        new = s[j]
        if np.random.random() < u:
            new = 1 if np.random.random() < 0.5 else 0
        if new != s[i]:
            d = 1 if new == 1 else -1
            s[i] = new
            M += d
            for a in range(n):
                K[members[i, a]] += d
        if t >= burn:
            xsum += M
            cnt += 1
    return xsum / cnt / N


@nb.njit(cache=True)
def bd_wellmixed(N, n, barr, c, delta, u, n_events, burn, seed):
    np.random.seed(seed)
    s = np.zeros(N, np.int8)
    M = 0
    for i in range(N):
        if np.random.random() < 0.5:
            s[i] = 1
            M += 1
    Fmax = 1.0 + delta * (barr.max() + 1.0)
    xsum = 0.0
    cnt = 0
    for t in range(n_events):
        while True:
            j = np.random.randint(N)
            others = M - s[j]
            kk = 0
            for a in range(n - 1):
                if np.random.random() < others / (N - 1):
                    kk += 1
            if np.random.random() * Fmax <= 1.0 + delta * (barr[s[j] + kk] - c * s[j]):
                break
        i = np.random.randint(N - 1)
        if i >= j:
            i += 1
        new = s[j]
        if np.random.random() < u:
            new = 1 if np.random.random() < 0.5 else 0
        if new != s[i]:
            s[i] = new
            M += 1 if new == 1 else -1
        if t >= burn:
            xsum += M
            cnt += 1
    return xsum / cnt / N


@nb.njit(cache=True)
def pc_lattice(nbr, members, barr, c, delta, u, n_events, burn, seed):
    """Pairwise comparison (Masroni et al. 2023 'genetic' rule, Fermi form): a random cell x and a
    random neighbour y; y's type replaces x's with probability 1/(1+exp(-delta*(pi_y - pi_x)))."""
    np.random.seed(seed)
    N, k = nbr.shape
    n = members.shape[1]
    s = np.zeros(N, np.int8)
    for i in range(N):
        s[i] = 1 if np.random.random() < 0.5 else 0
    K = np.zeros(N, np.int64)
    for i in range(N):
        t = 0
        for a in range(n):
            t += s[members[i, a]]
        K[i] = t
    M = 0
    for i in range(N):
        M += s[i]
    xsum = 0.0
    cnt = 0
    for t in range(n_events):
        x = np.random.randint(N)
        y = nbr[x, np.random.randint(k)]
        px = barr[K[x]] - c * s[x]
        py = barr[K[y]] - c * s[y]
        if np.random.random() < 1.0 / (1.0 + np.exp(-delta * (py - px))):
            new = s[y]
            if np.random.random() < u:
                new = 1 if np.random.random() < 0.5 else 0
            if new != s[x]:
                d = 1 if new == 1 else -1
                s[x] = new
                M += d
                for a in range(n):
                    K[members[x, a]] += d
        if t >= burn:
            xsum += M
            cnt += 1
    return xsum / cnt / N


@nb.njit(cache=True)
def pc_wellmixed(N, n, barr, c, delta, u, n_events, burn, seed):
    np.random.seed(seed)
    s = np.zeros(N, np.int8)
    M = 0
    for i in range(N):
        if np.random.random() < 0.5:
            s[i] = 1
            M += 1
    xsum = 0.0
    cnt = 0
    for t in range(n_events):
        x = np.random.randint(N)
        y = np.random.randint(N - 1)
        if y >= x:
            y += 1
        # each draws its own random group
        kx = 0
        for a in range(n - 1):
            if np.random.random() < (M - s[x]) / (N - 1):
                kx += 1
        ky = 0
        for a in range(n - 1):
            if np.random.random() < (M - s[y]) / (N - 1):
                ky += 1
        px = barr[s[x] + kx] - c * s[x]
        py = barr[s[y] + ky] - c * s[y]
        if np.random.random() < 1.0 / (1.0 + np.exp(-delta * (py - px))):
            new = s[y]
            if np.random.random() < u:
                new = 1 if np.random.random() < 0.5 else 0
            if new != s[x]:
                s[x] = new
                M += 1 if new == 1 else -1
        if t >= burn:
            xsum += M
            cnt += 1
    return xsum / cnt / N
```
