## Supplementary material for "When spatial structure impairs the production of public goods": SI: striplib.py

```
"""A planar front between producers (left) and non-producers (right) on a triangular-lattice strip.
u = coordinate along the normal of the front (not periodic), v = transverse coordinate (periodic, width W).
Orientation 'flat': the front lies along a lattice row; 'zigzag': the front is perpendicular to a lattice row.
Update: a random cell compares its payoff with a random neighbour's (proportional imitation, rule 1, or Fermi, rule 0).
No mutation, so changes happen only at producer/non-producer edges.  The window follows the front."""
import numpy as np
import numba as nb

OFFS = {"flat": np.array([(1, 0), (-1, 0), (0, 1), (0, -1), (1, 1), (-1, -1)]),
        "zigzag": np.array([(1, 0), (-1, 0), (1, 1), (-1, -1), (2, 1), (-2, -1)])}


@nb.njit(cache=True)
def _K(s, u, v, offs, Lx, W):
    k = s[u, v]
    for j in range(6):
        uu = u + offs[j, 0]; vv = (v + offs[j, 1]) % W
        if uu < 0: k += 1
        elif uu < Lx: k += s[uu, vv]
    return k


@nb.njit(cache=True)
def front_run(W, Lx, offs, barr, c, delta, rule, gens, burn, seed):
    """Returns (velocity in cells per update per cell, mean number of front edges per unit width,
    mean of K_C - K_D over front edges, largest excursion of producer number per unit width)."""
    np.random.seed(seed)
    s = np.zeros((Lx, W), np.int8); s[:Lx // 2, :] = 1
    Mmax = barr.max() - barr.min() + c
    ncell = Lx * W; shift = 0; M0 = 0; t_meas = 0
    M = Lx // 2 * W
    edges_acc = 0.0; dk_acc = 0.0; nsamp = 0
    total_events = gens * ncell; burn_events = burn * ncell
    Mstart = 0.0
    for ev in range(total_events):
        if ev == burn_events: Mstart = M + shift * W
        u = np.random.randint(3, Lx - 3); v = np.random.randint(W); j = np.random.randint(6)
        uu = u + offs[j, 0]; vv = (v + offs[j, 1]) % W
        if s[u, v] != s[uu, vv]:
            px = barr[_K(s, u, v, offs, Lx, W)] - c * s[u, v]; py = barr[_K(s, uu, vv, offs, Lx, W)] - c * s[uu, vv]
            if rule == 1: p = (py - px) / Mmax if py > px else 0.0
            else: p = 1.0 / (1.0 + np.exp(-delta * (py - px)))
            if np.random.random() < p:
                M += 1 if s[uu, vv] == 1 else -1
                s[u, v] = s[uu, vv]
        if ev % (ncell * 2) == 0:
            # keep the front in the middle of the window
            mean_pos = M / W
            if mean_pos > 0.62 * Lx or mean_pos < 0.38 * Lx:
                d = int(mean_pos - 0.5 * Lx)
                if d > 0:
                    for a in range(Lx - d): s[a, :] = s[a + d, :]
                    for a in range(Lx - d, Lx): s[a, :] = 0
                else:
                    for a in range(Lx - 1, -d - 1, -1): s[a, :] = s[a + d, :]
                    for a in range(-d): s[a, :] = 1
                M = 0
                for a in range(Lx):
                    for b_ in range(W): M += s[a, b_]
                shift += d
            if ev >= burn_events:
                e = 0; dk = 0.0
                for a in range(3, Lx - 3):
                    for b_ in range(W):
                        if s[a, b_] == 1:
                            for jj in range(6):
                                a2 = a + offs[jj, 0]; b2 = (b_ + offs[jj, 1]) % W
                                if s[a2, b2] == 0:
                                    e += 1; dk += _K(s, a, b_, offs, Lx, W) - _K(s, a2, b2, offs, Lx, W)
                edges_acc += e / W; dk_acc += dk; nsamp += 1
    vel = ((M + shift * W) - Mstart) / W / (gens - burn)
    tot_e = edges_acc * W
    return vel, edges_acc / max(nsamp, 1), dk_acc / max(tot_e, 1.0), shift


@nb.njit(cache=True)
def front_trace(W, Lx, offs, barr, c, delta, rule, gens, every, seed):
    """Time series (one entry per `every` updates per cell) of: number of producers per unit width, mean position of the
    rightmost producer of each row, mean position of the leftmost non-producer of each row (all in the laboratory frame),
    and the number of front edges per unit width.  The window follows the mixed zone; the run stops if the zone fills it."""
    np.random.seed(seed)
    s = np.zeros((Lx, W), np.int8); s[:Lx // 2, :] = 1
    Mmax = barr.max() - barr.min() + c
    ncell = Lx * W; shift = 0
    nrec = gens // every
    out = np.full((nrec, 4), np.nan)
    for rec in range(nrec):
        for ev in range(every * ncell):
            u = np.random.randint(3, Lx - 3); v = np.random.randint(W); j = np.random.randint(6)
            uu = u + offs[j, 0]; vv = (v + offs[j, 1]) % W
            if s[u, v] != s[uu, vv]:
                px = barr[_K(s, u, v, offs, Lx, W)] - c * s[u, v]; py = barr[_K(s, uu, vv, offs, Lx, W)] - c * s[uu, vv]
                if rule == 1: p = (py - px) / Mmax if py > px else 0.0
                else: p = 1.0 / (1.0 + np.exp(-delta * (py - px)))
                if np.random.random() < p: s[u, v] = s[uu, vv]
        M = 0; R = 0.0; Lf = 0.0; e = 0
        for b_ in range(W):
            r = -1; l = Lx
            for a in range(Lx):
                if s[a, b_] == 1:
                    M += 1; r = a
                    for jj in range(6):
                        a2 = a + offs[jj, 0]; b2 = (b_ + offs[jj, 1]) % W
                        if 0 <= a2 < Lx and s[a2, b2] == 0: e += 1
                elif a < l: l = a
            R += r; Lf += l
        R /= W; Lf /= W
        out[rec, 0] = M / W + shift; out[rec, 1] = R + shift; out[rec, 2] = Lf + shift; out[rec, 3] = e / W
        if R - Lf > Lx - 24: break
        mid = 0.5 * (R + Lf)
        if mid > 0.56 * Lx or mid < 0.44 * Lx:
            d = int(mid - 0.5 * Lx)
            if d > 0:
                for a in range(Lx - d): s[a, :] = s[a + d, :]
                for a in range(Lx - d, Lx): s[a, :] = 0
            elif d < 0:
                for a in range(Lx - 1, -d - 1, -1): s[a, :] = s[a + d, :]
                for a in range(-d): s[a, :] = 1
            shift += d
    return out
```
