## Supplementary material for "When spatial structure impairs the production of public goods": SI: strongexact2.py

```
"""Exact fixation probabilities at any selection strength on triangular tori of up to about 25 cells, using the
symmetries of the torus to merge configurations into orbits (the chain is invariant under them).
Rule: pairwise comparison with the Fermi function, or birth-death with fitness 1 + delta*payoff."""
import numpy as np
import numba as nb
from scipy.sparse import coo_matrix
from scipy.sparse.linalg import spsolve

NBV = [(1, 0), (-1, 0), (0, 1), (0, -1), (1, 1), (-1, -1)]


def torus(L1, L2):
    N = L1 * L2
    idx = lambda q, r: (q % L1) * L2 + (r % L2)
    nbr = np.array([[idx(q + a, r + b) for a, b in NBV] for q in range(L1) for r in range(L2)])
    assert all(len(set(row)) == 6 and i not in row for i, row in enumerate(nbr))
    # automorphisms: translations combined with the linear maps of the hexagonal point group that respect the torus
    mats = set(); gens = [np.array([[1, -1], [1, 0]]), np.array([[0, 1], [1, 0]])]; frontier = [np.eye(2, dtype=int)]
    mats.add(tuple(map(tuple, frontier[0])))
    while frontier:
        new = []
        for g in frontier:
            for h in gens:
                x = tuple(map(tuple, g @ h))
                if x not in mats: mats.add(x); new.append(np.array(x))
        frontier = new
    perms = set()
    nbsets = [set(row) for row in nbr]
    for g in mats:
        g = np.array(g)
        for tq in range(L1):
            for tr in range(L2):
                p = []
                for q in range(L1):
                    for r in range(L2):
                        v = g @ np.array([q, r]); p.append(idx(int(v[0]) + tq, int(v[1]) + tr))
                if len(set(p)) == N and all({p[j] for j in nbr[i]} == nbsets[p[i]] for i in range(N)): perms.add(tuple(p))
    return nbr, [np.array(p) for p in perms]


def orbits(N, perms):
    S = np.arange(2 ** N, dtype=np.int64); canon = S.copy(); nbytes = (N + 7) // 8
    for p in perms:
        img = np.zeros(2 ** N, dtype=np.int64)
        for bidx in range(nbytes):
            t = np.zeros(256, dtype=np.int64)
            for v in range(256):
                x = 0
                for bit in range(8):
                    i = 8 * bidx + bit
                    if i < N and (v >> bit) & 1: x |= 1 << int(p[i])
                t[v] = x
            img |= t[(S >> (8 * bidx)) & 255]
        np.minimum(canon, img, out=canon)
    reps = np.unique(canon)
    return canon, reps


@nb.njit(cache=True)
def _transitions(reps, canon, nbr, barr, c, delta, rule):
    R = len(reps); N, k = nbr.shape
    rows = np.empty(R * N * k, np.int64); cols = np.empty(R * N * k, np.int64); vals = np.empty(R * N * k); cnt = 0
    s = np.zeros(N, np.int8); pay = np.zeros(N)
    for ri in range(R):
        st = reps[ri]
        for i in range(N): s[i] = (st >> i) & 1
        F = 0.0
        for i in range(N):
            K = s[i]
            for j in range(k): K += s[nbr[i, j]]
            pay[i] = barr[K] - c * s[i]; F += 1 + delta * pay[i]
        for x in range(N):
            for j in range(k):
                y = nbr[x, j]
                if s[x] != s[y]:
                    if rule == 0: p = 1.0 / (1.0 + np.exp(-delta * (pay[y] - pay[x]))) / (N * k)
                    else: p = (1 + delta * pay[y]) / (k * F)
                    rows[cnt] = ri; cols[cnt] = canon[st ^ (1 << x)]; vals[cnt] = p; cnt += 1
    return rows[:cnt], cols[:cnt], vals[:cnt]


def rho(nbr, canon, reps, barr, c, delta, rule=0, iterative=None, tol=1e-11, info=None):
    """(rho_C, rho_D) for a single mutant.  Direct sparse solve for small chains; for large ones the jump chain
    (I - Q) h = r is solved by GMRES with an incomplete-LU preconditioner, and the residual is returned in info."""
    from scipy.sparse.linalg import spilu, gmres, LinearOperator
    from scipy.sparse import diags
    N = nbr.shape[0]; R = len(reps)
    rows, cols, vals = _transitions(reps, canon, nbr, barr, c, delta, rule)
    cols = np.searchsorted(reps, cols)
    P = coo_matrix((vals, (rows, cols)), shape=(R, R)).tocsr()
    iall = R - 1; assert reps[iall] == 2 ** N - 1 and reps[0] == 0
    leave = np.asarray(P.sum(1)).ravel()[1:R - 1]
    Q = (diags(1.0 / leave) @ P[1:R - 1]).tocsr()                     # jump chain
    r = np.asarray(Q[:, iall].todense()).ravel(); Q = Q[:, 1:R - 1]
    A = (diags(np.ones(R - 2)) - Q).tocsc()
    if iterative is None: iterative = R > 3000
    if not iterative:
        h = spsolve(A, r)
    else:
        # every transition changes the number of producers by one, so with states sorted by that number the matrix is
        # I - (lower blocks) - (upper blocks); symmetric block Gauss-Seidel needs no block solves
        lev = np.array([bin(int(x)).count("1") for x in reps[1:R - 1]]) if N <= 16 else _popcount(reps[1:R - 1])
        order = np.argsort(lev, kind="stable"); levs = lev[order]
        Qp = Q[order][:, order].tocsr()
        from scipy.sparse import tril, triu
        Ql = tril(Qp, -1).tocsr(); Qu = triu(Qp, 1).tocsr()
        assert abs(Qp.diagonal()).max() == 0
        bounds = np.searchsorted(levs, np.arange(1, N + 1))
        def prec(x):
            y = x.copy()
            for M in range(1, N - 1):                                  # forward: (I - Ql) y = x
                a_, b_ = bounds[M], bounds[M + 1]
                y[a_:b_] += Ql[a_:b_] @ y
            for M in range(N - 3, -1, -1):                             # backward: (I - Qu) z = y
                a_, b_ = bounds[M], bounds[M + 1]
                y[a_:b_] += Qu[a_:b_] @ y
            return y
        Ap = (diags(np.ones(R - 2)) - Qp).tocsr(); rp = r[order]
        hp, flag = gmres(Ap, rp, M=LinearOperator(Ap.shape, prec), rtol=tol, atol=0.0, restart=80, maxiter=60)
        res = np.abs(Ap @ hp - rp).max()
        if info is not None: info.update(flag=flag, residual=res)
        if flag != 0 or res > 1e-8: raise RuntimeError(f"GMRES did not converge: flag {flag}, residual {res:.2e}")
        h = np.empty(R - 2); h[order] = hp
    iC = np.searchsorted(reps, canon[1]) - 1; iD = np.searchsorted(reps, canon[2 ** N - 2]) - 1
    return h[iC], 1 - h[iD]


def _popcount(x):
    x = x.astype(np.uint64).copy(); c = np.zeros(len(x), np.int64)
    while x.any():
        c += (x & np.uint64(1)).astype(np.int64); x >>= np.uint64(1)
    return c


def critical_cost(f, lo, hi, tol):
    for _ in range(60):
        mid = (lo + hi) / 2
        if f(mid) > 0: lo = mid
        else: hi = mid
        if hi - lo < tol: break
    return (lo + hi) / 2
```
