## Supplementary material for "When spatial structure impairs the production of public goods": SI: strongexact.py

```
"""Exact computations at any selection strength on small graphs (all 2^N configurations).
Graphs: 3 x 4 triangular torus (12 cells, 6 neighbours, groups of 7) and cycles with range D.
Update rules: pairwise comparison with the Fermi function ('fermi'), proportional imitation ('pi'),
birth-death with fitness 1 + delta*payoff ('bd_lin') or exp(delta*payoff) ('bd_exp')."""
import numpy as np
from scipy.sparse import coo_matrix, identity
from scipy.sparse.linalg import spsolve
from scipy.stats import hypergeom


def tri_torus(L1=3, L2=4):
    N = L1 * L2
    idx = lambda q, r: (q % L1) * L2 + (r % L2)
    nbr = np.array([[idx(q + a, r + b) for a, b in [(1, 0), (-1, 0), (0, 1), (0, -1), (1, 1), (-1, -1)]] for q in range(L1) for r in range(L2)])
    assert all(len(set(row)) == 6 for row in nbr)
    return nbr, [np.concatenate([[i], nbr[i]]) for i in range(N)]


def cycle(N, D):
    nbr = np.array([[(i - 1) % N, (i + 1) % N] for i in range(N)])
    return nbr, [np.array([(i + d) % N for d in range(-D, D + 1)]) for i in range(N)]


def chain(nbr, grp, b, c, delta, rule):
    """Sparse transition matrix over all configurations, plus per-state front sum and total fitness."""
    N, k = nbr.shape
    S = np.arange(2 ** N, dtype=np.int64)
    bits = ((S[:, None] >> np.arange(N)) & 1).astype(np.int8)
    K = np.stack([bits[:, g].sum(1) for g in grp], axis=1)
    pay = b[K] - c * bits
    fit = 1 + delta * pay if rule == "bd_lin" else (np.exp(delta * pay) if rule == "bd_exp" else None)
    Ftot = fit.sum(1) if fit is not None else np.ones(len(S))
    Mmax = b.max() - b.min() + c
    rows, cols, vals = [], [], []
    front = np.zeros(len(S))
    for x in range(N):
        for y in nbr[x]:
            diff = bits[:, x] != bits[:, y]
            d = pay[:, y] - pay[:, x]
            if rule == "fermi":
                p = 1 / (1 + np.exp(-delta * d)) / (N * k)
            elif rule == "pi":
                p = np.maximum(d, 0) / Mmax / (N * k)
            else:
                p = fit[:, y] / (k * Ftot)
            p = np.where(diff, p, 0.0)
            rows.append(S[diff]); cols.append(S[diff] ^ (1 << x)); vals.append(p[diff])
            front += np.where(diff & (bits[:, y] == 1), d, 0.0)       # sum over front edges of payoff(C) - payoff(D)
    P = coo_matrix((np.concatenate(vals), (np.concatenate(rows), np.concatenate(cols))), shape=(len(S), len(S))).tocsr()
    return P, bits, front, Ftot, Mmax


def fixation(nbr, grp, b, c, delta, rule, accumulate=True):
    """(rho_C, rho_D, expected accumulated front term from one random producer; the last is None if not asked for)."""
    N, k = nbr.shape
    P, bits, front, Ftot, Mmax = chain(nbr, grp, b, c, delta, rule)
    n = P.shape[0]; trans = np.arange(1, n - 1)
    Q = P[trans][:, trans]
    leave = np.asarray(P[trans].sum(1)).ravel()                         # probability that the configuration changes
    A = (coo_matrix((leave, (np.arange(n - 2), np.arange(n - 2))), shape=(n - 2, n - 2)) - Q).tocsc()
    rhs = np.asarray(P[trans][:, n - 1].todense()).ravel()
    if accumulate:
        sol = spsolve(A, np.column_stack([rhs, front[trans] / Ftot[trans]])); h, g = sol[:, 0], sol[:, 1]
    else:
        h, g = spsolve(A, rhs), None
    single_C = np.array([1 << i for i in range(N)]) - 1
    single_D = (n - 1 - np.array([1 << i for i in range(N)])) - 1
    return h[single_C].mean(), (1 - h[single_D]).mean(), (g[single_C].mean() if accumulate else None)


def wellmixed_log_ratio(N, n, b, c):
    """sum over i = 1..N-1 of payoff(C) - payoff(D) with n-1 co-players drawn at random from the other N-1 cells:
    log(rho_C/rho_D) = delta * this sum for pairwise comparison (Fermi) or birth-death with exponential fitness."""
    tot = 0.0
    for i in range(1, N):
        j = np.arange(n)
        tot += (hypergeom.pmf(j, N - 1, i - 1, n - 1) * b[j + 1]).sum() - c - (hypergeom.pmf(j, N - 1, i, n - 1) * b[j]).sum()
    return tot


def critical_cost(fun, lo=0.0, hi=1.0, tol=1e-10):
    """cost at which fun(c) changes sign (fun decreasing in c)."""
    for _ in range(60):
        mid = (lo + hi) / 2
        if fun(mid) > 0: lo = mid
        else: hi = mid
        if hi - lo < tol: break
    return (lo + hi) / 2
```
