## Supplementary material for "When spatial structure impairs the production of public goods": SI: sweep2.py

```
"""Cost sweeps for several update rules and selection strengths on the triangular lattice (range 1, 900 cells)
and in well-mixed populations with groups of 7; and for populations that can grow (empty sites)."""
import os
import sys, time
import numpy as np, pandas as pd
sys.path.insert(0, os.path.dirname(os.path.abspath(__file__)))
import simlib, simlib2, wslib, sweep

GOODS = {g: sweep.GOODS[g] for g in ["Michaelis-Menten (half-saturation 0.7 cells)", "sigmoid, threshold 3.5 cells", "linear"]}
COSTS = {"Michaelis-Menten (half-saturation 0.7 cells)": [0.1, 0.2, 0.3, 0.4, 0.5, 0.6, 0.8, 1.0, 1.5, 2.0, 3.0, 4.0],
         "sigmoid, threshold 3.5 cells": [0.5, 1.0, 1.4, 1.6, 1.8, 2.0, 2.2, 2.5, 3.0],
         "linear": [0.6, 0.8, 0.9, 1.0, 1.1, 1.2, 1.3, 1.5, 2.0]}


def run(settings, out_csv, L=30, events=15_000_000, burn=4_000_000, reps=2, u=0.001):
    """settings: list of (label, kind, delta) with kind in {'fermi', 'pi', 'bd'}."""
    N = L * L
    nbr, mem = wslib.tri_lattice(L, 1)
    rows = []; t0 = time.time()
    for label, kind, delta in settings:
        for g, b in GOODS.items():
            for cf in COSTS[g]:
                c = cf / 7
                for r in range(reps):
                    sd = 104729 * r + int(1000 * cf) + int(10 * delta)
                    if kind == "bd":
                        xl, dk = simlib2.bd2_lattice(nbr, mem, b, c, delta, u, events, burn, sd, 0.5)
                        xw = simlib.bd_wellmixed(N, 7, b, c, delta, u, events, burn, sd + 1)
                    else:
                        rule = 0 if kind == "fermi" else 1
                        xl, dk, _ = simlib2.pc2_lattice(nbr, mem, b, c, delta, u, events, burn, sd, rule, 0.5)
                        xw = simlib2.pc2_wellmixed(N, 7, b, c, delta, u, events, burn, sd + 1, rule, 0.5)
                    rows.append(dict(setting=label, good=g, cost_x7=cf, rep=r, lattice=xl, wellmixed=xw, front_dK=dk))
                pd.DataFrame(rows).to_csv(out_csv, index=False)
            d = pd.DataFrame(rows); d = d[(d.setting == label) & (d.good == g)].groupby("cost_x7")[["lattice", "wellmixed", "front_dK"]].mean()
            print(f"\n{label} | {g}  [{time.time() - t0:.0f}s]\n" + d.round(3).T.to_string(), flush=True)


def run_elastic(out_csv, L=30, events=40_000_000, burn=10_000_000, reps=2, delta=2.0, u=0.001, pd_=0.1):
    N = L * L
    nbr, _ = wslib.tri_lattice(L, 1)
    costs = {"Michaelis-Menten (half-saturation 0.7 cells)": [0.1, 0.2, 0.3, 0.5, 0.7, 1.0, 1.5, 2.0, 3.0],
             "sigmoid, threshold 3.5 cells": [0.3, 0.6, 1.0, 1.3, 1.6, 2.0, 2.5, 3.0],
             "linear": [0.4, 0.7, 0.9, 1.0, 1.1, 1.3, 1.6, 2.0, 3.0]}
    rows = []; t0 = time.time()
    for g, b in GOODS.items():
        for cf in costs[g]:
            c = cf / 7
            for r in range(reps):
                sd = 15485863 * r + int(1000 * cf)
                fl, dl = simlib2.elastic_lattice(nbr, b, c, delta, u, pd_, events, burn, sd)
                fw, dw = simlib2.elastic_wellmixed(N, 7, b, c, delta, u, pd_, events, burn, sd + 1)
                rows.append(dict(good=g, cost_x7=cf, rep=r, lattice=fl, wellmixed=fw, density_lattice=dl, density_wellmixed=dw))
            pd.DataFrame(rows).to_csv(out_csv, index=False)
        d = pd.DataFrame(rows); d = d[d.good == g].groupby("cost_x7")[["lattice", "wellmixed", "density_lattice", "density_wellmixed"]].mean()
        print(f"\nelastic | {g}  [{time.time() - t0:.0f}s]\n" + d.round(3).T.to_string(), flush=True)
```
