## Supplementary material for "When spatial structure impairs the production of public goods": SI: sweep3.py

```
"""Last round of robustness sweeps, with every parameter written into the output table.
run_gapfilling : death-birth with finite selection on the triangular lattice, and the empty-site model at several
                 death probabilities (few to many empty sites), lattice and well-mixed.
run_size_start : pairwise comparison (Fermi) at several population sizes and starting frequencies."""
import os
import sys, time
import numpy as np, pandas as pd
sys.path.insert(0, os.path.dirname(os.path.abspath(__file__)))
import simlib2, simlib3, wslib, sweep

GOODS = {g: np.asarray(sweep.GOODS[g], float) for g in
         ["Michaelis-Menten (half-saturation 0.7 cells)", "sigmoid, threshold 3.5 cells", "linear"]}
MM, SIG, LIN = list(GOODS)


def run_gapfilling(out_csv, L=30, u=0.001, reps=2):
    N = L * L
    nbr, mem = wslib.tri_lattice(L, 1)
    rows = []; t0 = time.time()
    # death-birth: a random cell dies, its neighbours compete for the site with fitness 1 + delta*payoff
    delta, events, burn = 5.0, 15_000_000, 4_000_000
    costs = {MM: [0.2, 0.4, 0.6, 0.8, 1.0, 1.5, 2.0, 3.0, 4.0], SIG: [1.0, 1.6, 2.0, 2.5, 2.6, 2.8, 3.0, 3.5],
             LIN: [0.8, 1.0, 1.2, 1.5, 1.8, 1.9, 2.0, 2.1, 2.2, 2.5]}
    for g, b in GOODS.items():
        for cf in costs[g]:
            for r in range(reps):
                x = simlib3.db_lattice(nbr, mem, b, cf / 7, delta, u, events, burn, 7919 * r + int(1000 * cf))
                rows.append(dict(model="death-birth", death_probability=np.nan, delta=delta, events=events, burn=burn, cells=N, mutation=u,
                                 good=g, cost_x7=cf, rep=r, lattice=x, wellmixed=np.nan, density_lattice=1.0, density_wellmixed=np.nan))
        pd.DataFrame(rows).to_csv(out_csv, index=False)
        d = pd.DataFrame(rows); print(f"death-birth | {g} [{time.time()-t0:.0f}s]", d[d.good == g].groupby("cost_x7").lattice.mean().round(3).to_dict(), flush=True)
    # empty sites: with probability pd a random site is emptied, otherwise a random cell reproduces (probability
    # proportional to 1 + delta*payoff) into a random neighbouring site if empty (well-mixed: any random site if empty)
    delta = 2.0
    costs = {MM: [0.3, 1.0, 2.0, 3.0, 4.0], SIG: [1.3, 2.0, 2.5, 3.0], LIN: [0.9, 1.3, 2.0, 2.5, 3.0]}
    for pd_, events in [(0.05, 60_000_000), (0.02, 100_000_000)]:
        burn = events // 4
        for g, b in GOODS.items():
            for cf in costs[g]:
                for r in range(reps):
                    sd = 15485863 * r + int(1000 * cf) + int(10000 * pd_)
                    fl, dl = simlib2.elastic_lattice(nbr, b, cf / 7, delta, u, pd_, events, burn, sd)
                    fw, dw = simlib2.elastic_wellmixed(N, 7, b, cf / 7, delta, u, pd_, events, burn, sd + 1)
                    rows.append(dict(model="empty sites", death_probability=pd_, delta=delta, events=events, burn=burn, cells=N, mutation=u,
                                     good=g, cost_x7=cf, rep=r, lattice=fl, wellmixed=fw, density_lattice=dl, density_wellmixed=dw))
            pd.DataFrame(rows).to_csv(out_csv, index=False)
        d = pd.DataFrame(rows); d = d[d.death_probability == pd_].groupby(["good", "cost_x7"])[["lattice", "wellmixed", "density_lattice", "density_wellmixed"]].mean()
        print(f"\nempty sites, death probability {pd_} [{time.time()-t0:.0f}s]\n" + d.round(3).T.to_string(), flush=True)


def run_size_start(out_csv, delta=10.0, u=0.001, reps=3, events_per_cell=16667, burn_per_cell=4444):
    costs = {MM: [0.2, 0.4, 0.6, 1.0], SIG: [1.0, 1.5, 2.0, 2.4], LIN: [0.9, 1.1, 1.3, 1.6]}
    rows = []; t0 = time.time()
    for L, x0 in [(20, 0.5), (30, 0.5), (50, 0.5), (30, 0.1), (30, 0.9)]:
        N = L * L; events, burn = events_per_cell * N, burn_per_cell * N
        nbr, mem = wslib.tri_lattice(L, 1)
        for g, b in GOODS.items():
            for cf in costs[g]:
                for r in range(reps):
                    sd = 104729 * r + int(1000 * cf) + L + int(100 * x0)
                    xl, dk, _ = simlib2.pc2_lattice(nbr, mem, b, cf / 7, delta, u, events, burn, sd, 0, x0)
                    xw = simlib2.pc2_wellmixed(N, 7, b, cf / 7, delta, u, events, burn, sd + 1, 0, x0)
                    rows.append(dict(rule="pairwise comparison, Fermi", delta=delta, cells=N, start=x0, events=events, burn=burn, mutation=u,
                                     good=g, cost_x7=cf, rep=r, lattice=xl, wellmixed=xw))
        pd.DataFrame(rows).to_csv(out_csv, index=False)
        d = pd.DataFrame(rows); d = d[(d.cells == N) & (d.start == x0)].groupby(["good", "cost_x7"])[["lattice", "wellmixed"]].mean()
        print(f"\n{N} cells, start {x0} [{time.time()-t0:.0f}s]\n" + d.round(3).T.to_string(), flush=True)
```
