## Supplementary material for "When spatial structure impairs the production of public goods": SI: sweep.py

```
"""Cost sweeps under strong selection (clonal pairwise comparison, Fermi intensity 10, mutation 0.001):
time-averaged producer frequency on a triangular lattice, on a relaxed Voronoi network, and in well-mixed
populations with the same group sizes. Benefits depend on the number K of producers in the cell's group."""
import os
import sys, time
import numpy as np, pandas as pd
sys.path.insert(0, os.path.dirname(os.path.abspath(__file__)))
import simlib, wslib, voronoilib as vl

KMAX = 16
K = np.arange(KMAX + 1)
def _norm(f):
    return (f(K) - f(0)) / (f(7) - f(0))
GOODS = {
    "Michaelis-Menten (half-saturation 0.7 cells)": _norm(lambda k: k / (0.7 + k)),
    "exponential saturation (rate 4 per 7 cells)": _norm(lambda k: 1 - np.exp(-4 * k / 7)),
    "sigmoid, threshold 3.5 cells": _norm(lambda k: 1 / (1 + np.exp(-10 * (k / 7 - 0.5)))),
    "sigmoid, threshold 1 cell": _norm(lambda k: 1 / (1 + np.exp(-20 * (k / 7 - 0.15)))),
    "linear": K / 7.0,
}
COSTS = {g: [0.1, 0.2, 0.3, 0.4, 0.5, 0.6, 0.7, 0.8, 1.0, 1.2, 1.5, 2.0, 2.5, 3.0, 4.0, 5.0] for g in GOODS}
COSTS["linear"] = [0.5, 0.8, 0.9, 1.0, 1.1, 1.2, 1.5]
COSTS["sigmoid, threshold 3.5 cells"] = [0.2, 0.5, 0.8, 1.0, 1.2, 1.4, 1.6, 1.8, 2.0, 2.2, 2.5, 3.0]


def run(goods, out_csv, L=30, events=20_000_000, burn=5_000_000, reps=3, delta=10.0, u=0.001):
    N = L * L
    nbr, mem = wslib.tri_lattice(L, 1)
    vor = [vl.voronoi_graph(N, seed=50 + r, lloyd=3) for r in range(reps)]
    rows = []; t0 = time.time()
    for g in goods:
        b = GOODS[g]
        for cf in COSTS[g]:
            c = cf / 7
            for r in range(reps):
                sd = 7919 * r + int(1000 * cf)
                vn, vd, _ = vor[r]
                res = {
                    "triangular lattice": simlib.pc_lattice(nbr, mem, b, c, delta, u, events, burn, sd),
                    "well-mixed, groups of 7": simlib.pc_wellmixed(N, 7, b, c, delta, u, events, burn, sd + 1),
                    "Voronoi network": vl.pc_graph(vn, vd, b, c, delta, u, events, burn, sd + 2),
                    "well-mixed, Voronoi group sizes": vl.pc_wellmixed_sizes(vd + 1, b, c, delta, u, events, burn, sd + 3),
                }
                for s_, x in res.items():
                    rows.append(dict(good=g, cost_x7=cf, cost=c, rep=r, structure=s_, producers=x))
            pd.DataFrame(rows).to_csv(out_csv, index=False)
        d = pd.DataFrame(rows); d = d[d.good == g].groupby(["cost_x7", "structure"]).producers.mean().unstack()
        print(f"\n{g}  [{time.time() - t0:.0f}s]\n" + d.round(3).to_string(), flush=True)
```
