## Supplementary material for "When spatial structure impairs the production of public goods": SI: voronoilib.py

```
"""Public goods on irregular (Voronoi / Delaunay) networks: graph construction, weak-selection front statistics
and finite-selection simulators.

Front identity on any graph (weak selection):
  pairwise comparison (a random cell copies a random neighbour with a Fermi probability):
      selection  ~  sum over producer/non-producer edges of (pay_C - pay_D)                 (reproductive value ~ degree)
  birth-death (parent in proportion to fitness, offspring replaces a random neighbour):
      selection  ~  sum over producer/non-producer edges of (pay_C - pay_D) / (d_C d_D)     (reproductive value ~ 1/degree)
The critical cost of a good with benefit b(K) is  E[w_e (b(K_C) - b(K_D))] / E[w_e]  over boundary edges of the
neutral process, with edge weight w_e = 1 (PC) or 1/(d_C d_D) (BD)."""
import numpy as np
import numba as nb
from scipy.spatial import Delaunay, Voronoi


def _tile(P):
    sh = np.array([(dx, dy) for dx in (-1, 0, 1) for dy in (-1, 0, 1)], float)
    order = np.argsort(np.abs(sh).sum(1))            # central tile first
    sh = sh[order]
    return np.concatenate([P + s for s in sh]), len(P)


def voronoi_graph(N, seed=0, lloyd=0):
    """Delaunay neighbours of N points in a periodic unit square; `lloyd` relaxation steps make cells more regular.
    Returns padded neighbour array (N, dmax, -1 padded), degrees, points."""
    rng = np.random.default_rng(seed)
    P = rng.random((N, 2))
    for _ in range(lloyd):
        T, n0 = _tile(P)
        vor = Voronoi(T)
        newP = P.copy()
        for i in range(n0):
            reg = vor.regions[vor.point_region[i]]
            if -1 in reg or len(reg) == 0:
                continue
            V = vor.vertices[reg]
            x, y = V[:, 0], V[:, 1]
            a = x * np.roll(y, -1) - np.roll(x, -1) * y
            A = a.sum() / 2
            newP[i] = [((x + np.roll(x, -1)) * a).sum() / (6 * A), ((y + np.roll(y, -1)) * a).sum() / (6 * A)]
        P = newP % 1.0
    T, n0 = _tile(P)
    tri = Delaunay(T)
    adj = [set() for _ in range(N)]
    for simplex in tri.simplices:
        for a in range(3):
            u, v = simplex[a], simplex[(a + 1) % 3]
            if u < n0 or v < n0:
                uu, vv = u % n0, v % n0
                if uu != vv:
                    adj[uu].add(vv)
                    adj[vv].add(uu)
    deg = np.array([len(a) for a in adj], np.int64)
    nbr = -np.ones((N, deg.max()), np.int64)
    for i, a in enumerate(adj):
        nbr[i, :len(a)] = sorted(a)
    return nbr, deg, P


@nb.njit(cache=True)
def front_hist(nbr, deg, n_exc, q, seed, rule):
    """Neutral excursions from one mutant on any graph. rule 0: pairwise comparison (voter model, edge weight 1);
    rule 1: birth-death (edge weight 1/(d_C d_D)). Returns HC[n, K], HD[n, K]: weighted, time-integrated counts of
    boundary edges by group size n and number of producers K in the group of the producer end (HC) and of the
    non-producer end (HD), for the configuration and its type-swapped copy."""
    np.random.seed(seed)
    N, dmax = nbr.shape
    nmax = dmax + 1
    HC = np.zeros((nmax + 1, nmax + 1))
    HD = np.zeros((nmax + 1, nmax + 1))
    s = np.zeros(N, np.int8)
    K = np.zeros(N, np.int64)
    for e in range(n_exc):
        s[:] = 0
        if rule == 0:
            s[np.random.randint(N)] = 1
        else:                                         # mutant arises in an offspring: parent uniform, random neighbour
            j = np.random.randint(N)
            s[nbr[j, np.random.randint(deg[j])]] = 1
        M = 1
        while 0 < M < N:
            if np.random.random() < q:
                for x in range(N):
                    c = s[x]
                    for a in range(deg[x]):
                        c += s[nbr[x, a]]
                    K[x] = c
                for x in range(N):
                    if s[x] == 1:
                        for a in range(deg[x]):
                            y = nbr[x, a]
                            if s[y] == 0:
                                w = 1.0 if rule == 0 else 1.0 / (deg[x] * deg[y])
                                nx, ny = deg[x] + 1, deg[y] + 1
                                HC[nx, K[x]] += w
                                HD[ny, K[y]] += w
                                HC[ny, ny - K[y]] += w    # type-swapped copy
                                HD[nx, nx - K[x]] += w
            if rule == 0:
                i = np.random.randint(N)
                j = nbr[i, np.random.randint(deg[i])]
            else:
                j = np.random.randint(N)
                i = nbr[j, np.random.randint(deg[j])]
            if s[i] != s[j]:
                M += 1 if s[j] == 1 else -1
                s[i] = s[j]
    return HC, HD


def step_weights(HC, HD):
    """omega(m), m = 1..nmax, for benefits that depend on the number of producers in range."""
    nmax = HC.shape[0] - 1
    pc = HC.sum(0) / HC.sum()
    pd_ = HD.sum(0) / HC.sum()
    return np.array([pc[m:].sum() - pd_[m:].sum() for m in range(1, nmax + 1)])


def wellmixed_weights(deg, nmax):
    """Well-mixed reference with the same group sizes: each cell of group size n gives weight 1/n to steps 1..n."""
    n = deg + 1
    return np.array([np.mean((n >= m) / n) for m in range(1, nmax + 1)])


@nb.njit(cache=True)
def pc_graph(nbr, deg, barr, c, delta, u, n_events, burn, seed):
    """Pairwise comparison with finite selection on any graph; benefit barr[K], K producers in the cell's group."""
    np.random.seed(seed)
    N = nbr.shape[0]
    s = np.zeros(N, np.int8)
    for i in range(N):
        s[i] = 1 if np.random.random() < 0.5 else 0
    K = np.zeros(N, np.int64)
    M = 0
    for i in range(N):
        t = s[i]
        for a in range(deg[i]):
            t += s[nbr[i, a]]
        K[i] = t
        M += s[i]
    xsum = 0.0
    cnt = 0
    for t in range(n_events):
        x = np.random.randint(N)
        y = nbr[x, np.random.randint(deg[x])]
        px = barr[K[x]] - c * s[x]
        py = barr[K[y]] - c * s[y]
        if np.random.random() < 1.0 / (1.0 + np.exp(-delta * (py - px))):
            new = s[y]
            if np.random.random() < u:
                new = 1 if np.random.random() < 0.5 else 0
            if new != s[x]:
                d = 1 if new == 1 else -1
                s[x] = new
                M += d
                K[x] += d
                for a in range(deg[x]):
                    K[nbr[x, a]] += d
        if t >= burn:
            xsum += M
            cnt += 1
    return xsum / cnt / N


@nb.njit(cache=True)
def pc_wellmixed_sizes(sizes, barr, c, delta, u, n_events, burn, seed):
    """Well-mixed control with the same group sizes: cell x always draws sizes[x]-1 random co-players."""
    np.random.seed(seed)
    N = sizes.shape[0]
    s = np.zeros(N, np.int8)
    M = 0
    for i in range(N):
        if np.random.random() < 0.5:
            s[i] = 1
            M += 1
    xsum = 0.0
    cnt = 0
    for t in range(n_events):
        x = np.random.randint(N)
        y = np.random.randint(N - 1)
        if y >= x:
            y += 1
        kx = 0
        for a in range(sizes[x] - 1):
            if np.random.random() < (M - s[x]) / (N - 1):
                kx += 1
        ky = 0
        for a in range(sizes[y] - 1):
            if np.random.random() < (M - s[y]) / (N - 1):
                ky += 1
        px = barr[s[x] + kx] - c * s[x]
        py = barr[s[y] + ky] - c * s[y]
        if np.random.random() < 1.0 / (1.0 + np.exp(-delta * (py - px))):
            new = s[y]
            if np.random.random() < u:
                new = 1 if np.random.random() < 0.5 else 0
            if new != s[x]:
                s[x] = new
                M += 1 if new == 1 else -1
        if t >= burn:
            xsum += M
            cnt += 1
    return xsum / cnt / N
```
