## Supplementary material for "When spatial structure impairs the production of public goods": SI: wslib.py

```
"""Weak-selection weights for multiplayer public goods on regular graphs.

The benefit is written as a sum of steps, b(j) = b(0) + sum_{m<=j} db_{m-1}.  Producers are
favoured under weak selection and rare mutation iff  sum_m db_{m-1} * w_m > c, where the
weights w_m are computed here from the neutral process (excursions of a single mutant),
for three update rules: death-birth (DB), birth-death (BD), pairwise comparison (PC).
Well-mixed populations (large N, random groups of n) have w_m = 1/n.
"""
import numpy as np
import numba as nb


@nb.njit(cache=True)
def _gvec(s, nbr, grp, out, wgt):
    N, K = nbr.shape
    n = grp.shape[1]
    kk = np.empty(N, np.int64)
    for i in range(N):
        c = 0
        for a in range(n):
            c += s[grp[i, a]]
        kk[i] = c
    sbar_nb = np.empty(N)
    for i in range(N):
        t = 0.0
        for a in range(K):
            t += s[nbr[i, a]]
        sbar_nb[i] = t / K
    pi = np.empty(N)
    for m in range(n + 1):
        if m < n:
            thr = m + 1
            for i in range(N):
                pi[i] = 1.0 if kk[i] >= thr else 0.0
        else:
            for i in range(N):
                pi[i] = s[i]
        pmean = 0.0
        for i in range(N):
            pmean += pi[i]
        pmean /= N
        gdb = 0.0
        gbd = 0.0
        gpc = 0.0
        for i in range(N):
            pb = 0.0
            for a in range(K):
                pb += pi[nbr[i, a]]
            pb /= K
            for a in range(K):
                j = nbr[i, a]
                gdb += (pi[j] - pb) * s[j]
                gpc += (pi[j] - pi[i]) * (s[j] - s[i])
            gbd += (pi[i] - pmean) * (s[i] - sbar_nb[i])
        out[0, m] += wgt * gdb / (N * K)
        out[1, m] += wgt * gbd / N
        out[2, m] += wgt * gpc / (N * K)


@nb.njit(cache=True)
def excursions(nbr, grp, n_exc, q, seed):
    """Neutral excursions from a single mutant until absorption (rare-mutation limit).
    Each event is sampled with probability q; each sampled configuration and its type-swapped
    complement contribute (weight 1/q). Returns acc (3, n+1) for DB, BD, PC and the event count."""
    np.random.seed(seed)
    N, K = nbr.shape
    n = grp.shape[1]
    acc = np.zeros((3, n + 1))
    s = np.zeros(N, np.int8)
    sc = np.zeros(N, np.int8)
    w = 1.0 / q
    events = 0
    for e in range(n_exc):
        for i in range(N):
            s[i] = 0
        s[np.random.randint(N)] = 1
        M = 1
        while M > 0 and M < N:
            if np.random.random() < q:
                _gvec(s, nbr, grp, acc, w)
                for i in range(N):
                    sc[i] = 1 - s[i]
                _gvec(sc, nbr, grp, acc, w)
            i = np.random.randint(N)
            j = nbr[i, np.random.randint(K)]
            if s[i] != s[j]:
                M += 1 if s[j] == 1 else -1
                s[i] = s[j]
            events += 1
    return acc, events


@nb.njit(cache=True)
def _gvec_accum(s, nbr, grp, out, wgt):
    """As _gvec, but with 'accumulated' payoffs: each cell's payoff is the average, over all groups
    that contain it (the group centred on itself and on each cell in its range), of the step payoff
    1[K_g >= m]; cost basis is s_i. This is the overlapping-games model (van Veelen & Nowak 2012;
    Pena et al. 2016 alternative), as opposed to the 'own neighbourhood' (diffusible good) model."""
    N, K = nbr.shape
    n = grp.shape[1]
    kk = np.empty(N, np.int64)
    for i in range(N):
        c = 0
        for a in range(n):
            c += s[grp[i, a]]
        kk[i] = c
    sbar_nb = np.empty(N)
    for i in range(N):
        t = 0.0
        for a in range(K):
            t += s[nbr[i, a]]
        sbar_nb[i] = t / K
    pi = np.empty(N)
    for m in range(n + 1):
        if m < n:
            thr = m + 1
            for i in range(N):
                t = 0.0
                for a in range(n):
                    t += 1.0 if kk[grp[i, a]] >= thr else 0.0
                pi[i] = t / n
        else:
            for i in range(N):
                pi[i] = s[i]
        pmean = 0.0
        for i in range(N):
            pmean += pi[i]
        pmean /= N
        gdb = 0.0
        gbd = 0.0
        gpc = 0.0
        for i in range(N):
            pb = 0.0
            for a in range(K):
                pb += pi[nbr[i, a]]
            pb /= K
            for a in range(K):
                j = nbr[i, a]
                gdb += (pi[j] - pb) * s[j]
                gpc += (pi[j] - pi[i]) * (s[j] - s[i])
            gbd += (pi[i] - pmean) * (s[i] - sbar_nb[i])
        out[0, m] += wgt * gdb / (N * K)
        out[1, m] += wgt * gbd / N
        out[2, m] += wgt * gpc / (N * K)


@nb.njit(cache=True)
def excursions_accum(nbr, grp, n_exc, q, seed):
    np.random.seed(seed)
    N, K = nbr.shape
    n = grp.shape[1]
    acc = np.zeros((3, n + 1))
    s = np.zeros(N, np.int8)
    sc = np.zeros(N, np.int8)
    w = 1.0 / q
    events = 0
    for e in range(n_exc):
        for i in range(N):
            s[i] = 0
        s[np.random.randint(N)] = 1
        M = 1
        while M > 0 and M < N:
            if np.random.random() < q:
                _gvec_accum(s, nbr, grp, acc, w)
                for i in range(N):
                    sc[i] = 1 - s[i]
                _gvec_accum(sc, nbr, grp, acc, w)
            i = np.random.randint(N)
            j = nbr[i, np.random.randint(K)]
            if s[i] != s[j]:
                M += 1 if s[j] == 1 else -1
                s[i] = s[j]
            events += 1
    return acc, events


def ring(N, D=1):
    idx = np.arange(N)
    nbr = np.stack([(idx - 1) % N, (idx + 1) % N], 1).astype(np.int64)
    grp = np.stack([(idx + o) % N for o in range(-D, D + 1)], 1).astype(np.int64)
    return nbr, grp


def weights(acc):
    """omega_m = G_m / G_c for each rule (rows DB, BD, PC)."""
    return acc[:, :-1] / acc[:, -1:]


def tri_lattice(L, D):
    OFF1 = [(1, 0), (-1, 0), (0, 1), (0, -1), (1, 1), (-1, -1)]
    disk = [(dy, dx) for dy in range(-D, D + 1) for dx in range(-D, D + 1)
            if (abs(dy) + abs(dx) + abs(dy - dx)) // 2 <= D]
    idx = lambda y, x: (y % L) * L + (x % L)
    nbr = np.array([[idx(y + dy, x + dx) for dy, dx in OFF1] for y in range(L) for x in range(L)], np.int64)
    grp = np.array([[idx(y + dy, x + dx) for dy, dx in disk] for y in range(L) for x in range(L)], np.int64)
    return nbr, grp


def benefit_steps(barr):
    return np.diff(np.asarray(barr, float))


def critical_cost(barr, w):
    """c* = sum_m db_{m-1} w_m ; well-mixed: w = 1/n."""
    return float(benefit_steps(barr) @ np.asarray(w))
```
