## Supplementary material for "When spatial structure impairs the production of public goods": SI: README.md

# Dataset S1

Code, linear-programming certificates and result tables for M. Archetti, "When spatial structure impairs the production of public goods".

Requirements: Python 3.9 or later with numpy, scipy, pandas and numba.

## code/

| File | What it does |
|---|---|
| `wslib.py` | Weak-selection step weights ω(m) on regular graphs from the neutral process, for death–birth, birth–death and pairwise-comparison updating (SI Sections S4–S6). |
| `simlib.py`, `simlib2.py`, `simlib3.py` | Simulators under finite selection: birth–death and pairwise comparison (Fermi) on lattices with groups of any range, death–birth and growth into empty or vacated sites, front probes, and well-mixed controls with random groups of the same size (SI Sections S7.2–S7.10). |
| `voronoilib.py` | Relaxed Voronoi networks resembling an epithelium (SI Section S7.5). |
| `gradlib.py` | Goods whose effect declines with distance (SI Section S7.7). |
| `striplib.py` | Fronts between producers and non-producers on a strip, used for front velocities (SI Section S7.12). |
| `sweep.py`, `sweep2.py`, `sweep3.py` | Cost sweeps under strong selection on the triangular lattice, Voronoi networks and well-mixed populations, under other update rules, with empty and vacated sites, and for other population sizes and starting frequencies (SI Sections S7.6–S7.10). |
| `lpproof.py` | Linear-programming bounds on the step weights of the triangular lattice under birth–death and pairwise-comparison updating (Theorem C). The constraints are stated at the top of the file. |
| `lpgen.py` | The same for any lattice whose group is the closed neighbourhood: triangular, simple cubic (Theorem C′) and king's-move square lattice. |
| `lpdb.py` | The same under death–birth updating (Theorem D), with `rationalise`, which re-checks a certificate in exact rational arithmetic. |
| `strongexact.py`, `strongexact2.py` | Exact fixation probabilities under strong selection in small populations (all states, or states up to symmetry) and the critical cost at which they cross the neutral value (SI Sections S7.11 and S7.13). |

The sweep scripts import the libraries from their own folder; run them from anywhere. The other tables were produced by short calls to these libraries (weights, LP bounds, exact computations); the parameters of each are given in SI Section S12.

## certificates/

Dual solutions (Lagrange multipliers) of the linear programs, one per condition:

- `lp_certificates.npz`: triangular lattice, birth–death; `lam_w2` for ω(2) ≤ (3/7)S and `lam_2w2w3` for 2ω(2) + ω(3) ≤ (6/7)S.
- `lp_certificates_cubic.npz`: simple cubic lattice, birth–death; `lam2`, `lam3` and their dual-feasibility violations `viol2`, `viol3`.
- `lp_db_<lattice>_cond<k>.npy`: death–birth certificates for the square, triangular and cubic lattices.

A certificate gives an upper bound through `bound_from_certificate` in `lpgen.py` or `lpdb.py`. The tables `*_certificate_exact_arithmetic.csv` in `results/` list, for each population size, the bound computed in exact arithmetic, the value the theorem allows, and the margin; every margin is positive.

## results/

One CSV per analysis, named as in the SI Appendix. The main ones:

| File | Used in |
|---|---|
| `weights_by_structure.csv`, `exact_weights_five_rules.csv`, `totals_finite_size.csv`, `weights_overlapping_games.csv` | Step weights by structure and update rule (SI Sections S3–S8). |
| `theorem_check.csv`, `proven_ranges_any_graph.csv`, `free_bound_by_degree.csv` | Checks of the curvature theorem (SI Section S6). |
| `triangular_lattice_*`, `cubic_lattice_*`, `death_birth_*` | LP bounds and certificates (Theorems C, C′, D). |
| `cost_sweep_*`, `rule_sweep*`, `elastic_sweep.csv`, `gapfilling_sweep.csv`, `fermi30_lattice_sweep.csv`, `size_and_start_sweep.csv` | Simulations under strong selection (SI Sections S7.6–S7.11). |
| `shape_family_*`, `voronoi_*` | Effect of space across benefit shapes (SI Sections S7.1 and S7.5). |
| `exact_small_graphs.csv`, `exact_strong_selection_*` | Exact results in small populations (SI Section S7.11). |
| `front_statistics*.csv`, `strip_front_velocities.csv`, `vacated_site_summary.csv` | Front statistics and front velocities (SI Sections S7.8, S7.9 and S7.12). |
| `gradient_effects.csv` | Goods that decline with distance (SI Section S7.7). |
| `second_order_correction.csv`, `quasi_neutral_thresholds.csv` | Corrections beyond weak selection (SI Sections S7.11 and S7.13). |
| `check*.csv`, `controls_*.csv`, `validation_bd_weakselection.csv`, `strong_selection_*.csv` | Controls and validation runs. |
